# MIC-50-90: A Python package for bounding MIC distributions from incomplete susceptibility reports

**DOI:** 10.64898/2026.11.29.769956

**Authors:** Maciej Kochanowski

## Abstract

Many antimicrobial susceptibility studies report minimum inhibitory concentrations (MICs) only as MIC50 and MIC90. When a breakpoint lies between them, anywhere from 10% to 50% of isolates may exceed it. MIC-50-90, an open-source Python package with a command line and Galaxy tools, computes with proved guarantees the smallest and largest possible count in every MIC category and names the one further count worth requesting. In 601 public surveillance collections, that count narrowed an unreported category by a median of 84%. In reverse, it tells a laboratory which counts to publish: in 180 reporting tasks, 115 counts instead of 405 kept all 1809 conclusions verifiable.

**Metadata:** 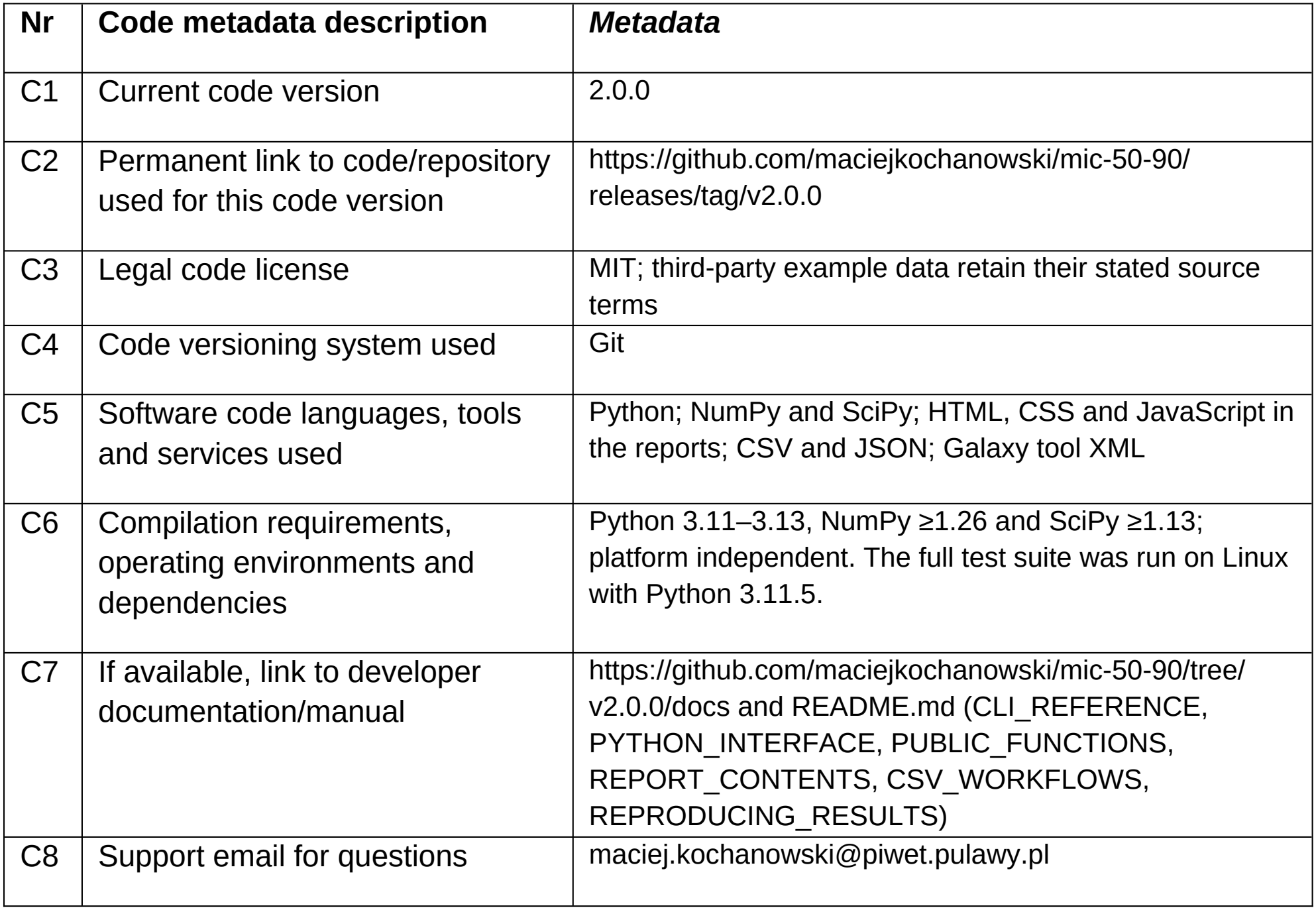

## 1. Motivation and significance

Laboratories measure antimicrobial resistance with the minimum inhibitory concentration (MIC), the lowest concentration of a drug that stops the growth of a bacterial isolate. A test places each isolate in one of a few concentration categories, so the full result of a study is a simple table: the number of isolates in each category. Many papers and surveillance reports do not print this table. They print MIC50 and MIC90, the concentrations that inhibit half and nine tenths of the isolates, usually with the range [1,2]. A reader who wants to know how many isolates exceed a breakpoint, to compare two studies, or to apply a breakpoint that was revised after publication [3] needs numbers that were never printed.

These two numbers leave more open than is often assumed. If a breakpoint lies between MIC50 and MIC90, they say only that between 10% and 50% of the isolates exceed it. In Madrid, three annual collections of invasive pneumococci had the same penicillin MIC50 and MIC90, yet the share of isolates between 0.06 and 2 mg/L was 19.6%, 18.1% and 29.2% [4] (Figure 1). In Canadian hospitals, neither MIC50 nor MIC90 showed a decline in the activity of piperacillin-tazobactam that an analysis of the full MIC distributions revealed [5], and sorting isolates into susceptible and resistant loses information in the same way [6]. The loss can be measured: in twenty surveillance collections, confidence intervals from MIC50, MIC90 and one category count were a median of 3.7 times wider than intervals from the complete tables (Appendix D).

**Figure 1.**
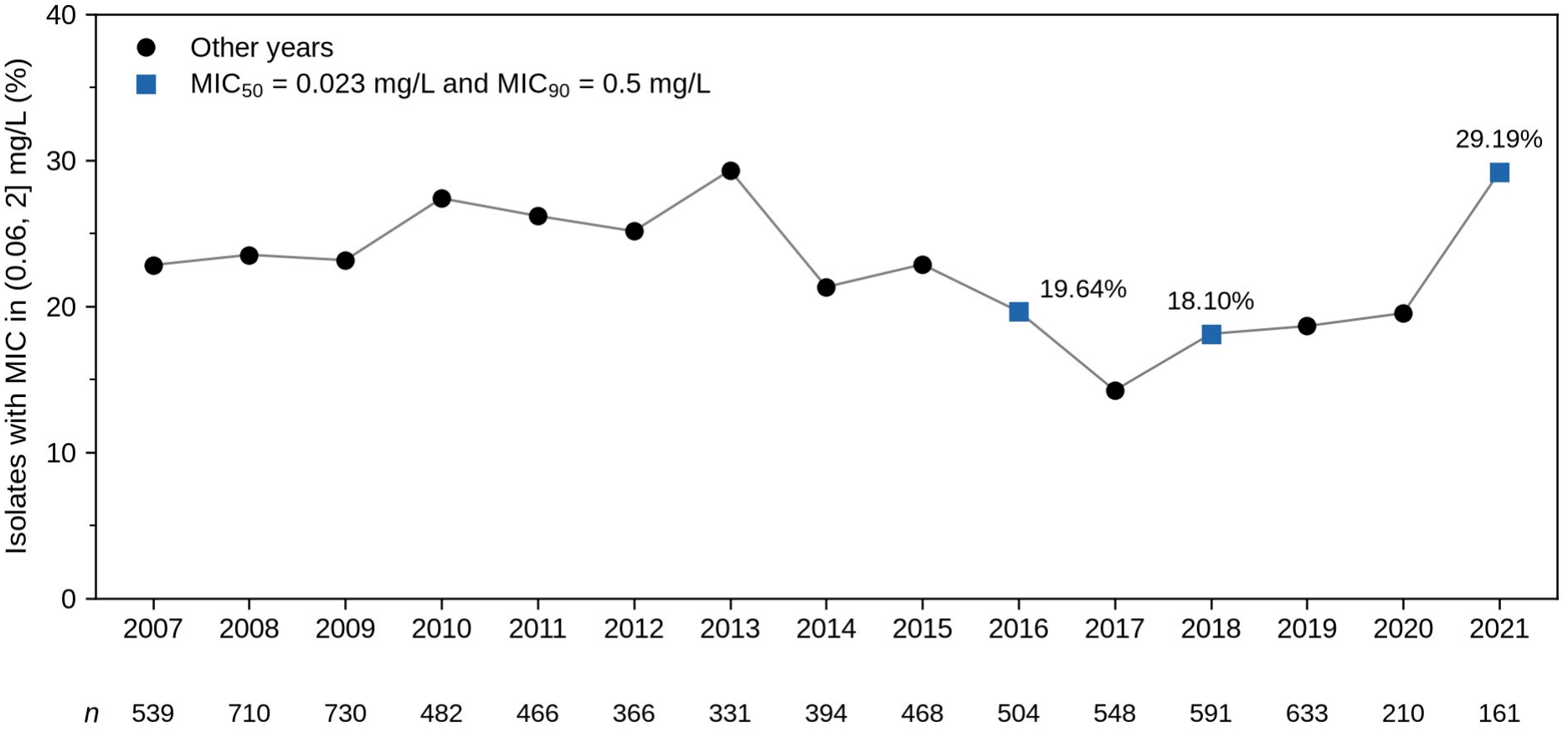
The same MIC50 and MIC90 can describe different collections. Penicillin in fifteen annual collections of invasive pneumococci from Madrid [4]: share of isolates between 0.06 and 2 mg/L, with sample sizes below the years. Blue squares mark 2016, 2018 and 2021, which share MIC50 and MIC90 (0.023 and 0.5 mg/L) yet differ by 11 percentage points. Supplementary Figure S1 shows the annual MIC50 and MIC90.

An incomplete report still establishes more than it prints, and MIC-50-90 was written to work out exactly how much. Brookshire et al. tested 67 canine staphylococci against ampicillin, with a susceptibility breakpoint of 0.25 mg/L [7]. The reported MIC50 (≤0.12 mg/L), MIC90 (0.5 mg/L) and range establish that between 7 and 33 of the isolates, 10% to 49%, had an MIC above the breakpoint, and that between 1 and 32 had an MIC of 0.5 mg/L. The paper also prints one count, 59 susceptible isolates. With it the first answer is exact, 8 isolates or 12%, and the second narrows to between 2 and 7. Such limits are tedious to work out by hand, and a hand calculation does not show which further number would help most.

Existing methods solve neighboring problems (Table 1). Statistical models of MIC distributions need the complete table [8–11]. Estimators for meta-analysis turn reported quantiles into a mean and standard deviation [12,13], and tests such as GRIM check whether a reported mean is possible for whole-number data [14]. Probability bounds [15–18] and multinomial confidence regions [19–22] supply the mathematics used here. To the author’s knowledge, no available tool starts from an incomplete MIC report and says what it establishes, what to ask for and what to publish.

**Table 1.**
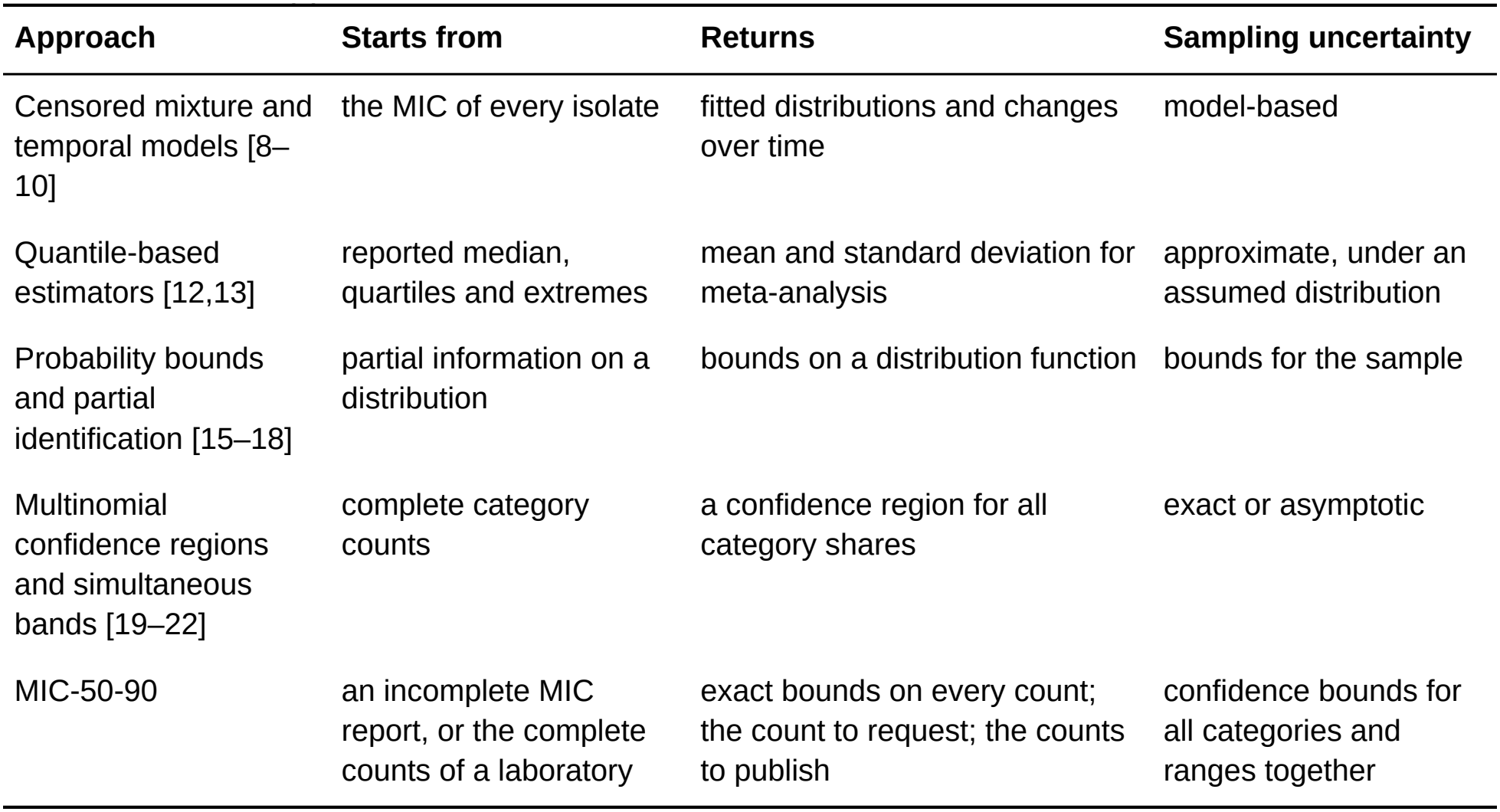
Related approaches and what each returns.

MIC-50-90 fills this gap, and this paper makes four contributions. First, for any incomplete report the software computes the smallest and largest number of isolates that each category, and each range of categories, can hold. These limits, called bounds below, use no statistical model and cannot be narrowed without new information. Second, it names the one additional count that would narrow an open answer most. Third, for a laboratory that holds the complete table, it selects the fewest counts that let readers verify the stated conclusions, and two counts are proved to suffice when the conclusions apply one criterion. Fourth, it carries the bounds over from the tested isolates to the population they were sampled from, using a new theorem that replaces a search over thousands of possible tables with at most one table per category.

## 2 Software description

### 2.1. Software architecture

MIC-50-90 is a Python package that needs only NumPy and SciPy [23,24]. One calculation engine serves three interfaces: a Python API, a command line and three Galaxy tools, which run the same analyses in a web browser [25] (Figure 2). The engine reads a report from a JSON or CSV file and checks it for contradictions. It turns every reported value into a limit on a cumulative count, the number of isolates at or below a concentration, and computes the bounds. Every analysis writes an HTML report in plain language, CSV and JSON files, plots and a reusable input file. The command line handles single reports (distribution), many reports at once (batch), laboratory reporting (reporting-audit) and the check of a received report (verify-report).

**Figure 2.**
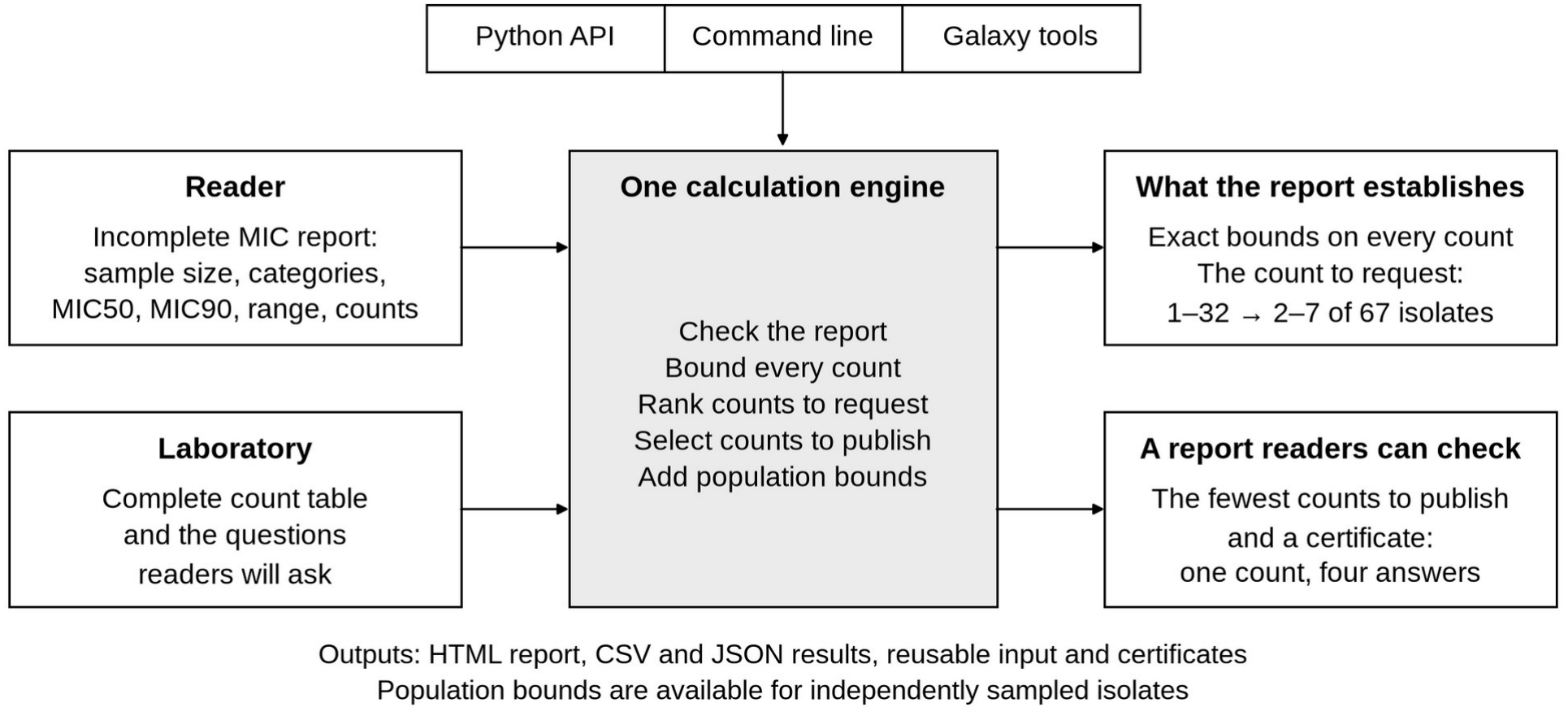
One calculation engine for two kinds of user. A reader enters an incomplete report and receives exact bounds and the count worth requesting. A laboratory enters its complete counts and questions and receives the counts to publish with a certificate.

### 2.2. Software functionalities

Table 2 lists the analyses and what each of them needs. The first four concern the tested isolates themselves and need no assumption about how they were sampled.

**Table 2.** Choosing the analysis.

| **You want to** | **You provide** | **MIC-50-90 returns** |
|---|---|---|
| know how many isolates lie above a breakpoint or in any MIC category | sample size, MIC categories, MIC50, MIC90, range and any printed counts | the smallest and largest count of every category and range |
| decide what to ask the authors for | the same report and your question | the count that narrows the answer most; a request plan for several questions |
| publish a short table that readers can verify | the complete counts and the questions readers will ask | the fewest counts that keep every answer, with a certificate |
| check a report you received | its certificate | every answer, recomputed from the published numbers |
| describe the population the isolates came from | isolates sampled independently from that population; a confidence level | confidence bounds for all categories and ranges together |
| describe a new farm, plant, state or year | complete data from comparable units | calibrated bounds for the new unit |

To find out what a report establishes, the user enters the sample size, the MIC categories of the panel and whatever the source prints: MIC50 and MIC90, the lowest and highest observed category, and any counts or percentages. A count may be exact, a range (“fewer than five isolates” becomes 0–4) or a rounded percentage, which stands for every count that rounds to it. The program returns the smallest and largest possible count of every category and range. If the source does not say how it computed MIC50 and MIC90, several rules can be entered side by side and the bounds cover all of them.

MIC tests record intervals, and the program keeps track of them. For chloramphenicol in the canine collection the lowest concentration tested was 4 mg/L, and the printed percentages correspond to 33 isolates at or below it and 34 at 8 mg/L. The breakpoint was later lowered from 8 to 2 mg/L [7]. The 34 isolates certainly exceed the new breakpoint and the other 33 may or may not, so the answer is 34–67 isolates, at least 51%. The report adds that a test at lower concentrations, rather than another count, would narrow this answer (Supplementary Figure S3).

When an answer is still open, the program names the count to request: the cumulative count that narrows the answer most whatever its value turns out to be. When no single count is certain to narrow the answer, it names the one that narrows it most on average. Once the count is entered, the program keeps all earlier entries and shows how the bounds have changed. For several questions at once, planning functions build the cheapest sequence of requests for costs set by the user.

A laboratory starts from the other side. It enters its complete table together with the questions its readers will ask, for example whether fewer than 5% of isolates lie above each of several thresholds. The program selects the fewest counts that settle these questions and writes a certificate, a small file with the published numbers and the questions. A reader checks the certificate with the verify-report command, the Galaxy tool or a standalone script, each of which recomputes the answers from the published numbers alone (Appendix B).

For isolates sampled independently from one population, the program adds confidence bounds that hold for all categories and ranges together at the chosen level. For surveillance organized in units such as farms, plants, states or years, it calibrates bounds for a new unit from the complete data of comparable units [26,27]; this was evaluated on public poultry and retail-meat data [28,29]. Likelihood, Bayesian and maximum-entropy analyses can be run beside the bounds to show what a model would add (Appendix A).

### 2.3. Sample code snippet

The snippet reproduces the ampicillin example of Section 3.1. It runs after pip install mic-50-90==2.0.0 in the root folder of the repository. The input file contains the report:

~~~
{“n”: 67, “unit”: “mg/L”, “panel”: {“levels”: [0.12, 0.25, 0.5, 1]},
“summaries”: {“minimum”: “<=0.12”, “maximum”: “>1”, “quantiles”: [
{“probability”: “.5”, “category”: “<=0.12”, “convention”: “ceiling”},
{“probability”: “.9”, “category”: “0.5”, “convention”: “ceiling”}]}}
~~~

The first call bounds every category. The second adds the published count of 59 isolates at or below 0.25 mg/L.

~~~
import json
from pathlib import Path
from mic_50_90.distribution_workflow import analyse_distribution
raw = json.loads(Path(
“examples/biological_cases/ampicillin-67-summaries.json”).read_text()) before = analyse_distribution(raw)
raw[“additional_counts”] = [{“threshold”: 0.25, “relation”: “<=“, “count”: 59, “n”: 67, “unit”: “mg/L”, “source”: “Table 1”}]
after = analyse_distribution(raw) for r in (before, after):
c = r[“sample”][“categories”][2] # category 0.5 mg/L print(c[“count_lower”], c[“count_upper”])# 1 32, then 2 7
~~~

Category 0.5 mg/L moves from 1–32 to 2–7 of 67 isolates. With “iid”: true in the input, each result also holds the 95% population bounds of Section 3.1 under “population”.

### 2.4. How the bounds are computed

Every value in a report can be rewritten as a limit on a cumulative count. With 67 isolates, MIC90 is by the usual rule the 61st result in increasing order, so MIC90 = 0.5 mg/L means that at least 61 isolates lie at or below 0.5 mg/L and at most 60 below it. In the same way MIC50, the 34th result, puts at least 34 isolates at or below its concentration. A breakpoint between MIC50 and MIC90 is therefore exceeded by more than a tenth and at most half of the isolates, whatever the sample size. The program combines all such limits and finds the smallest and largest count of each category and range [30,31]. Each of these extremes is reached by a complete table that agrees with the report, so the bounds are exact. The counts to request and to publish are found by a search over the possible answers, in the tradition of optimal recovery, decision trees and certificates [32–34].

Bounds for the population have to allow for two things at once: the table is not fully known, and the isolates are only a sample. The program therefore computes confidence limits that hold for every table compatible with the report [19,21,35], so they are valid whichever table is the true one. The user chooses the construction before seeing the data. Bonferroni, the default, suits questions about the share above or below a concentration, and range-calibrated suits single categories and ranges inside the distribution; two further constructions refine these limits by search (Appendix A). The default was chosen in a comparison planned in advance: across 120,000 simulated collections with independent sampling, no alternative narrowed the intervals by the preset margin of 5% (Appendix D).

A report can be compatible with thousands of complete tables: 7938 for the ampicillin summaries. Population bounds must hold for all of them, which suggests one calculation per table. The central result of this work, the endpoint theorem, removes this cost for the range-calibrated construction. Under a condition that the program checks for the sample size at hand, a few tables, one per category boundary, give exactly the same bounds as all compatible tables together. For ampicillin (Figure 3), five tables replace 7938 (Figure 4) and the calculation takes 0.06 instead of 4.7 seconds. The algebraic core of its proof is checked in the Lean proof assistant [36].

**Figure 3.**
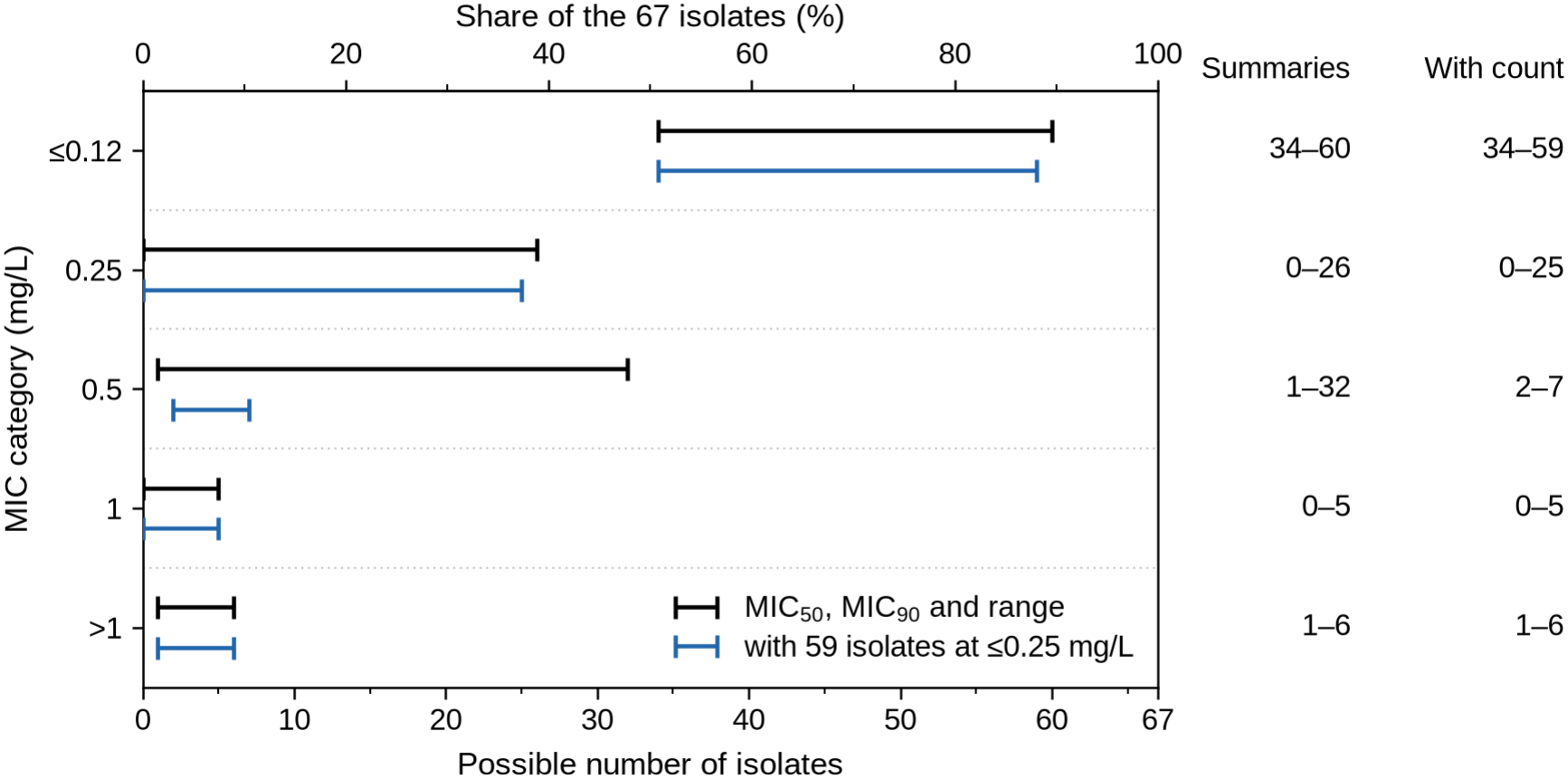
What an incomplete report establishes: ampicillin in 67 canine staphylococci [7]. Smallest and largest possible number of isolates in each MIC category, from MIC50, MIC90 and the range (black) and after adding the published count of 59 isolates at or below 0.25 mg/L, the susceptibility breakpoint (blue). The columns print the same bounds.

**Figure 4.**
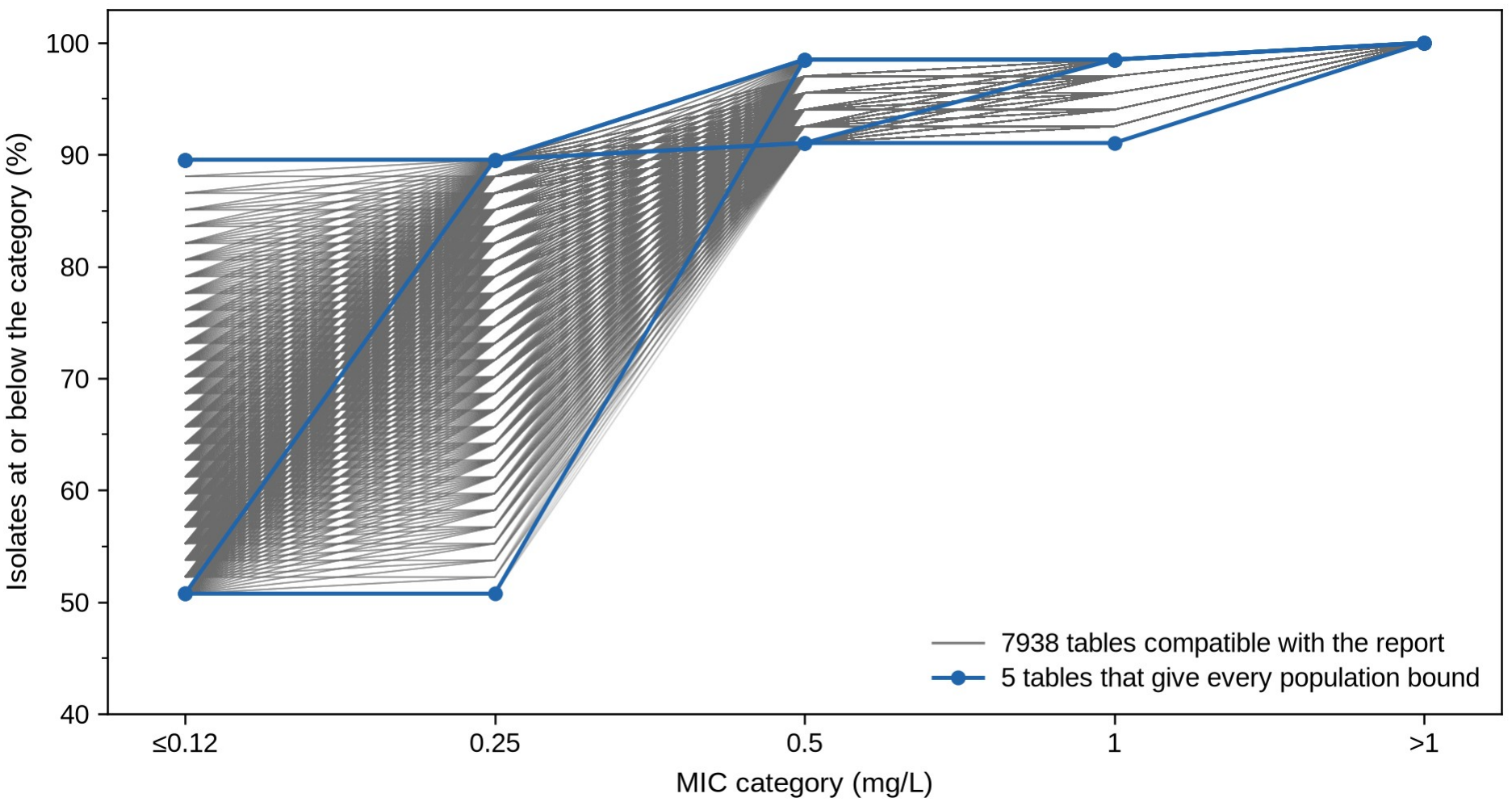
The endpoint theorem. Each grey line is one of the 7938 complete tables compatible with the ampicillin summaries, drawn as cumulative percentages. The five blue tables give every 95% population bound that the full set gives.

The other guarantees are proved too. The sample bounds are exact. Two published counts can verify any number of conclusions that use one criterion, such as below 5%, and the program finds the cheapest pair. Requests follow the cheapest possible plan. Calibrated bounds stay valid when true counts are added later. The Technical Archive gives each proof with its conditions.

### 2.5. Verification

Every function was evaluated separately (Table 3) with version 2.0.0 on a high-performance computing cluster. The population bounds were evaluated on complete tables from public surveillance data: 610 collections (called cohorts in the appendices) that span six bacterial genera, eleven host species or products and the years 1997–2024 [29,37], in addition to twenty collections used during development [37,38]. The rule that names the count to request was chosen on 545 further collections and evaluated on 601 not used before. The code is covered by 1607 automated tests; when errors were deliberately introduced into thirteen critical functions, the tests detected 1294 of 1327, and the other 33 changes were shown to leave the results unchanged. The evaluation folder of the repository holds protocols, inputs, scripts and results.

**Table 3.** Evaluation of each function. Appendix D and Supplementary Table S1 give the full record.

| **Function** | **Evaluated on** | **Result** |
|---|---|---|
| Bounds for the tested isolates | An independent probability-bounds implementation [15]; a separate integer solver on 39 public distributions | All 17,658 intervals and all 10,062 bounds agreed. |
| The count to request | 601 public collections, not used to choose the rule, reduced to MIC50, MIC90 and range; 3570 categories left open | The named count narrowed the possible range of a category by a median of 84% and fixed it exactly in 38% of cases. In 86% of cases no other single count would have narrowed it more; the other counts narrowed it by a median of 17%. |
| The report of a laboratory | 180 reporting tasks from 60 collections | The selected reports used 115 counts instead of 405 and kept all 1809 answers, each recomputed by a recipient from the certificate. |
| Bounds for the population | 3.66 million reports simulated from complete surveillance tables | At a nominal 95%, all ranges were covered together in 99.81% of reports (Bonferroni) and 99.91% (range-calibrated). Median computing time was 0.04 to 0.21 seconds per collection. |

## 3. Illustrative examples

### 3.1. Reading a published report

Brookshire et al. describe 67 canine staphylococci, 62 *Staphylococcus pseudintermedius* and five *S. schleiferi* [7]. For ampicillin the paper gives MIC50 ≤0.12 mg/L, MIC90 0.5 mg/L and an observed maximum above 1 mg/L. From these values alone MIC-50-90 bounds every category (Figure 3): category 0.5 mg/L, for instance, holds between 1 and 32 isolates. Asked which single count would narrow this range most, the program names the number of isolates at or below 0.25 mg/L. The paper prints that number, 59, as its count of susceptible isolates, and with it category 0.5 mg/L holds 2–7 isolates, or 2.99–10.45% of the collection.

On 601 surveillance collections reduced in the same way to MIC50, MIC90 and range, the named count narrowed an open category by a median of 84% (Table 3).

If the 67 isolates are treated as an independent sample from one population with this mix of species, the same step carries over to that population. At 95% confidence, the summaries alone place the population share above the breakpoint between 3.3% and 64.9%, and the one printed count narrows it to 4.1–25.1% (Supplementary Figure S2 shows category 0.5 mg/L).

### 3.2. Preparing a report that readers can check

An FDA collection contains 276 canine *Escherichia coli* isolates tested against amikacin [37]. Suppose the laboratory wants its readers to be able to check that fewer than 5% of isolates lie above each of 4, 8, 16 and 32 mg/L, an illustrative criterion. MIC50 and MIC90 allow up to 27 isolates above each threshold, so none of the four statements can be checked. The program selects one count to publish: eight isolates above 4 mg/L. Every higher threshold counts a subset of these eight, and 8 of 276 is 2.90%, so this single number settles all four statements (Supplementary Figure S5). A reader confirms them from the certificate with verify-report.

In 180 such tasks built from 60 surveillance collections, the selected reports needed 115 counts, where printing every count that the summaries left open would have needed 405, and they kept all 1809 answers (Figure 5).

**Figure 5.**
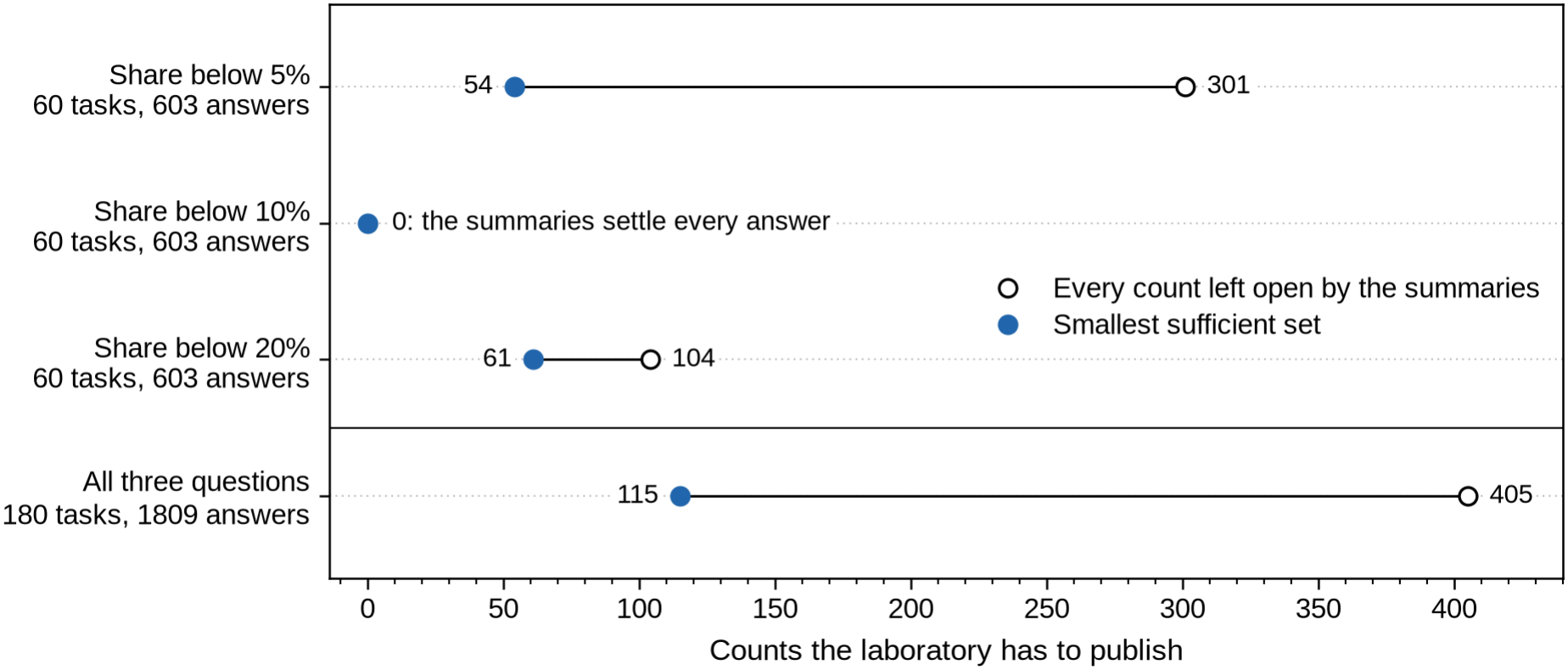
Counts that a laboratory has to publish so that readers can check every answer, in 180 tasks from 60 collections. The questions ask whether the share of isolates above each threshold is below an illustrative 5%, 10% or 20%. Open circles: every count left open by MIC50 and MIC90. Blue circles: the smallest sufficient set selected by the program.

### 3.3. Designing the tables of a surveillance report

Public monitoring data for 2024 from Germany, Poland and Sweden [39–41] provided 39 complete MIC distributions, 6992 results from 1583 isolates, matched across the three countries by organism, host, antimicrobial and panel. Each distribution was reduced to MIC50 and MIC90, as a compact report would do. From these summaries alone, the least certain share in a distribution was known only to within a median of 9.8 percentage points. Adding 113 of the 294 possible cumulative counts reduced this median to 0.6 points and determined 16 distributions completely (Figure 6). An optimization script in the reproduction package chose these counts so that every comparison between countries kept its conclusion and its confidence limits moved by at most two percentage points. MIC-50-90 computed every bound. A reporting body can use the same calculation to decide how many columns its tables need.

**Figure 6.**
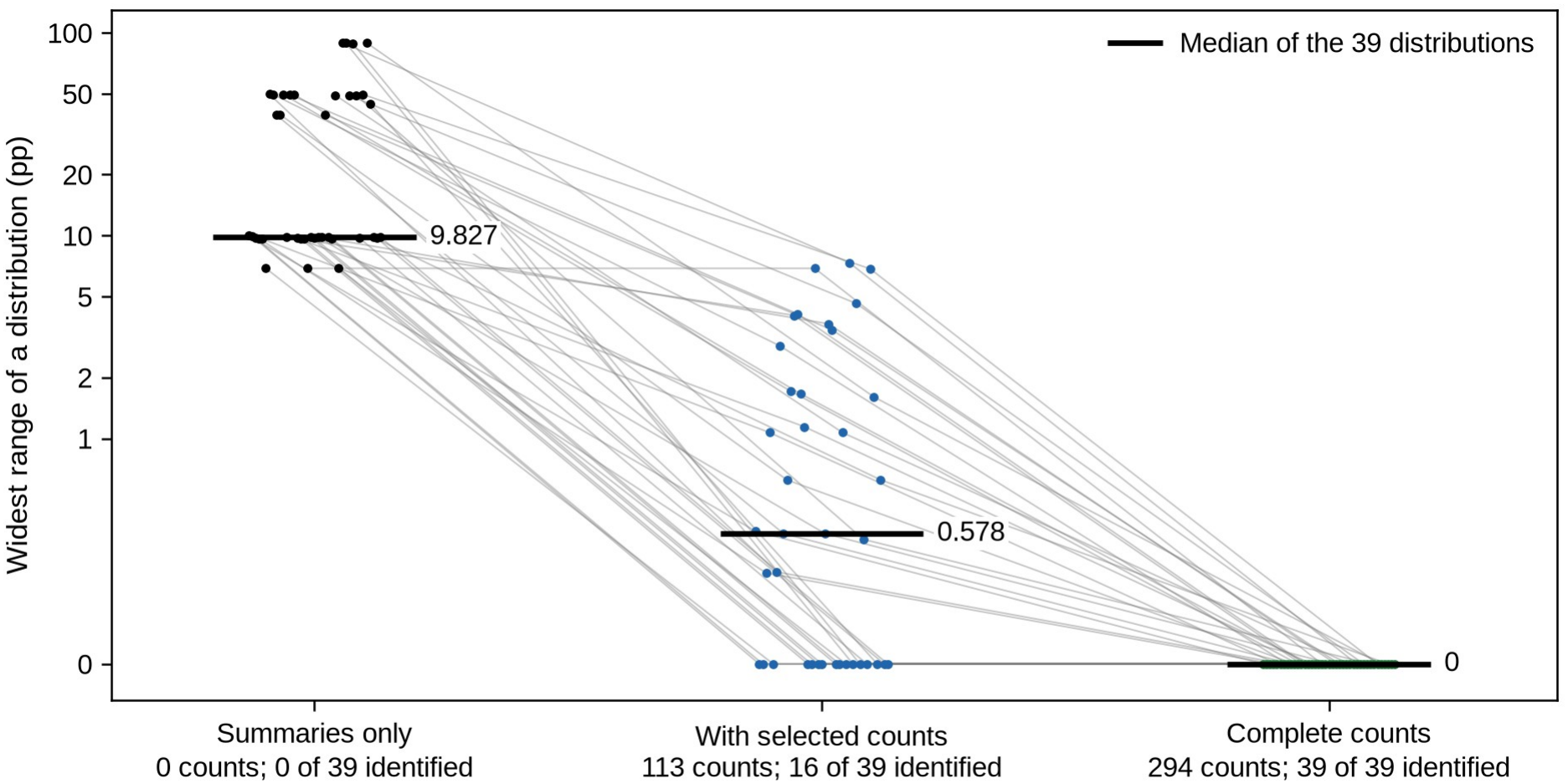
Public monitoring data from three countries [39–41]: the widest bound of each of 39 distributions, in percentage points, from MIC50 and MIC90 alone, with 113 selected counts and with all 294 cumulative counts. Lines connect the same distribution, and horizontal bars mark the medians (9.8, 0.6 and 0). The vertical scale is linear up to 1 and logarithmic above it.

## 4. Impact

A reader can state exactly what a summary report establishes, instead of discarding it or guessing. Results published only as MIC50 and MIC90 can enter comparisons and meta-analyses, and older results can be read again against a revised breakpoint (Section 2.2 and Appendix C). An author asked for more data can be asked for one named count. A laboratory or journal that cannot print complete tables can print the few counts that keep its conclusions verifiable: reporting guidance such as the MICRO checklist says what a report should contain [42], and MIC-50-90 computes which counts are enough for the questions at hand. A reviewer can check a submitted table in seconds. The Galaxy tools are installed on the public servers usegalaxy.org, usegalaxy.eu and usegalaxy.org.au and run there without local installation.

The bounds assume no distributional model and hold for every table a report allows, so under independent sampling their coverage is guaranteed to be at least the stated level and is in practice higher. In 18,000 simulated collections from six different populations, they contained all five tail shares together in at least 99.6% of collections for every population. Intervals from parametric and Bayesian models were narrower but contained them in 0 to 99.7% of collections, depending on whether the model matched the population (Appendix D).

The intended users are surveillance laboratories, clinical and veterinary microbiologists, meta-analysts, reviewers and bodies that design surveillance reports.

## 5. Conclusions

MIC50 and MIC90 leave most of an MIC distribution undetermined: a breakpoint between them is exceeded by anything from 10% to 50% of the isolates, and even with one category count, confidence intervals were a median of 3.7 times wider than those from complete tables. MIC-50-90 turns this loss into exact statements. It tells a reader what a report establishes and which count would settle an open question. It tells a laboratory which few counts make its conclusions verifiable. And it carries these answers over to the source population when the isolates were sampled independently. Its guarantees are proved, its calculations independently checked, and all of its results can be reproduced from the supplied package.

## Supporting information

Supplementary Appendix A. How the program works

Supplementary Appendix B. User guide

Supplementary Appendix C. Worked examples

Supplementary Appendix D. Evaluation

Technical Archive. Definitions, formal results and proofs

Supplementary Table S1. Software verification record

## 6. Software and data availability

MIC-50-90 2.0.0 is available under the MIT license from GitHub (https://github.com/maciejkochanowski/mic-50-90, release v2.0.0), from PyPI and Bioconda (package mic-50-90), as a container image (ghcr.io/maciejkochanowski/mic-50-90), as three Galaxy tools in the Galaxy Tool Shed (repository suite_mic_50_90, owner iuc) and archived on Zenodo [43] and Software Heritage. The repository holds the examples of this paper (folders examples/biological_cases, examples/received_report and examples/appendix) and the evaluation of Section 2.5 with its protocols, inputs, scripts and results (folder evaluation); the evaluation uses public data only. The reproduction package [44] holds the tested 2.0.0 wheel, the cluster jobs and their records, the simulations and the code that draws every figure. Appendices A to D explain how the program works, guide the user, give worked examples and report the evaluation. The Technical Archive holds the definitions and proofs, and Supplementary Table S1 and Supplementary Figures S1–S6 complete the material.

## CRediT authorship contribution statement

Maciej Kochanowski: Conceptualization, Methodology, Software, Validation, Formal analysis, Data curation, Visualization, Resources, Writing – original draft, Writing – review & editing, Project administration.

## Acknowledgements

The author gratefully acknowledges Poland’s high-performance computing infrastructure PLGrid (ACK Cyfronet AGH) for providing computer facilities and support within computational grant no. PLG/2026/019650.

## Declaration of generative AI and AI-assisted technologies in the manuscript preparation process

During the preparation of this work the author used Claude (Anthropic) and OpenAI Codex (OpenAI) to assist with code development and manuscript corrections. After using these tools, the author reviewed and edited the content as needed and takes full responsibility for the content of the published article.

## References

[1] Schwarz S, Silley P, Simjee S, Woodford N, van Duijkeren E, Johnson AP, et al. Editorial: Assessing the antimicrobial susceptibility of bacteria obtained from animals. J Antimicrob Chemother 2010;65:601–4. 10.1093/jac/dkq037.

[2] Feßler AT, Wang Y, Burbick CR, Diaz-Campos D, Fajt VR, Lawhon SD, et al. Antimicrobial susceptibility testing in veterinary medicine: performance, interpretation of results, best practices and pitfalls. One Health Adv 2023;1:26. 10.1186/s44280-023-00024-w.

[3] Kahlmeter G, Turnidge J. How to: ECOFFs—the why, the how, and the don’ts of EUCAST epidemiological cutoff values. Clin Microbiol Infect 2022;28:952–4. 10.1016/j.cmi.2022.02.024.

[4] de Miguel S, Pérez-Abeledo M, Ramos B, García L, Arce A, Martínez-Arce R, et al. Evolution of Antimicrobial Susceptibility to Penicillin in Invasive Strains of Streptococcus pneumoniae during 2007–2021 in Madrid, Spain. Antibiotics 2023;12:289. 10.3390/antibiotics12020289.

[5] Zelenitsky SA, Rubinstein E, Ariano RE, Zhanel GG, Canadian Antimicrobial Resistance Alliance. Integrating pharmacokinetics, pharmacodynamics and MIC distributions to assess changing antimicrobial activity against clinical isolates of Pseudomonas aeruginosa causing infections in Canadian hospitals (CANWARD). J Antimicrob Chemother 2013;68 Suppl 1:i67–72. 10.1093/jac/dkt028.

[6] Mazloom R, Jaberi-Douraki M, Comer JR, Volkova V. Potential Information Loss Due to Categorization of Minimum Inhibitory Concentration Frequency Distributions. Foodborne Pathog Dis 2018;15:44–54. 10.1089/fpd.2017.2301.

[7] Brookshire WC, Ballard LD, Langston VC, Park JY, Seo KS. Staphylococcal skin infection isolates from dogs without recent antibiotic exposure are 100% susceptible to clindamycin. Front Vet Sci 2025;11:1512582. 10.3389/fvets.2024.1512582.

[8] Aerts M, Teng KT, Jaspers S, Sanchez JA. A multicategory logit model detecting temporal changes in antimicrobial resistance. PLoS ONE 2022;17:e0277866. 10.1371/journal.pone.0277866.

[9] Zhang M, Wang C, O’Connor A. A hierarchical Bayesian latent class mixture model with censorship for detection of linear temporal changes in antibiotic resistance. PLoS ONE 2020;15:e0220427. 10.1371/journal.pone.0220427.

[10] Jaspers S, Aerts M, Verbeke G, Beloeil PA. A new semi-parametric mixture model for interval censored data, with applications in the field of antimicrobial resistance. Comput Stat Data Anal 2014;71:30–42. 10.1016/j.csda.2013.01.024.

[11] Turnidge J, Kahlmeter G, Kronvall G. Statistical characterisation of bacterial wild-type MIC value distributions and the determination of epidemiological cut-off values. Clin Microbiol Infect 2006;12:418–25. 10.1111/j.1469-0691.2006.01377.x.

[12] McGrath S, Zhao X, Steele R, Thombs BD, Benedetti A, DEPRESsion Screening Data (DEPRESSD) Collaboration. Estimating the sample mean and standard deviation from commonly reported quantiles in meta-analysis. Stat Methods Med Res 2020;29:2520–37. 10.1177/0962280219889080.

[13] Wan X, Wang W, Liu J, Tong T. Estimating the sample mean and standard deviation from the sample size, median, range and/or interquartile range. BMC Med Res Methodol 2014;14:135. 10.1186/1471-2288-14-135.

[14] Brown NJL, Heathers JAJ. The GRIM Test: A Simple Technique Detects Numerous Anomalies in the Reporting of Results in Psychology. Soc Psychol Personal Sci 2017;8:363–9. 10.1177/1948550616673876.

[15] Gray N, Ferson S, De Angelis M, Gray A, Baumont de Oliveira F. Probability bounds analysis for Python. Softw Impacts 2022;12:100246. 10.1016/j.simpa.2022.100246.

[16] Ferson S, Kreinovich V, Ginzburg L, Myers DS, Sentz K. Constructing Probability Boxes and Dempster-Shafer Structures. SAND2002-4015. Albuquerque, NM: Sandia National Laboratories; 2003. 10.2172/809606.

[17] Škulj D. A complete characterization of normal cones and extreme points for p-boxes. Fuzzy Sets Syst 2023;466:108450. 10.1016/j.fss.2022.12.006.

[18] Manski CF. Partial Identification of Probability Distributions. New York: Springer; 2003. 10.1007/b97478.

[19] Westfall PH, Young SS. p Value Adjustments for Multiple Tests in Multivariate Binomial Models. J Am Stat Assoc 1989;84:780–6. 10.1080/01621459.1989.10478837.

[20] Weine E, McPeek MS, Abney M. Application of Equal Local Levels to Improve Q-Q Plot Testing Bands with R Package qqconf. J Stat Softw 2023;106:1–31. 10.18637/jss.v106.i10.

[21] Chafaï D, Concordet D. Confidence Regions for the Multinomial Parameter With Small Sample Size. J Am Stat Assoc 2009;104:1071–9. 10.1198/jasa.2009.tm08152.

[22] Malloy ML, Tripathy A, Nowak RD. Optimal Confidence Sets for the Multinomial Parameter. In: 2021 IEEE International Symposium on Information Theory (ISIT), IEEE; 2021, p. 2173–8. 10.1109/ISIT45174.2021.9517964.

[23] Harris CR, Millman KJ, van der Walt SJ, Gommers R, Virtanen P, Cournapeau D, et al. Array programming with NumPy. Nature 2020;585:357–62. 10.1038/s41586-020-2649-2.

[24] Virtanen P, Gommers R, Oliphant TE, Haberland M, Reddy T, Cournapeau D, et al. SciPy 1.0: fundamental algorithms for scientific computing in Python. Nat Methods 2020;17:261–72. 10.1038/s41592-019-0686-2.

[25] The Galaxy Community. Galaxy for accessible, reproducible, and collaborative data analyses: 2026 update. Nucleic Acids Res 2026;54:W105–16. 10.1093/nar/gkag469.

[26] Angelopoulos AN, Bates S. Conformal Prediction: A Gentle Introduction. Found Trends Mach Learn 2023;16:494–591. 10.1561/2200000101.

[27] Bellotti A. Constructing normalized nonconformity measures based on maximizing predictive efficiency. Proc Mach Learn Res 2020;128:41–54. https://proceedings.mlr.press/v128/bellotti20a.html.

[28] U.S. Department of Agriculture, Food Safety and Inspection Service. Raw Poultry Sampling: fiscal-year 2020–2022 data and data dictionary [dataset]. https://www.fsis.usda.gov/news-events/publications/raw-poultry-sampling [accessed 27 September 2026].

[29] U.S. Food and Drug Administration. NARMS Integrated Reports/Summaries: isolate-level data for retail meats and food-producing animals [dataset]. 2026. https://www.fda.gov/animal-veterinary/national-antimicrobial-resistance-monitoring-system/integrated-reportssummaries [accessed 2 November 2026].

[30] Fulkerson DR, Gross OA. Incidence matrices and interval graphs. Pac J Math 1965;15:835–55. 10.2140/pjm.1965.15.835.

[31] Dechter R, Meiri I, Pearl J. Temporal constraint networks. Artif Intell 1991;49:61–95. 10.1016/0004-3702(91)90006-6.

[32] Micchelli CA, Rivlin TJ. A Survey of Optimal Recovery. In: Micchelli CA, Rivlin TJ, editors. Optimal Estimation in Approximation Theory, New York: Plenum Press; 1977, p. 1–54. 10.1007/978-1-4684-2388-4_1.

[33] Cicalese F, Laber E, Saettler AM. Diagnosis determination: decision trees optimizing simultaneously worst and expected testing cost. Proc Mach Learn Res 2014;32:414–22. https://proceedings.mlr.press/v32/cicalese14.html.

[34] Grossman T, Komargodski I, Naor M. Instance Complexity and Unlabeled Certificates in the Decision Tree Model. In: Vidick T, editor. 11th Innovations in Theoretical Computer Science Conference (ITCS 2020), vol. 151, Dagstuhl, Germany: Schloss Dagstuhl – Leibniz-Zentrum für Informatik; 2020, p. 56:1-56:38. 10.4230/LIPIcs.ITCS.2020.56.

[35] Clopper CJ, Pearson ES. The use of confidence or fiducial limits illustrated in the case of the binomial. Biometrika 1934;26:404–13. 10.1093/biomet/26.4.404.

[36] de Moura L, Ullrich S. The Lean 4 Theorem Prover and Programming Language. In: Platzer A, Sutcliffe G, editors. Automated Deduction – CADE 28, Cham: Springer; 2021, p. 625–35. 10.1007/978-3-030-79876-5_37.

[37] U.S. Food and Drug Administration. 2017–2024 Animal Pathogen AMR Data [dataset]. 2026. https://www.fda.gov/animal-veterinary/national-antimicrobial-resistance-monitoring-system/2017-2024-animal-pathogen-amr-data [accessed 30 September 2026].

[38] NORM/NORM-VET. Usage of Antimicrobial Agents and Occurrence of Antimicrobial Resistance in Norway 2024. Tromsø / Ås / Oslo; 2025. https://www.fhi.no/contentassets/00f0b4a7a3d242c89b931c3badefdaf3/norm-norm-vet-2024-komplett.pdf [accessed 30 September 2026].

[39] Federal Institute for Risk Assessment. 2024 antimicrobial resistance monitoring results complementing the European Union Summary Report on Antimicrobial Resistance in zoonotic and indicator bacteria from humans, animals and food in 2023/2024 – Germany. Version v1 [dataset]. Zenodo; 2026. 10.5281/zenodo.18021075.

[40] National Veterinary Research Institute. 2024 antimicrobial resistance monitoring results complementing the European Union Summary Report on Antimicrobial Resistance in zoonotic and indicator bacteria from humans, animals and food in 2023/2024 – Poland. Version v1 [dataset]. Zenodo; 2026. 10.5281/zenodo.18014424.

[41] National Veterinary Institute, Swedish Zoonosis Centre. 2024 antimicrobial resistance monitoring results complementing the European Union Summary Report on Antimicrobial Resistance in zoonotic and indicator bacteria from humans, animals and food in 2023/2024 – Sweden. Version v1 [dataset]. Zenodo; 2026. 10.5281/zenodo.18021987.

[42] Turner P, Fox-Lewis A, Shrestha P, Dance DAB, Wangrangsimakul T, Cusack TP, et al. Microbiology Investigation Criteria for Reporting Objectively (MICRO): a framework for the reporting and interpretation of clinical microbiology data. BMC Med 2019;17:70. 10.1186/s12916-019-1301-1.

[43] Kochanowski M. MIC-50-90: A Python package for bounding MIC distributions from incomplete susceptibility reports. Version 2.0.0 [software]. Zenodo; 2026. 10.5281/zenodo.24442629.

[44] Kochanowski M. Reproduction package for MIC-50-90 2.0.0: evaluation inputs, jobs, results and figure code. Version 2.0.0-2 [dataset]. Zenodo; 2026. 10.5281/zenodo.24455780.

