## Supplementary Appendix A. How the program works for "MIC-50-90: A Python package for bounding MIC distributions from incomplete susceptibility reports"

#### How the program works. MIC-50-90 2.0.0

#### Contents


A.1 Overview of the methods ... 1
A.2 What the summaries say about counts ... 2
A.3 Measurement intervals ... 3
A.4 Population bounds ... 3
A.5 Why a few tables are enough ... 3
A.6 Which count to request ... 4
A.7 What makes a laboratory report sufficient ... 5
A.8 Adding a count to a calibrated answer ... 5
A.9 Calibration for a new study unit and model-based analyses ... 5


This appendix explains in plain words what MIC-50-90 calculates and why the results are correct. Its running example is one published report: ampicillin in 67 canine staphylococci, with a susceptibility breakpoint of 0.25 mg/L (Appendix C.3). Appendix B shows how to operate the program, Appendix C follows published tables and surveillance data through to the result, and Appendix D reports the evaluation. The definitions and proofs are in the Technical Archive, and each section below says where to find them.

#### A.1 Overview of the methods

The program rests on a few mathematical results, each with its own assumptions (Table A.1). They are numbered as in the Technical Archive, and the program's report uses the same name, P6, for the endpoint theorem. Throughout, n is the number of isolates and K the number of recorded MIC categories.

Table A.1. The main results and where they are proved.

| Question | Result | Proof and checks |
| --- | --- | --- |
| Which counts does a report allow? | The smallest and largest count of every category and range, each reached by a complete table that fits the report (P5) | Technical Archive T2; Section A.2 |
| How is a threshold inside a measurement interval handled? | Isolates that certainly qualify are kept apart from those that possibly do (P7) | Technical Archive T3.5; Section A.3 |
| What does the report say about the population? | One confidence construction covers all ranges of adjacent categories at once (P4) | Technical Archive T3.1; Section A.4 |
| Must every compatible table be examined? | No. Under a condition that the program checks, at most K tables give every population bound (P6) | Technical Archive T3.3; Section A.5 |
| Which counts should be requested or reported? | When a count is necessary or sufficient, and how the cheapest sufficient set is found (P8–P12) | Technical Archive T4; Sections A.6–A.7 |

| Question | Result | Proof and checks |
| --- | --- | --- |
| How does a calibrated answer take in a new count? | Keep the original calibrated event and add the count | Technical Archive T5.5–T5.7; Section A.8 |

#### A.2 What the summaries say about counts

A quantile is a position in the ordered results, read under a stated rule. With 67 isolates and the ceiling rule, MIC50 is the 34th result and MIC90 the 61st. MIC90 in category 0.5 mg/L therefore says two things: fewer than 61 results lie below that category, and at least 61 lie at or below it. A reported minimum or maximum adds two more conditions: no result lies below the minimum, or above the maximum, and at least one result lies in that category.

Table A.2. Ampicillin, 67 canine staphylococci: possible counts above the breakpoint of 0.25 mg/L and in category 0.5 mg/L.

| Information | Isolates above 0.25 mg/L | Isolates in category 0.5 mg/L |
| --- | --- | --- |
| MIC50, MIC90 and observed extremes; ranks 34 and 61 | 7–33 | 1–32 |
| Also 59 results ≤0.25 mg/L | 8 | 2–7 |
| Same information, MIC90 read as rank 60 | 8 | 1–7 |

MIC50 and MIC90 alone can leave a large share open. When they fall in different categories, the share of isolates at or below a concentration between them can lie anywhere from the MIC50 rank to one less than the MIC90 rank, divided by n. This span approaches 40 percentage points as n grows (Figure A.1), so a larger collection does not replace a missing count. Read as a statement about resistance, a breakpoint that lies between MIC50 and MIC90 is exceeded by more than 10% and at most 50% of the isolates, whatever the sample size.

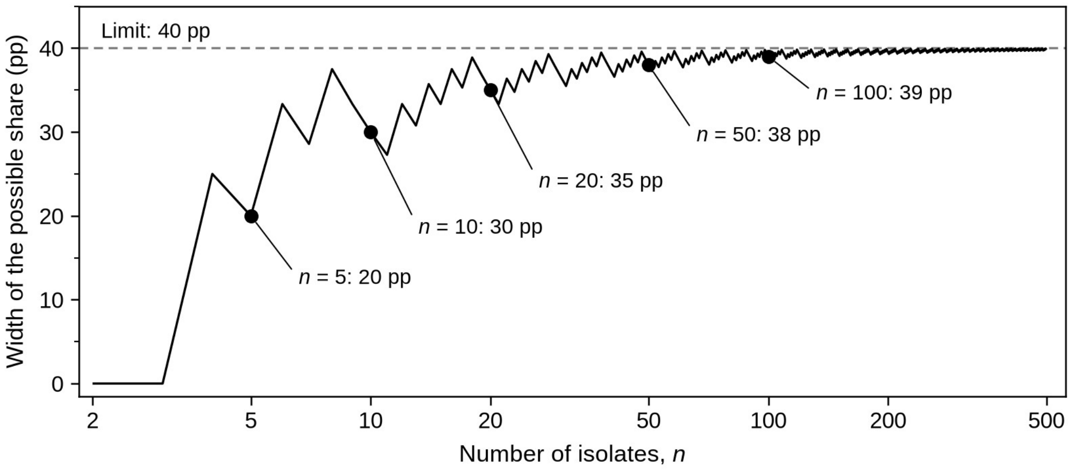


*Figure A.1. Width of the share that MIC50 and MIC90 leave open when they fall in different categories. The share at or below a concentration between them can lie anywhere from the MIC50 rank to one less than the MIC90 rank, divided by n. The curve is drawn for ceiling ranks, and points mark n = 5, 10, 20,*

*50 and 100. The width approaches 40 percentage points; the steps come from rounding the ranks at finite n.*

#### A.3 Measurement intervals

For a question such as MIC >2 mg/L, the program adds up the categories that lie entirely above 2 mg/L, which gives the certain contribution, and every category whose interval could reach above 2 mg/L, which gives the possible contribution. It then takes the smallest and largest of these sums over the same compatible tables, or over the same population confidence region (P7). The proof follows one isolate at a time. Whether an isolate qualifies is at least its certain membership and at most its possible membership, and these inequalities add up.

#### A.4 Population bounds

Population bounds rest on one assumption: the isolates were sampled independently from one distribution on a fixed set of categories. For every complete table compatible with the report, the chosen construction gives a simultaneous confidence region. The region for the incomplete report contains the region of every compatible table, so it contains the region of the true table whenever the report is correct.

Four constructions are available, and the choice is made by the kind of question before any interval is seen. Bonferroni, the default, spreads the allowed error over the $K - 1$ boundaries between categories, so it protects cumulative ranges, such as the share above a breakpoint, most tightly. Range-calibrated spreads it over all ranges of adjacent categories at once and is usually narrower for single categories and internal ranges (Appendix D.3). Joint-exact, which is Bonferroni narrowed by a joint exact test, and range-hunter, a separate construction, search the compatible tables within a time budget.

#### A.5 Why a few tables are enough

A report can allow thousands of compatible tables: 7938 for the ampicillin summaries and 546 after the added count. The program does not have to examine all of them. The endpoint theorem, P6 in the program's report, says which few tables are enough and gives a condition that the program checks before relying on them.

P6 states the following. Take one reading of the report that at least one complete table fits, and suppose the binomial limits satisfy the increment condition below. Then the count tables built by P5, one at each category boundary, give every lower and upper population bound of every range of adjacent categories, and at most $K$ different tables are needed. If $m_A$ and $M_A$ are the smallest and largest compatible counts in a range $A$, its population interval is $I_A = [L(m_A), U(M_A)]$, where $L$ and $U$ are the equal-tail binomial limits at the fixed simultaneous cutoff. The whole panel has share one and the empty range share zero.

This is not automatic. Each bound has to be reached by one set of population shares that adds up to one. The increment condition rules this out. For all whole numbers $x$ and $d$ with $0 \le x \le x + d \le n$, it requires

$$L(d) \le U(x + d) - U(x) \le U(d).$$

The tables anchored at positions zero and $K$ coincide, which leaves at most $K$ distinct tables. Figure A.2 shows the selected tables for the ampicillin example.

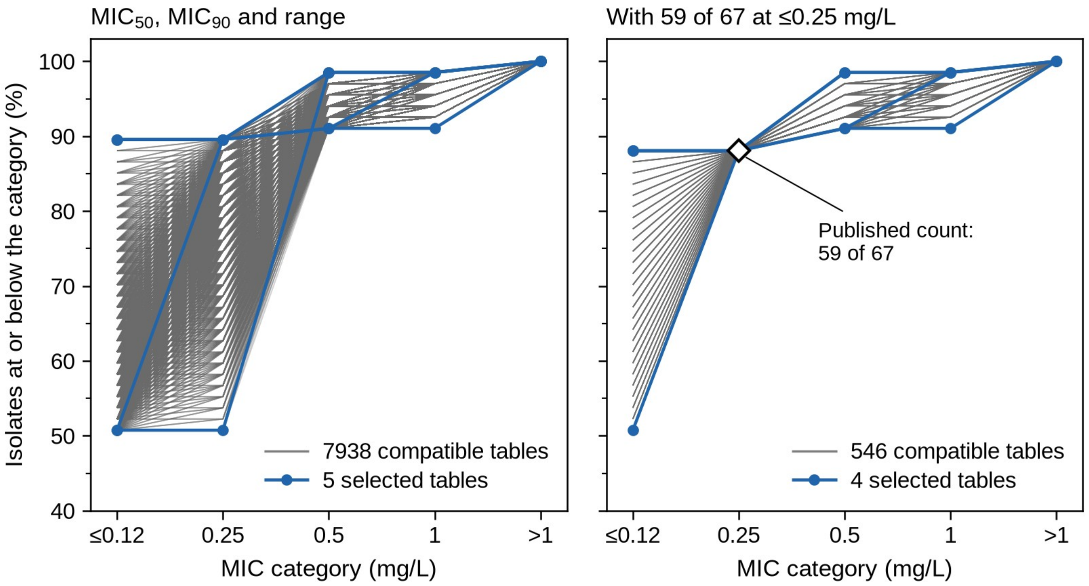


*Figure A.2. Ampicillin, 67 canine staphylococci. Every complete table compatible with MIC50, MIC90 and the observed range (7938, left) and with the published 59 of 67 at ≤0.25 mg/L added (546, right), each drawn as a grey cumulative line. The tables selected by P6 (blue), five and four distinct ones, give every 95% population bound that the full set gives. The diamond marks the published count.*

The argument was checked by an independent enumeration, by verified numerical examples and with the Lean proof assistant, which checks its algebraic core in the repository file formal/P6Core.lean. The complete proof is in Technical Archive T3.3, and the measured savings are in Appendix D.4.

### A.6 Which count to request

For one open question the result view names one cumulative count to request. It is the count that narrows the answer most whatever its value turns out to be. When no single count is certain to narrow the answer, it is the count that narrows it most on average over its possible values, and counts that are equal on that measure are separated by nearness to the category in question and then to the median. Appendix D.11 reports how much this count narrows the answer on public collections.

In a small controlled example, ten isolates have ceiling-rank MIC50 = 1 mg/L and MIC90 = 2 mg/L, and the questions are whether the shares above 2, 4 and 8 mg/L are below an illustrative 5% criterion. With one cost unit per count and no cost per round, at most two successive requests are needed, and the first asks for the count above 4 mg/L. If every request round also costs two units, asking for all three counts at once costs five.

On real data, the first cohort of the CDC/NARMS laboratory selection has 266 observations (examples/appendix/inputs/acquisition-laboratory). Its summaries already answer the illustrative 5% questions, so the program correctly asks for nothing. The recurrences and policies are in Technical Archive T4, and Appendix C.7 gives the commands for both examples.

### A.7 What makes a laboratory report sufficient

A report is sufficient for a set of questions when every compatible table gives the same answers to all of them.

Proposition P12 covers the most common case. With one reading of the report, summaries that are quantiles only and one common whole-number decision boundary across ordered tail questions, the questions are nested, and a sufficient report needs at most two boundary counts. The related results P8–P11 are in Technical Archive T4.

### A.8 Adding a count to a calibrated answer

A reader with a calibrated answer may later receive one more true count from the same isolates. The rule is to keep the original calibrated event and every condition already established, and to intersect them with the new count. On the event that the original calibration covered, the truth satisfies both, so the original guarantee survives any number of true updates, even when each next count depends on the earlier answers. Technical Archive T5.5–T5.7 gives the rule for single answers and for whole tables, with a counterexample that shows why the original event matters.

### A.9 Calibration for a new study unit and model-based analyses

Calibration for a new study unit answers a different question: what bounds hold for a new farm, establishment or year, given complete data from comparable reference units. It uses a fixed reference and scoring rule, separate calibration units and a stated set of quantities. Its guarantee rests on a finite rank argument and assumes that the calibration units and the new unit are exchangeable, which means that any ordering of these units is equally likely.

Model-based analyses answer yet another question: what a chosen model or reference implies for the same report. Each output states its own assumptions and diagnostics, and Appendix C.10 applies them to the ampicillin summaries.
