## Supplementary Appendix B. User guide for "MIC-50-90: A Python package for bounding MIC distributions from incomplete susceptibility reports"

#### User guide. MIC-50-90 2.0.0

#### Contents



- B.1 Install and start 1
- B.2 Read the source and choose the question 2
- B.3 Write the example as an input file 2
- B.4 Run the analysis 2
- B.5 Read the first sample result 3
- B.6 Read population bounds and calculation checks 4
- B.7 Add the published count to this analysis 4
- B.8 Read the complete updated report 5
- B.9 Use laboratory counts and verify a report 5
- B.10 Other tasks and where to run them 6



This guide follows one published example from the source table to the final report, first with the command line and then with the same analysis in Galaxy. It then shows laboratory reporting and its check by a recipient, and lists where every other task is run. Every command is in COMMANDS.txt in the folder examples/appendix of the source archive, and the documentation in the repository (docs/) covers table imports, count requests, calibration and saved results.

#### B.1 Install and start

The program runs in three ways that give the same results: as a Python package with a command line, as a container image, and as three Galaxy tools. Everything is calculated on the computer or server that runs it, and the worked example uses only published aggregate counts; no patient or animal record is needed.

Command line. Install Python 3.11, 3.12 or 3.13, download the MIC-50-90 2.0.0 source archive from the GitHub release and open PowerShell in its folder examples/appendix, which contains inputs and COMMANDS.txt. Then run:

```
py -3.12 -m venv .venv
.\.venv\Scripts\python -m pip install mic-50-90==2.0.0
$env:Path = "$PWD\.venv\Scripts;" + $env:Path
mic-50-90 --version
```

The version shown must be 2.0.0. On Linux or macOS, create the environment with python3 -m venv .venv, activate it with source .venv/bin/activate and install with python -m pip install mic-50-90==2.0.0. If the short command is not found, use python -m mic_50_90 instead. The container image ghcr.io/maciejkochanowski/mic-50-90:2.0.0 runs the same commands.

Galaxy. The tools MIC-50-90 distribution bounds, MIC-50-90 laboratory report and MIC-50-90 check a received report run on the public servers usegalaxy.org, usegalaxy.eu and usegalaxy.org.au; the administrator of another Galaxy server installs them from the repository suite_mic_50_90 (owner iuc) in the Galaxy Tool Shed. Each tool takes the same input files as the command line and returns the same report and tables as Galaxy datasets.

### B.2 Read the source and choose the question

Question. What proportion of these isolates belongs to the recorded MIC category 0.5 mg/L?

Brookshire et al., Table 1, reports ampicillin results for 67 canine staphylococci: 62 S. pseudintermedius and 5 S. schleiferi. The table uses μg/mL; this example uses the numerically equal mg/L (1 μg/mL = 1 mg/L).

Table B.1. Where each reported value comes from and where it goes.

| Where to read it | Value | Where it goes and why |
| --- | --- | --- |
| Ampicillin row, N | 67 | n: the denominator for every percentage |
| MIC50; MIC90 | ≤0.12; 0.5 | quantiles: positions within the ordered sample |
| MIC Range | ≤0.12 to >1 | minimum and maximum: the observed extremes |
| Test range | 0.12 to 1 | panel: the declared categories below |
| S and S BP columns | 59 at ≤0.25 | additional_counts: added in B.7 |
| Results, species counts | 62 and 5 | organism: identifies the mixed collection |

Analysis choices: declare the ordered categories ≤0.12, 0.25, 0.5, 1, >1 and use the ceiling rule, which places MIC50 and MIC90 at the 34th and 61st results. These are choices made for this analysis, because the paper does not state every internal panel concentration or how it rounds.

Source: Brookshire et al., Table 1 (doi:10.3389/fvets.2024.1512582). Appendix C.3–C.4 gives the biological reading and the alternative rank choice.

### B.3 Write the example as an input file

One analysis is one JSON file. The first stage is inputs/guide-ampicillin-before.json.

The four test concentrations in panel give the five categories ≤0.12, 0.25, 0.5, 1 and >1, because both censored ends are kept. Each quantile names its category and its rank rule; the ceiling rule gives ranks 34 and 61 for n = 67. The question asks for the share in one category, so it names 0.5 as both its first and last category and has no decision criterion. "iid": true and "alpha": 0.05 declare the sampling assumption and a 95% confidence level for the population result; without them the program reports the sample result only.

### B.4 Run the analysis

Command line. Run this command on one line from examples/appendix:

```
mic-50-90 distribution inputs/guide-ampicillin-before.json --population-method range-calibrated --population-time-limit 120 --population-tolerance-pp 0.01 --output-dir output/guide-before
```

The folder output/guide-before then holds five files: report.html to read, distribution.csv with the bounds for every category and cumulative boundary, decisions.csv with the answer to the question, results.json with all numerical results and their checks, and configuration.json with the input exactly as it was used. To run the analysis in a fresh solver process with a wall limit, append --solver-execution isolated --solver-timeout 300.

Galaxy. Upload inputs/guide-ampicillin-before.json as a dataset of type json and open MIC-50-90 distribution bounds. Keep Input format at One analysis in MIC-50-90 JSON and select the dataset. Under Population inference, choose Range-calibrated and 120 seconds, as on the command line. Run the tool. The outputs include the same files as above: report, bounds, answers, results (JSON) and reusable input.

#### B.5 Read the first sample result

The report starts with the collection name, n = 67, the unit and the selected category. It then gives the answer: 1–32 isolates in category 0.5 mg/L, or 1.49–47.76% of this collection.

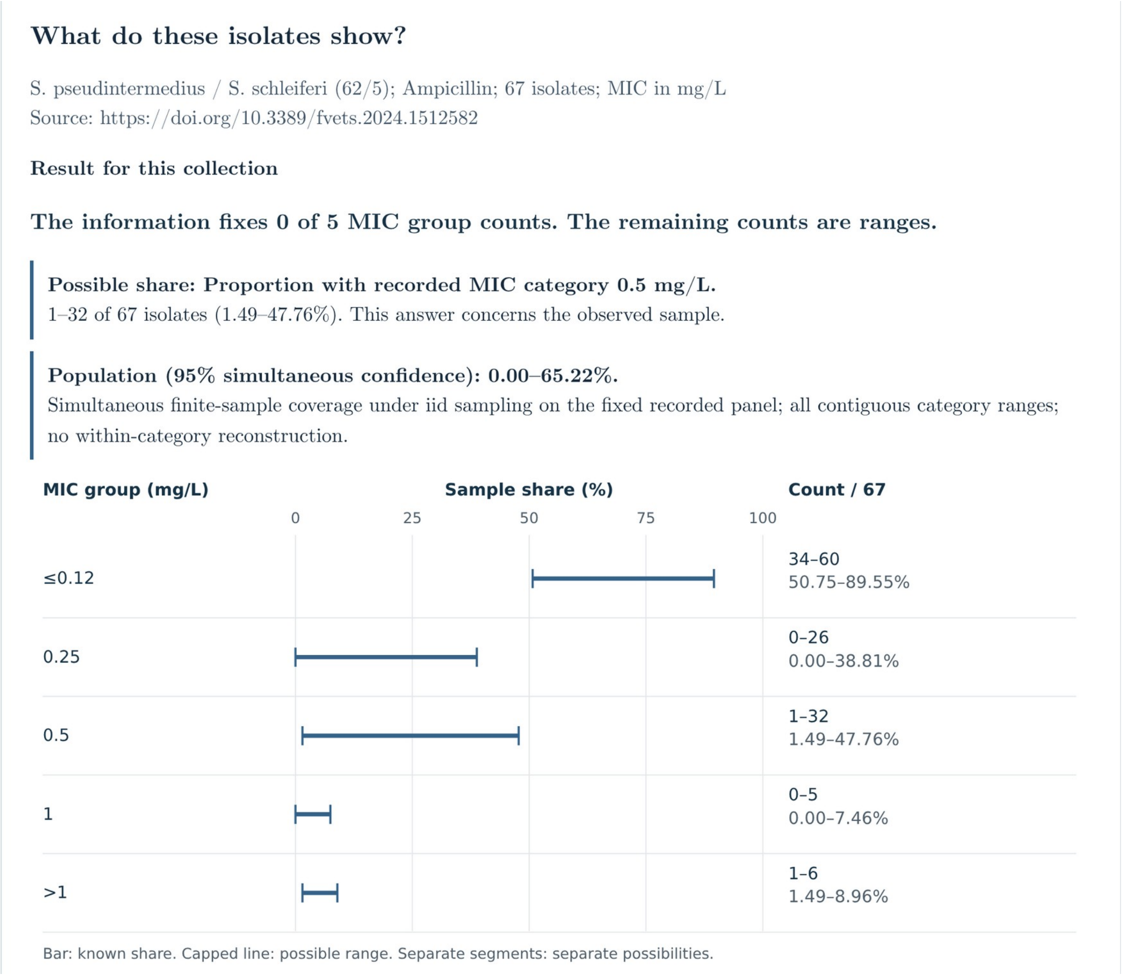


*Figure B.1. The first sample result. Each capped line runs from the smallest to the largest share compatible with the report; there is no estimated midpoint. The category labels keep the censored ends of the declared panel; the program calls a recorded category an MIC group.*

What the answer says so far: the summaries leave category 0.5 almost open, anywhere from one isolate to 32. The cumulative rows answer a breakpoint question in the same way: 34–60 isolates lie at or below 0.25 mg/L, the susceptibility breakpoint of the source, so 7–33 lie above it. The report names the next count to ask for, the total at or below 0.25 mg/L: of all single counts that could be requested, it narrows the answer to this question most in the worst case. The paper already gives that count, 59 at ≤0.25, and B.7 adds it.

### B.6 Read population bounds and calculation checks

The first population interval for category 0.5 is approximately 0.004–65.22%; the lower end shows as 0.00% at two decimals. The intervals for all analyzed ranges cover their population shares together, with at least the stated confidence, if the isolates were sampled independently from one distribution on the declared panel. Declaring "iid": true states what the calculation assumes; whether the collection represents a wider dog population is a question about the sampling, not about the program.

Expand “How this result was checked”. In both stages it states “The P6 condition was verified” and “Compatible tables actually evaluated: 2”, with a remaining endpoint gap far below the requested 0.01 percentage point. P6 is the condition of the endpoint theorem; when it holds, at most K tables (here $K = 5$ MIC categories) give the population bounds, and this run needed two. Appendix A.5 gives the argument. The full certificate is in results.json under cohorts and population. Calibration for a new study unit shows “Not requested”, because no calibration reference was given.

### B.7 Add the published count to this analysis

The updated input, inputs/guide-ampicillin-after.json, is the first input with one more entry:

```
"additional_counts": [
  {"threshold": 0.25, "relation": "<=", "count": 59, "n": 67, "unit": "mg/L",
   "source": "Table 1: 59 susceptible at the source-defined breakpoint
<=0.25; no intermediate isolate",
   "source_scale": "recorded"}
]
```

The count concerns the same 67 isolates and the recorded categories, at or below 0.25 mg/L. Run it with the same options and the first output:

```
mic-50-90 distribution inputs/guide-ampicillin-after.json --population-method
range-calibrated --population-time-limit 120 --population-tolerance-pp 0.01
--previous-output output/guide-before --output-dir output/guide-after
```

--previous-output carries the earlier information and its confirmed population bounds forward and adds a before/after comparison to the report. In Galaxy, upload the updated input and run MIC-50-90 distribution bounds again with the settings of B.4; for this example the answers are the same.

Table B.2. The same category before and after the count.

| Result for MIC 0.5 mg/L | Summaries and extremes | Also 59 at ≤0.25 |
| --- | --- | --- |
| Compatible sample count | 1–32 of 67 | 2–7 of 67 |
| Compatible sample share | 1.49–47.76% | 2.99–10.45% |
| 95% simultaneous population interval (independent sampling assumed) | 0.004–65.22% | 0.109–25.00% |

Expect 2–7 of 67 isolates. The same count settles the breakpoint question exactly: 8 of 67 isolates (11.94%) lie above 0.25 mg/L. Keep configuration.json and results.json from both stages. A change to the denominator, to a count entered earlier or to the inference method needs a separate analysis.

### B.8 Read the complete updated report

Open output/guide-after/report.html, or the report dataset in Galaxy. Its printed version includes the expanded details.

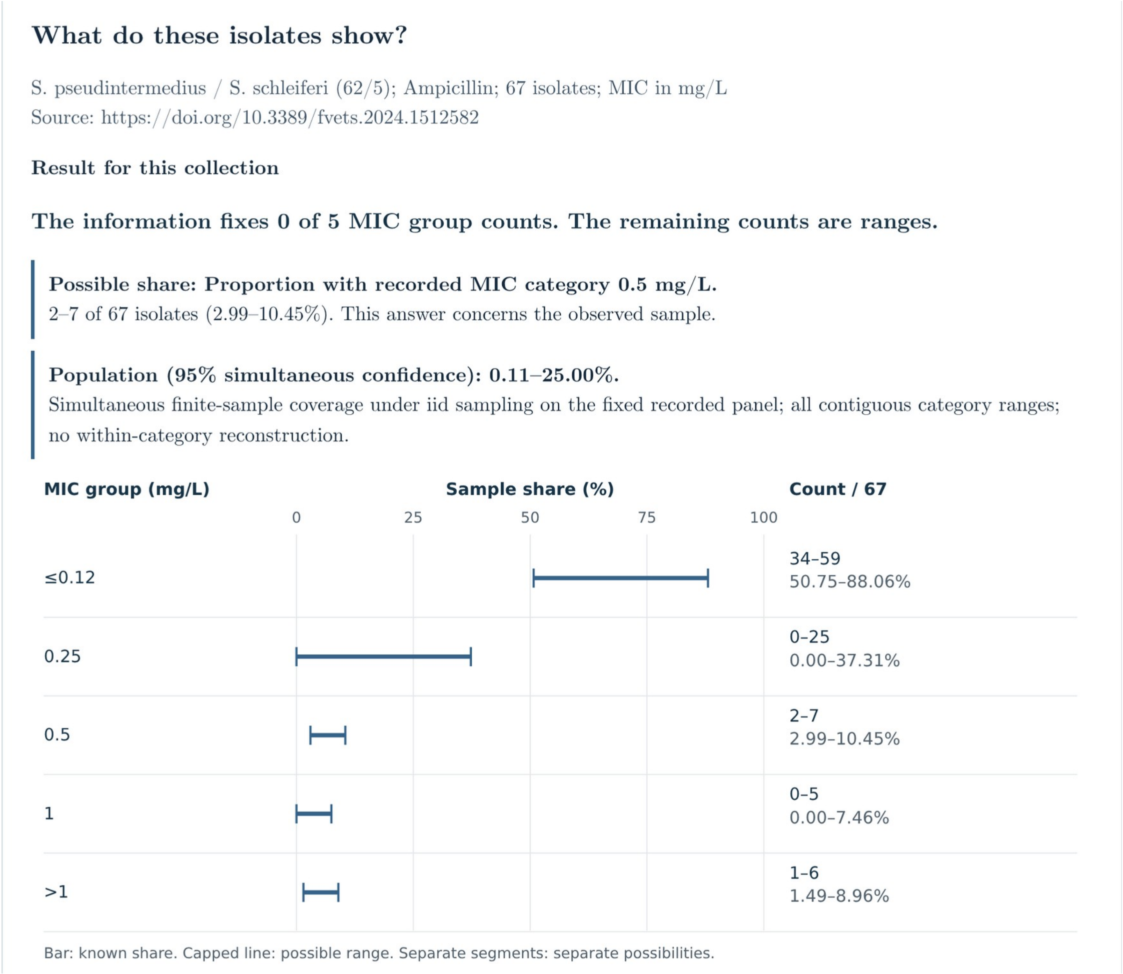


*Figure B.2. The updated result on the same categories and scale. Category 0.5 is now 2–7 isolates.*

### B.9 Use laboratory counts and verify a report

A laboratory that holds the full counts can choose which counts to publish so that readers can check its conclusions. The supplied example has 276 canine E. coli isolates tested against amikacin, with four questions: is the share above 4, 8, 16 and 32 mg/L below 5%? Every recorded category is listed, zeros included, and the counts add up to n.

```
mic-50-90 reporting-audit inputs/laboratory/counts.csv --panels
inputs/laboratory/panels.csv --targets inputs/laboratory/targets.csv --
reporting-plan --output-dir output/amikacin
```

In Galaxy, the tool MIC-50-90 laboratory report takes the same three tables. The report shows what the summaries alone leave open and the cheapest sufficient report, the counts that settle every question at the lowest declared cost. Here one count settles all four: eight results above 4 mg/L. reporting_counts.csv lists the counts to publish and reporting_certificates.json is the certificate for the readers.

A recipient checks the certificate without the full table:

```
mic-50-90 verify-report output/amikacin/reporting_certificates.json --output-dir output/amikacin-check
```

In Galaxy, use MIC-50-90 check a received report on the certificate dataset. The check writes a report, an answer table and a short text summary. The script examples/received_report/verify.py prints the same check as text:

```
python ../received_report/verify.py output/amikacin/reporting_certificates.json
```

The check tells the recipient whether the information received is enough for the declared sample answers, without the full table of counts. Appendix C.8 explains the reporting example.

#### B.10 Other tasks and where to run them

Table B.3. Where to run each task and what to read.

| Task | Command line | Galaxy tool | Result to read |
| --- | --- | --- | --- |
| Distribution or threshold question | distribution or batch | MIC-50-90 distribution bounds | report, distribution and answer tables |
| Same-sample count update | distribution --previous-output | Run again with the updated input | Before/after sample ranges; retained population bounds |
| Precision and count requests | distribution, batch | Sample precision in MIC-50-90 distribution bounds | Grouping, next count, cost and completion status |
| Laboratory reporting | reporting-audit --reporting-plan | MIC-50-90 laboratory report | Reporting comparison and certificate |
| Recipient check | verify-report; received_report/verify.py | MIC-50-90 check a received report | Check report or text summary |
| Apply a prepared calibration | batch --calibrations | – | Calibrated result and named study unit |
| Prepare, plan or assess calibration | calibration-prepare, calibration-plan, calibration-audit, calibrate-wasserstein | – | Preparation, unit plan or evaluation records |
| Likelihood, Bayesian and reference sensitivity | analyse, with inputs/advanced/ | – | JSON and optional --html report |

Copy the matching command from COMMANDS.txt. The command reference (docs/CLI_REFERENCE.md in the repository) lists every option. The Python interface offers the same analyses (docs/PYTHON_INTERFACE.md). The main ampicillin example needs no calibration file and no model fit.
