## Supplementary Appendix C. Worked examples for "MIC-50-90: A Python package for bounding MIC distributions from incomplete susceptibility reports"

#### Worked examples. MIC-50-90 2.0.0, from published MIC summaries to an interpretable result

#### Contents


C.1 How the examples are organized ... 1
C.2 Equal MIC50 and MIC90 can describe different collections ... 1
C.3 Bounds for a category the paper did not report ... 2
C.4 From the sample to the population ... 3
C.5 A threshold inside a measurement interval ... 4
C.6 How detailed the reported distribution can be ... 5
C.7 Which count to request ... 6
C.8 One count that settles four questions ... 7
C.9 Calibration for a new study unit ... 7
C.10 What a model adds inside the bounds ... 8
C.11 Reuse of archival aggregate data ... 8
C.12 Public surveillance data from three countries ... 9
Sources ... 10


#### C.1 How the examples are organized

Each example follows the path of a laboratory reader: identify the collection, collect what the source reports, read the resulting bounds and decide which further information matters.

#### C.2 Equal MIC50 and MIC90 can describe different collections

When several years report the same penicillin MIC50 and MIC90, do they also have the same share of isolates between 0.06 and 2 mg/L? De Miguel et al. (2023) report 7133 invasive *S. pneumoniae* isolates collected in Madrid during 2007–2021. Each annual row gives the sample size and the counts above 0.06 and above 2 mg/L. Three of the rows, 2016, 2018 and 2021, share MIC50 = 0.023 and MIC90 = 0.5 mg/L (Figure C.1).

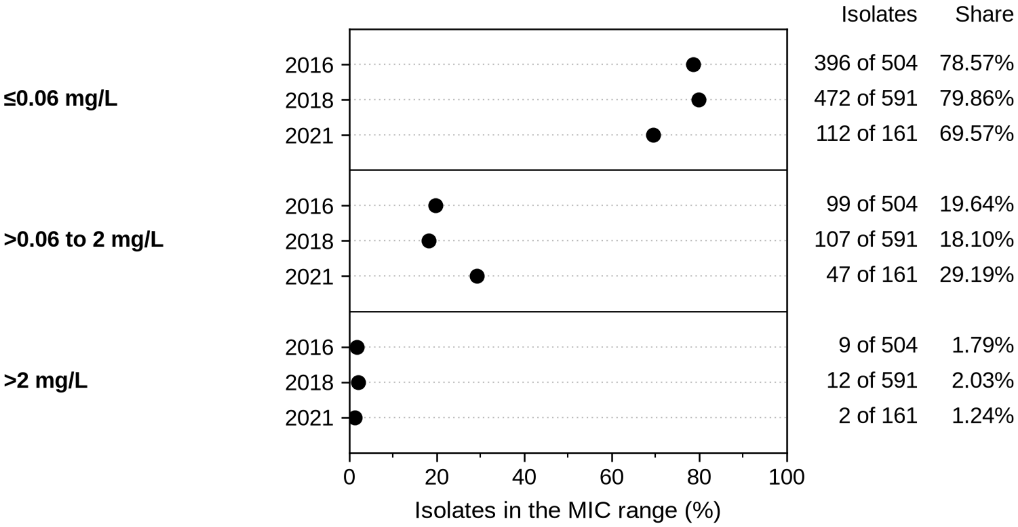


*Figure C.1. Penicillin, invasive S. pneumoniae, Madrid. Share of isolates in each concentration range in the three years with the same MIC50 (0.023 mg/L) and MIC90 (0.5 mg/L). Each point is the share of that year's isolates in the range; the columns at the right give the counts and the shares.*

Table C.1. The three collections with matching quantiles.

| Collection | Reference arithmetic for >0.06 to 2 mg/L | Program result |
| --- | --- | --- |
| 2016 | (108−9)/504 | 99/504 = 19.64% |
| 2018 | (119−12)/591 | 107/591 = 18.10% |
| 2021 | (49−2)/161 | 47/161 = 29.19% |

Files: inputs/penicillin-annual/2018.json and the annual commands in COMMANDS.txt. Source: de Miguel et al. (2023), Table 1.

#### C.3 Bounds for a category the paper did not report

The paper reports no count for ampicillin category 0.5 mg/L, so how many of the 67 canine staphylococci can be in it? The collection comprises 62 *S. pseudintermedius* and five *S. schleiferi*. The source gives MIC50 ≤0.12, MIC90 0.5, a maximum >1 and 59 results ≤0.25 mg/L. The analysis uses the categories ≤0.12, 0.25, 0.5, 1 and >1 and the ceiling rule, which places MIC50 at rank 34 and MIC90 at rank 61 (Figure C.2).

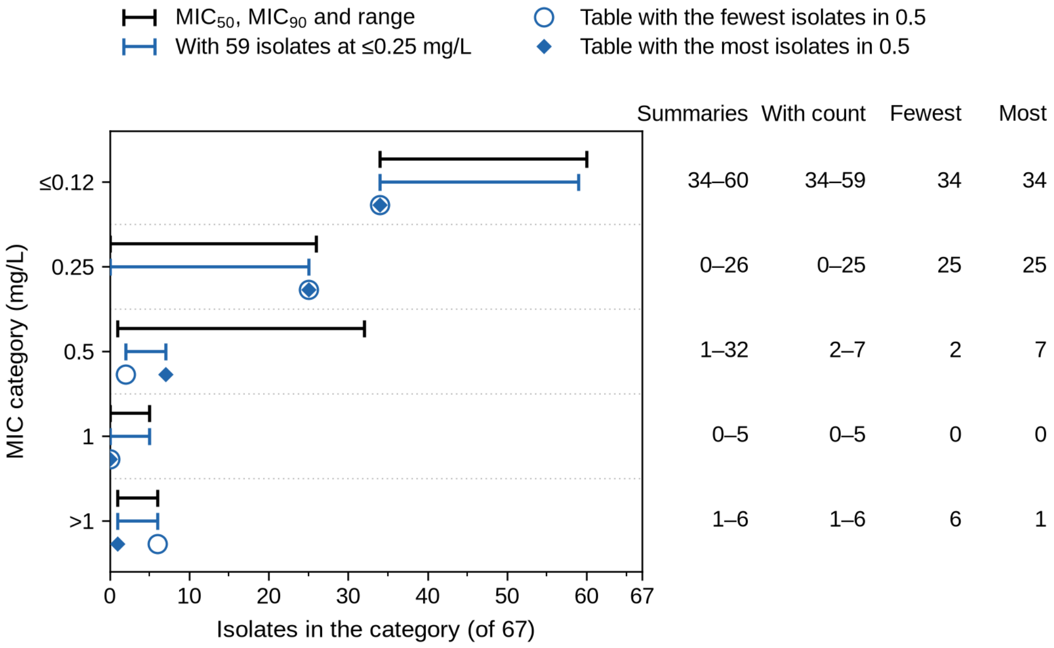


*Figure C.2. Ampicillin, 67 canine staphylococci. Possible number of isolates in each MIC category from MIC50, MIC90 and the observed range (black) and with the published 59 of 67 at ≤0.25 mg/L added (blue). The count narrows category 0.5 from 1–32 to 2–7. Open circles and filled diamonds mark the two compatible tables with the fewest and the most isolates in 0.5; both have 34 in ≤0.12, 25 in 0.25 and none in 1, and the other eight results lie in 0.5 or above 1. These are tables the report allows, not reconstructed observations.*

Table C.2. Compatible ampicillin counts.

| Information | Reference reasoning | MIC-50-90 |
| --- | --- | --- |
| Quantiles and observed extremes | Category 0.5 must occur, and up to 32 of the remaining ordered results can lie there | 1–32 |
| Also 59 at or below 0.25 | Rank 61 requires at least two more, and one of the remaining eight exceeds 1 | 2–7 |
| Alternative MIC90 rank 60 | Only one more is required after the first 59 | 1–7 |

The count of 59 is the paper's number of susceptible isolates at the breakpoint of 0.25 mg/L. From the quantiles alone, between 7 and 33 isolates (10.4–49.3%) lie above that breakpoint; with the count, exactly 8 (11.94%). With ranks 34 and 61, category 0.5 holds 2.99–10.45% of this mixed-species collection.

Files: inputs/ampicillin-67-with-count-category.json. Source: Brookshire et al. (2025), Table 1.

#### C.4 From the sample to the population

If the 67 isolates are a sample from a larger population, which population shares in category 0.5 does the report still allow? The population answer assumes that the isolates were sampled independently from one distribution with the collection's species mix. The analysis uses 95% simultaneous range-calibrated confidence, which covers all requested ranges together under that model and gave narrower mean intervals for single categories in the development comparison (Appendix D.3). For category 0.5 here, it is narrower than Bonferroni only after the count (Table C.3).

Table C.3. Category 0.5: sample counts and 95% population intervals.

| Information used | Sample count in 0.5 | Population interval for its share |
| --- | --- | --- |
| Summaries and extremes | 1–32 of 67 | Approximately 0.004–65.22% |
| Also 59 results ≤0.25 | 2–7 of 67 | Approximately 0.109–25.00% |

For the share above the breakpoint of 0.25 mg/L, the default Bonferroni construction gives 3.27–64.86% from the summaries and 4.13–25.15% with the count (the same input files, run with the default method). The population interval also carries sampling uncertainty, which is why it is wider than the sample interval here. The few tables selected under the P6 condition give the same bounds as all 7938 and 546 compatible tables in a fraction of the time (Figure C.3; Appendix D.4).

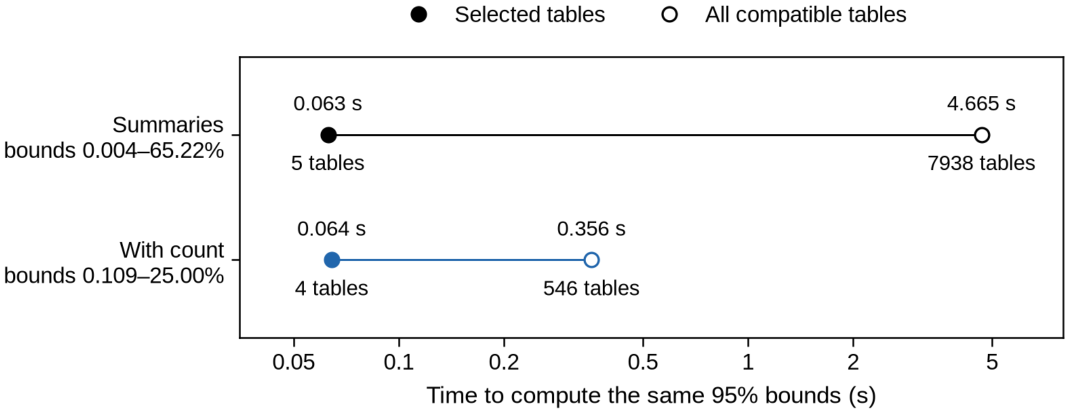


*Figure C.3. Time to compute the same range-calibrated 95% bounds for category 0.5 from all compatible tables (open circles) and from the few selected tables the program uses (filled circles), before (black) and after (blue) the added count. Both ways give identical bounds. Median of five runs of MIC-50-90 2.0.0 on one node of the Helios cluster; seconds on a log scale. Adding information changes the interval itself, not only the cost.*

### C.5 A threshold inside a measurement interval

After the isolates were tested, the susceptibility breakpoint for chloramphenicol was lowered from 8 to 2 mg/L, below the lowest tested concentration of 4 mg/L. What share of the results can be above the new breakpoint? For the same 67 isolates, the observed maximum is 8 mg/L. The source prints 49% and 51%, and under the stated nearest-integer rounding rule these are 33 and 34 results (Figure C.4).

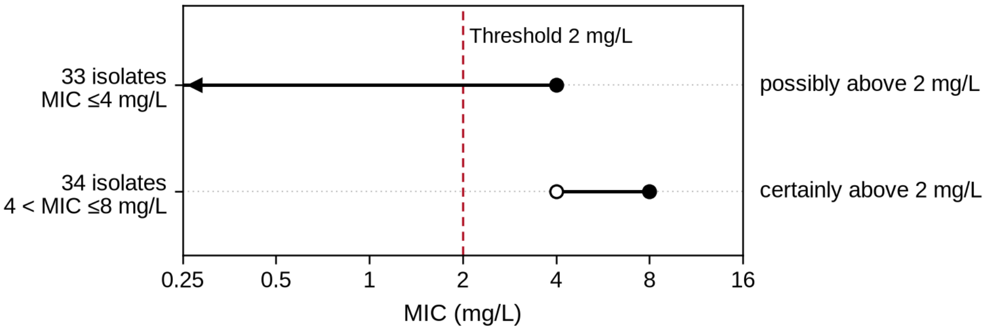


*Figure C.4. Chloramphenicol, 67 canine staphylococci. The two recorded measurement intervals against the source threshold of 2 mg/L (dashed line). The 34 isolates in (4,8] are certainly above 2 mg/L; the 33 recorded as ≤4 can lie on either side, so 34–67 isolates (50.75–100%) are above 2 mg/L. The arrow means no lower limit, an open circle an excluded end and a filled circle an included end.*

The report establishes that at least 34 isolates exceed the new breakpoint, which agrees with the paper's own statement of at least 51%. No recounting of the two recorded categories can place the other 33 relative to 2 mg/L. That needs a finer original reading or a new measurement around the threshold, and the report says so.

Files: inputs/chloramphenicol-67-censored.json, with target_scale=interval. Source: Brookshire et al. (2025), Tables 1–2 and the discussion of chloramphenicol.

#### C.6 How detailed the reported distribution can be

Into how many concentration ranges can the 2018 pneumococcal row be split so that every range's population interval is no wider than ten percentage points? The 2018 row contains 591 isolates and reports 119 above 0.06 mg/L and twelve above 2 mg/L. Two inputs are compared, the first count alone and both counts. The 95% analysis assumes independent observations from one source distribution (Figure C.5).

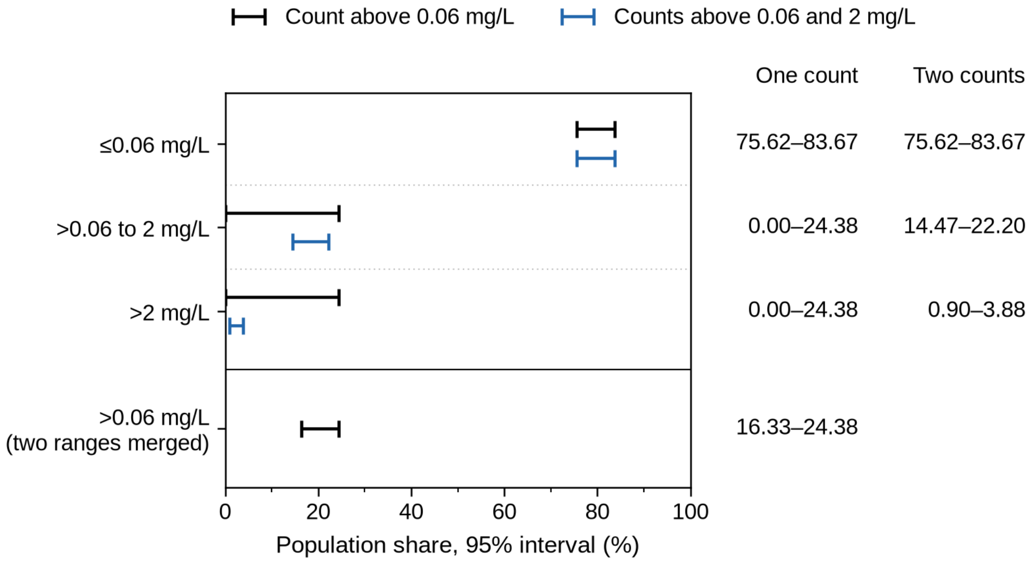


*Figure C.5. Penicillin, 2018 pneumococcal row (591 isolates). 95% simultaneous population intervals for each concentration range with the count above 0.06 mg/L only (black) and with the counts above 0.06 and 2 mg/L (blue); the columns give the interval ends in percent. With both counts every range is narrower than the 10-point target. With one count, both ranges ≤0.06 and >0.06 mg/L meet the target, so the confirmed partition has two ranges.*

Table C.4. Precision before and after a count.

| Range, mg/L | One count: population % | Both counts: population % |
| --- | --- | --- |
| ≤0.06 | 75.62–83.67 | 75.62–83.67 |
| >0.06 to 2 | 0–24.38 | 14.47–22.20 |
| >2 | 0–24.38 | 0.90–3.88 |

With the first count only, the largest partition the program can confirm has two ranges. With both counts it has three, all narrower than ten percentage points, so the middle range and the upper tail can be described separately at the chosen precision.

Files: inputs/penicillin-2018-precision-before.json and -after.json; the command is in COMMANDS.txt. The input row and the precision target were chosen before this calculation. Source: de Miguel et al. (2023), 2018 row.

#### C.7 Which count to request

A researcher may ask the data holder for further counts, but which ones, if any? For the ampicillin question of C.3, the result view answers this directly: of all single cumulative counts that could be requested, the number at or below 0.25 mg/L narrows the answer most in the worst case, and it is the count the authors printed.

The real-data check uses the first cohort of the CDC/NARMS laboratory selection, 266 observations (inputs/acquisition-laboratory). Its summaries already answer the supplied illustrative 5% questions, so the correct request is no additional count, and that is what the program returns.

A small controlled example shows a request that does help. Ten observations have ceiling-rank MIC50 = 1 and MIC90 = 2 mg/L, and three questions ask whether the sample shares above 2, 4 and 8 mg/L are each below an illustrative 5% criterion (Table C.5).

Table C.5. Information requests.

| Request setting | Confirmed plan | Worst-case cost |
| --- | --- | --- |
| One cost unit per count; no round cost | Ask above 4 first, then use the answer; at most two counts | 2 |
| Same counts; two units per request round | Request all three counts together | 5 |

Files: inputs/acquisition-teaching holds the summaries, panels, questions and completed.csv, and inputs/acquisition-laboratory the real cohort. COMMANDS.txt has the successive, grouped, completed-count and real-cohort commands, and the reports keep their shared denominator.

#### C.8 One count that settles four questions

A laboratory wants its readers to be able to check four share criteria. What is the least it has to publish? The animal-pathogen dataset contains 276 canine *E. coli* observations for amikacin. Summaries generated from the complete recorded counts allow 0–27 observations above each of 4, 8, 16 and 32 mg/L, and each question uses an illustrative 5% criterion for the corresponding sample share.

Every result above 8, 16 or 32 mg/L is also above 4 mg/L, so each share is at most 8/276 = 2.90%, below 5%. The laboratory therefore publishes this one count, and the recipient checks all four answers from the disclosed report alone.

Files: the reporting-audit command and recipient check of Appendix B.9. Source: FDA animal-pathogen susceptibility data. The complete counts of all sixty cohorts are in evaluation/data/reporting_cohorts.json of the repository.

#### C.9 Calibration for a new study unit

Under a stated protocol in which study units are exchangeable, what bounds can be calibrated for a new surveillance unit? In the supplied FSIS example, a unit is an ownership-linked group of establishments in poultry surveillance, and one unit can contain several antimicrobial cohorts.

A rule fixed in advance selects the first test unit of the primary split in text order: plant group 11215. This unit contributes fourteen antimicrobial cohorts with five observations each and 92 evaluated shares above a threshold. All 92 lie inside the trained-scaling bounds; their mean width is 5.9822 percentage points, 0.5395 less than without calibration.

Files: inputs/fsis-calibration and COMMANDS.txt. Source and protocol: FSIS raw-poultry sampling data and Technical Archive T5; Appendix D.8 reports the evaluation.

### C.10 What a model adds inside the bounds

How does a chosen model or reference change the description of the same ampicillin summaries? These analyses use the same $n = 67$, panel, quantiles and extremes, before the count of 59 is added. Each result is tied to a named model or reference, and the figures describe the share above 0.25 mg/L (Table C.6).

Table C.6. Model-based outputs.

| Analysis | Result | Meaning |
| --- | --- | --- |
| Maximum entropy | 29.10% | Selected distribution in the continuous count relaxation |
| Kullback–Leibler projection to a uniform reference | 29.10% | Selected distribution, dependent on the reference |
| Transport distance, radius 1 | 34.65–49.25% | Shares allowed by that reference and distance assumption |
| Same reference, radius 0.25 | Empty feasible set | The reference restriction conflicts with the entered report |
| Multinomial report likelihood | Fitted tail 28.21% | Numerical maximum of the stated reporting-event likelihood |
| Profile likelihood | 6.448–56.400% | 95% sensitivity calculation with the Wilks cutoff |
| Dirichlet prior, five unit parameters | Posterior mean 25.62%; interval 9.89–47.95% | Posterior result under the model and prior |

The Bayesian example uses 100,000 draws, seed 20261006 and an effective sample size of about 2168 for this tail, with a Monte Carlo standard error of the posterior mean of 0.197 percentage point. The bounds of 7–33 isolates contain both the best guesses of the models and the paper's own count of 8 of 67 (11.94%) above 0.25 mg/L.

### C.11 Reuse of archival aggregate data

Can a count already present in a published report settle a question about the sample while the full distribution remains unidentified? Two historical articles supply the examples below, Lee et al. (2007) and Watanabe et al. (2014). Neither article states the quantile estimator it used, so the program inputs use the verified ranges and counts without imposing exact ranks for MIC50 and MIC90. Case 1 is *C. albicans* and fluconazole ($n = 70$) and Case 3 *C. parapsilosis* and fluconazole ($n = 32$), both from Lee et al.; Case 2, from Watanabe et al., shows what a source has to state; and a masking control starts from a complete NORM/NORM-VET table. All questions concern the observed collection on the reported scale. In Case 3, Q1 asks whether at least 5% of the results exceed 8 mg/L and Q2 whether at least 20% lie in (1, 8] mg/L.

The reported quantiles still leave room for opposite answers. Four tables on the support points 0.25, 1, 2 and 32 mg/L, with counts $A = (1, 16, 14, 1)$, $B = (1, 16, 13, 2)$, $C = (2, 15, 13, 2)$ and $D = (1, 26, 3, 2)$, all reproduce the range 0.25–32 and MIC50 = 1 and MIC90 = 2 under each of the nine Hyndman–Fan quantile definitions. A and B give opposite answers to Q1, $1/32 = 3.125\%$ against $2/32 = 6.25\%$. B and D both respect the additional count of two but give opposite answers to Q2, $13/32 = 40.625\%$ against $3/32 = 9.375\%$. The additional count therefore answers Q1, while Q2 remains open (Figure C.6).

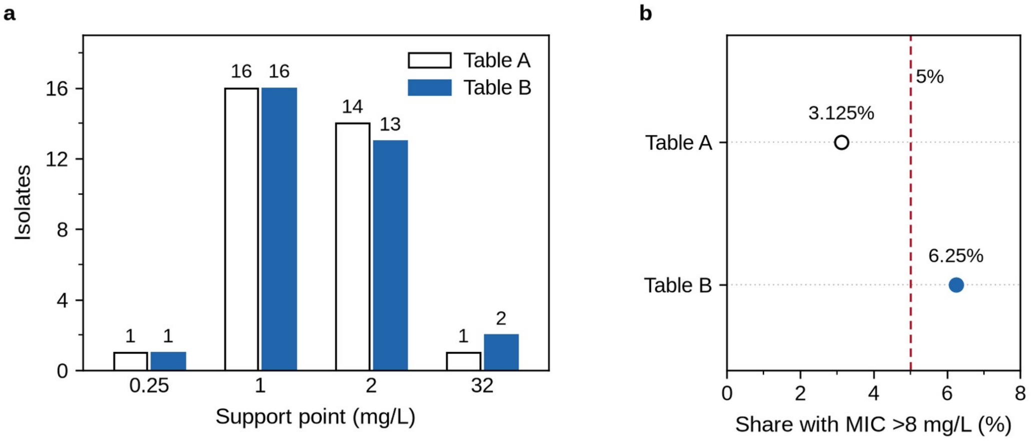


*Figure C.6. Tables that fit one historical MIC summary yet answer a question differently (Lee et al. 2007, C. parapsilosis and fluconazole, n = 32). Tables A and B, with counts (1, 16, 14, 1) and (1, 16, 13, 2) on the support points 0.25, 1, 2 and 32 mg/L, both have minimum 0.25, maximum 32, MIC50 = 1 and MIC90 = 2 under all nine Hyndman–Fan quantile definitions. For Q1, whether at least 5% have MIC >8 mg/L, A gives 3.125% (no) and B 6.25% (yes); the published count of two isolates above 8 mg/L excludes A and keeps B. Table D, omitted from the figure, shows that Q2 stays open. The support points are mathematical examples.*

Eight calls of version 2.0.0 gave 92 category, cumulative-count and question bounds and 16 question answers. An exhaustive enumeration of integer cumulative counts, which does not use the program, reproduced all 108, and the program reproduced all 16 question results. Cases 1 and 3 were run with the verified ranges and counts, and Case 2 documents what a source has to state. Inputs, results and checks are supplied in the reproduction package (supporting_analysis/archival_cases). These checks establish the stated computations.

### C.12 Public surveillance data from three countries

What do MIC50 and MIC90, a few selected counts and complete counts establish about the observed distributions in public surveillance data? The application uses the public 2024 antimicrobial resistance records for Germany, Poland and Sweden deposited in the EFSA collection on Zenodo (see Sources). The files and their source records are kept with their original checksums.

Thirty-five candidate blocks had all three countries with identical organism, host, antimicrobial and lower and upper panel limits. Thirteen blocks were chosen by the ascending SHA-256 digest of this five-part key, before any reporting objective was evaluated. The resulting 39 distributions came from nine source collections and 1583 distinct isolates, 663 from Germany, 543 from Poland and 377 from Sweden. Because the isolates were tested against several antimicrobials, there are 6992 isolate–drug results.

Each distribution was analyzed at three levels of information: MIC50 and MIC90 with the panel and denominator, the same plus its counts from the 113-count report, and the same plus all cumulative counts. The 113 counts are spread over the 39 distributions, not given for each of them, and the complete input has 294 counts in total. The 113 counts come from the report-selection experiment of Appendix D.10, where they keep every population classification within a two-point tolerance.

For each distribution, the widest range bound was calculated as 100 times the difference between its upper and lower count bound divided by its sample size, and the median of these 39 maxima weights each distribution equally. Table C.7 gives the result at each level of information.

Table C.7. Precision of the sample bounds from the installed program. Counts are cumulative counts supplied at each level across all 39 distributions. Each distribution contributes one maximum to the median, and the largest width is taken across all 1638 ranges that do not span the whole panel. Ranges spanning the whole panel are included in the correctness checks but not in the width summaries.

| Information supplied | Counts | Distributions identified | Median widest bound (pp) | Largest width (pp) |
| --- | --- | --- | --- | --- |
| Summaries | 0 | 0/39 | 9.827 | 89.388 |
| Summaries plus selected counts | 113 | 16/39 | 0.578 | 7.347 |
| All cumulative counts | 294 | 39/39 | 0.000 | 0.000 |

### Sources


Brookshire WC, Ballard LD, Langston VC, Park JY, Seo KS. Staphylococcal skin infection isolates from dogs without recent antibiotic exposure are 100% susceptible to clindamycin. Front Vet Sci 2025;11:1512582. https://doi.org/10.3389/fvets.2024.1512582.

Federal Institute for Risk Assessment. 2024 antimicrobial resistance monitoring results complementing the European Union Summary Report on Antimicrobial Resistance in zoonotic and indicator bacteria from humans, animals and food in 2023/2024 – Germany. Version v1 [dataset]. Zenodo; 2026. https://doi.org/10.5281/zenodo.18021075.

Lee et al. Species Distribution and Susceptibility to Azole Antifungals of Candida Bloodstream Isolates from Eight University Hospitals in Korea. Yonsei Med J 2007;48:779–786. https://doi.org/10.3349/ymj.2007.48.5.779. Original article XML and Table 2 image; category definitions and exact counts are in the article text.

de Miguel S, Pérez-Abeledo M, Ramos B, García L, Arce A, Martínez-Arce R, et al. Evolution of Antimicrobial Susceptibility to Penicillin in Invasive Strains of Streptococcus pneumoniae during 2007–2021 in Madrid, Spain. Antibiotics 2023;12:289. https://doi.org/10.3390/antibiotics12020289.

National Veterinary Institute, Swedish Zoonosis Centre. 2024 antimicrobial resistance monitoring results complementing the European Union Summary Report on Antimicrobial Resistance in zoonotic and indicator bacteria from humans, animals and food in 2023/2024 – Sweden. Version v1 [dataset]. Zenodo; 2026. https://doi.org/10.5281/zenodo.18021987.

National Veterinary Research Institute. 2024 antimicrobial resistance monitoring results complementing the European Union Summary Report on Antimicrobial Resistance in zoonotic and indicator bacteria from humans, animals and food in 2023/2024 – Poland. Version v1 [dataset]. Zenodo; 2026. https://doi.org/10.5281/zenodo.18014424.

NORM/NORM-VET. Usage of Antimicrobial Agents and Occurrence of Antimicrobial Resistance in Norway 2024. Tromsø / Ås / Oslo; 2025. Table 7, p. 52 (PDF p. 53). https://www.fhi.no/contentassets/00f0b4a7a3d242c89b931c3badefdaf3/norm-norm-vet-2024-komplett.pdf.

U.S. Department of Agriculture, Food Safety and Inspection Service. Raw Poultry Sampling: fiscal-year 2020–2022 data and data dictionary [dataset]. https://www.fsis.usda.gov/news-events/publications/raw-poultry-sampling.

U.S. Food and Drug Administration. 2017–2024 Animal Pathogen AMR Data [dataset]. 2026. https://www.fda.gov/animal-veterinary/national-antimicrobial-resistance-monitoring-system/2017-2024-animal-pathogen-amr-data.

Watanabe et al. In Vitro Susceptibility of Malassezia pachydermatis Isolates from Canine Skin with Atopic Dermatitis to Ketoconazole and Itraconazole in East Asia. J Vet Med Sci 2014;76:579–581. https://doi.org/10.1292/jvms.13-0433. Original PDF, Table 1 on p. 580; isolate and dog counts on p. 579.
