## Supplementary Appendix D. Evaluation for "MIC-50-90: A Python package for bounding MIC distributions from incomplete susceptibility reports"

#### Evaluation. MIC-50-90 2.0.0

#### Contents


Results at a glance ... 1
D.1 Correctness of the calculations ... 2
D.2 The installed package on public surveillance data ... 3
D.3 Population bounds on twenty development cohorts ... 3
D.4 What the statistics and the algorithm each contribute ... 6
D.5 Confirmation on 610 cohorts and synthetic populations ... 7
D.6 How the default construction was chosen ... 8
D.7 Bounds without a model ... 9
D.8 Calibration for new study units ... 9
D.9 Sufficient reporting in 180 tasks ... 11
D.10 A report for a surveillance comparison: cost and precision ... 12
D.11 The count to request ... 12
D.12 Reproducing the evaluation ... 13
Sources ... 14


This appendix reports how each function of MIC-50-90 was evaluated. Every evaluation that calls the program was computed with version 2.0.0 on the Helios cluster (Cyfronet, Kraków). The protocols, inputs, scripts and result tables are in the evaluation folder of the repository, the jobs that ran them are in the reproduction package, and every check is listed in Supplementary Table S1.

#### Results at a glance

Table D.1 collects the main results and where each is explained.

Table D.1. Main results.

| What was shown | Result | Section |
| --- | --- | --- |
| Agreement with independent calculations | All 17,658 sample intervals and all 10,062 bounds on public surveillance data | D.1, D.2 |
| The count to request | 601 collections, 3570 open categories: the named count narrowed the range by a median of 84.2%, fixed it exactly in 37.9% of cases and was the best single count in 86.2% | D.11 |
| Counts selected for stated questions | 180 tasks: 115 instead of 405 counts kept all 1809 answers, each checked by the recipient | D.9 |
| A report for a surveillance comparison | 113 of 294 counts kept all 294 country comparisons within two percentage points | D.10 |
| Simultaneous coverage | Development, 20 cohorts: 99,845 and 99,828 of 100,000 simulated reports covered; confirmation, 610 cohorts and 1740 synthetic populations: at least 96.9% in every configuration | D.3, D.5 |

| What was shown | Result | Section |
| --- | --- | --- |
| Exact bounds from few tables | Of 7938 and 546 compatible tables, at most five give every bound: 0.063 instead of 4.665 s | D.4 |
| Speed on real cohorts | 0.1-point target met in 20 of 20 development and 610 of 610 confirmation cohorts; medians 0.04 to 0.21 s (Bonferroni, range-calibrated) | D.3, D.5 |
| How the default was chosen | 120,000 simulated cohorts with independent sampling: no alternative narrowed the intervals by the preset 5% | D.6 |
| Bounds without a model | 18,000 cohorts from six populations: all tails inside the bounds in at least 99.61% of cohorts for every population | D.7 |
| Calibration for a new study unit | FSIS poultry, 95%: 27 and 30 of 30 test groups; states in a later year: 103 and 101 of 109 (uniform, trained reference) | D.8 |
| Bounds and best guesses | Above 0.25 mg/L: maximum entropy 29.10%, likelihood 28.21%, printed count 11.94%; the bounds, 7–33 of 67, contain all three | C.10 |
| How the software was checked | Lean check of the algebraic core of the endpoint theorem (29 declarations); 1607 tests of version 2.0.0 and 10 tests of its Galaxy tools; mutation checks detected 1294 of 1327 changes in thirteen critical functions | D.1 |

### D.1 Correctness of the calculations

Proofs, independent calculations, tests and installation checks answer different questions, and each has its own scope (Table D.2).

Table D.2. Evidence supporting the implementation.

| Check | Scope | Result |
| --- | --- | --- |
| Written proofs | Count bounds, coverage, bounds reached by few tables, interval projection and reporting conditions | P4–P7 and P12, with stated assumptions |
| Lean 4 | Algebra of the count tables and probability examples, including the increment conditions | 29 checked declarations |
| Independent numerical calculations | Enumeration of small tables, interval ends and reference algorithms | Agreement on every checked case |
| Property-based and metamorphic tests | Count boundaries, category intervals, invariances and true updates | Part of the recorded Python suite |
| Mutation testing | Deliberate changes in thirteen critical functions (count bounds, population constructions, certificates, updates, reporting, calibration) | 1294 of 1327 changes detected; the other 33 shown to be equivalent |
| Test suite of version 2.0.0 | Installed wheel on Linux with Python 3.11.5, NumPy 2.3.5 and SciPy 1.17.0 | 1607 of 1607 tests passed; 90.74% of statements and 81.81% of branches covered |
| Galaxy tools | The three tools of version 2.0.0 on a | 10 of 10 tool tests passed |

| Check | Scope | Result |
| --- | --- | --- |
| | Galaxy 25.0 server | |
| Static checks | Ruff 0.17.3 (pyflakes and bugbear rules) and mypy 2.4.1 on the package | No findings |

The sample bounds were also compared with an independent probability-box implementation (Gray et al. 2022). It agreed on all 8800 feasibility decisions and all 17,658 sample intervals (Technical Archive T7.1).

### D.2 The installed package on public surveillance data

The installed 2.0.0 package was tested on the frozen public EFSA inputs of Appendix C.12 through its supported inputs, its update interface and its command line.

A separate reference calculation computes the bounds by integer Floyd–Warshall closure of the cumulative-count conditions. It works directly from the frozen source conditions and supplied counts and does not use the package's optimizer. Across 117 successful program calls, all 5031 range intervals and all 10,062 lower and upper bounds agreed.

### D.3 Population bounds on twenty development cohorts

Twenty drug cohorts, ten from FDA animal-pathogen records and ten from NORM human data, received the same shortened inputs: MIC50, MIC90 and one count. Each construction was given 280 ranges and 840 questions, with 120 seconds per calculation and a requested numerical tolerance of 0.1 percentage point (Table D.3).

Table D.3. Population comparison on 20 cohorts. Mean width in percentage points (pp) for cumulative ranges, single internal categories and internal ranges of several categories; resolved: questions of 840 answered on one side of their criterion; at target: cohorts that met the 0.1 pp target. The share criteria of 5%, 10% and 20% are illustrative.

| Construction | Cumulative | Single | Internal | Resolved | At target | Median s |
| --- | --- | --- | --- | --- | --- | --- |
| Bonferroni | 28.617 | 29.730 | 42.047 | 440 | 20 | 0.214 |
| Joint-exact | 28.481 | 29.466 | 41.916 | 440 | 0 | 115.627 |
| Range-calibrated | 29.731 | 26.073 | 40.463 | 454 | 20 | 0.108 |
| Range-hunter | 29.739 | 25.993 | 40.471 | 454 | 0 | 115.103 |

To measure coverage, each cohort's complete table served as the population. From it, 5000 samples per cohort were drawn, shortened as its report had been and analyzed from the shortened report alone. All range shares lay inside the 95% bounds together in 99,845 of 100,000 reports with Bonferroni and in 99,828 with range-calibrated, and the lowest coverage of a single cohort was 99.44% and 99.40%. Coverage lies above the nominal level because the bounds hold for every compatible table (Figure D.1).

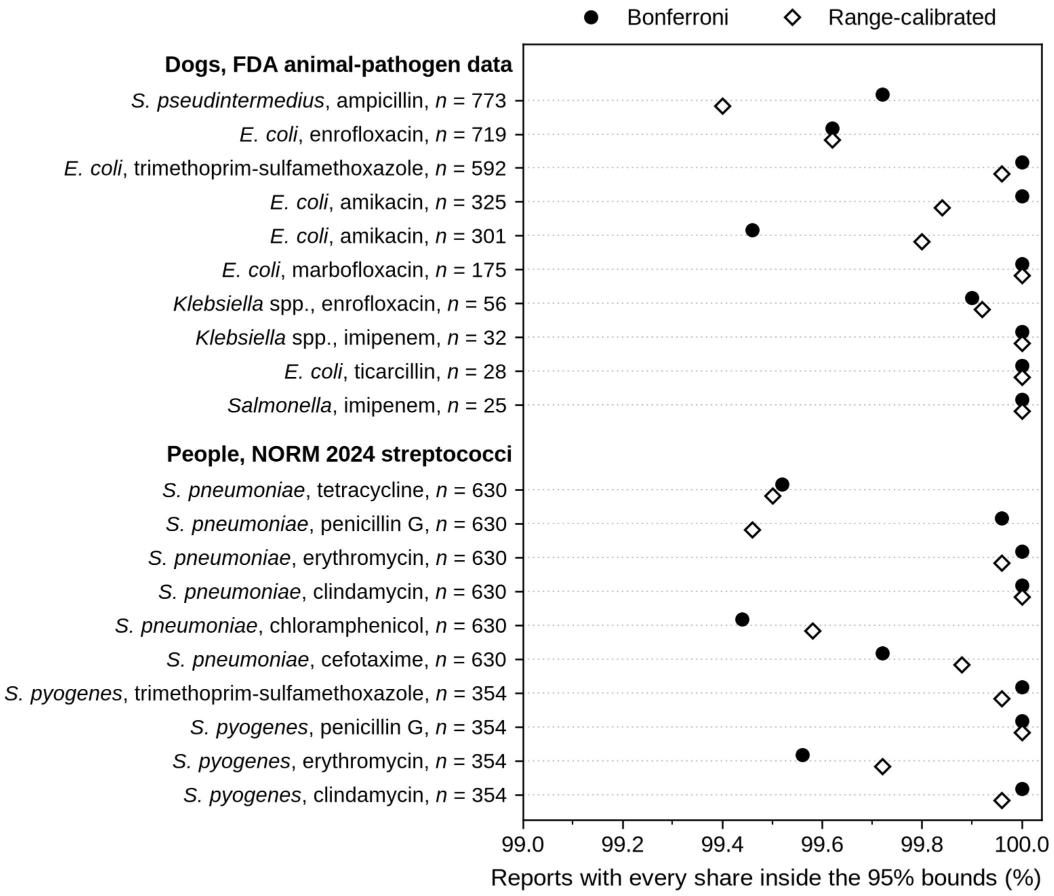


*Figure D.1. Coverage of the 95% population bounds in the simulation. Each cohort's complete table served as the population, and 5000 reports were drawn from it and shortened as its published report had been. A point is the share of reports in which every range share lay inside its bounds: filled circles Bonferroni, open diamonds range-calibrated. The nominal level, 95%, lies far to the left of this scale.*

Incomplete reporting has a clear cost. For the same cohorts, complete tables give Bonferroni intervals with a mean width of 10.62 percentage points, whereas MIC50, MIC90 and one count give 31.73, a median of 3.7 times wider (Figure D.2). Figure D.3 shows how long each construction took.

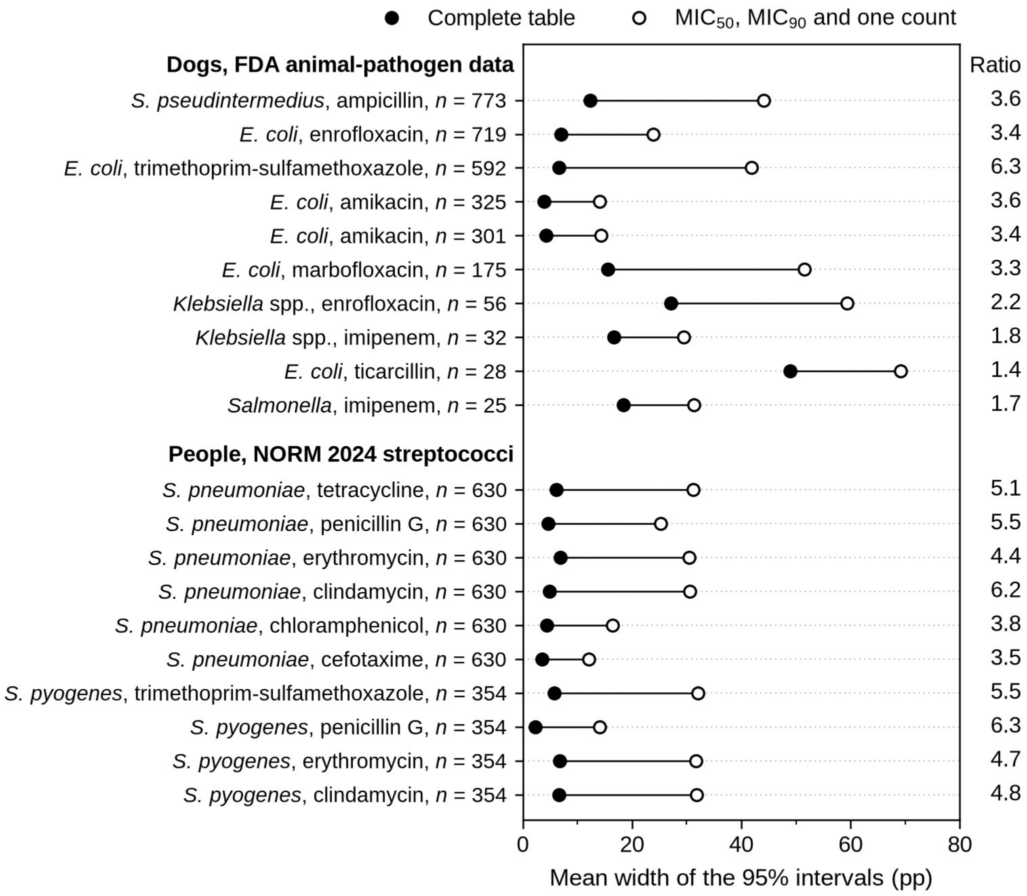


*Figure D.2. Mean width of the 95% Bonferroni population intervals for each cohort, from the complete table (filled circles) and from MIC50, MIC90 and one count (open circles); the number at the right is their ratio.*

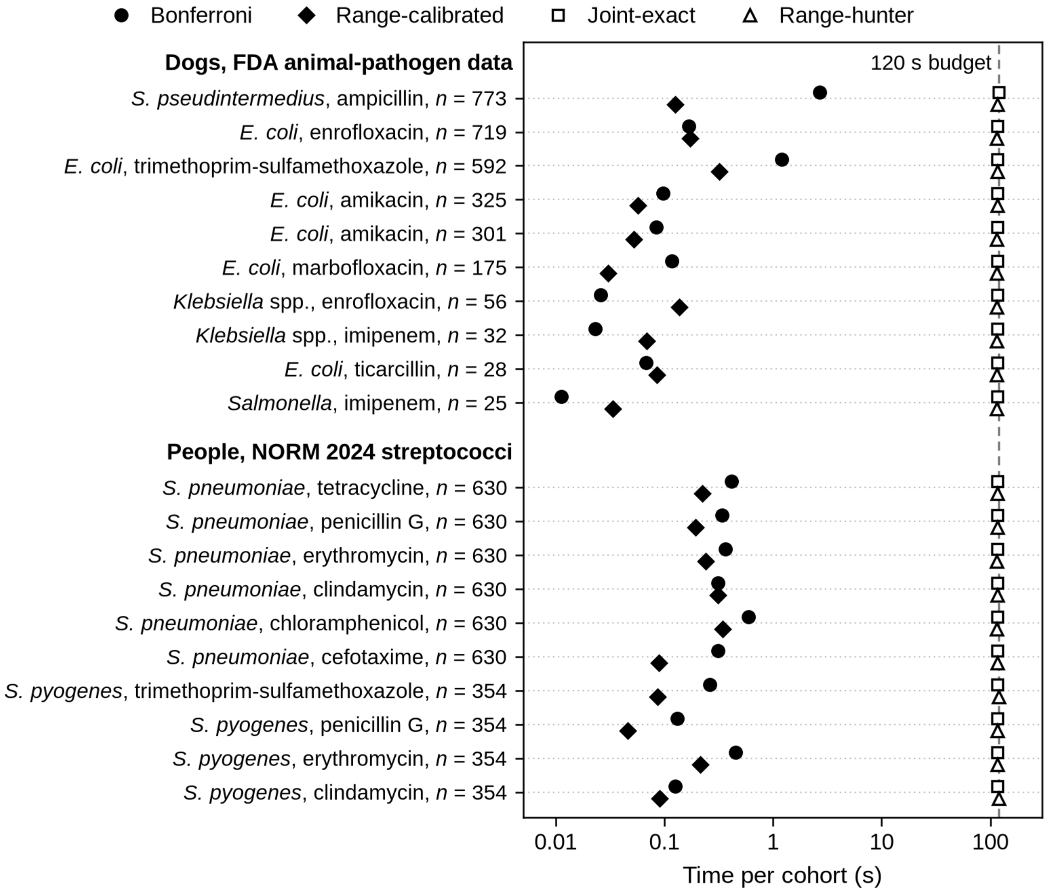


*Figure D.3. Seconds per cohort for the four constructions with version 2.0.0, measured with 80 calculations in parallel on one node and a 120-second budget per calculation. Bonferroni and range-calibrated met the 0.1 pp target in every cohort, while joint-exact and range-hunter ran for their budget and returned valid bounds.*

#### D.4 What the statistics and the algorithm each contribute

All 144 controlled reports were confirmed: the shape check that suffices for P6 issued 142 certificates, and the direct check of the bounds confirmed the other two reports. The scaling probes reached 1000 isolates or sixteen categories (Figure D.4).

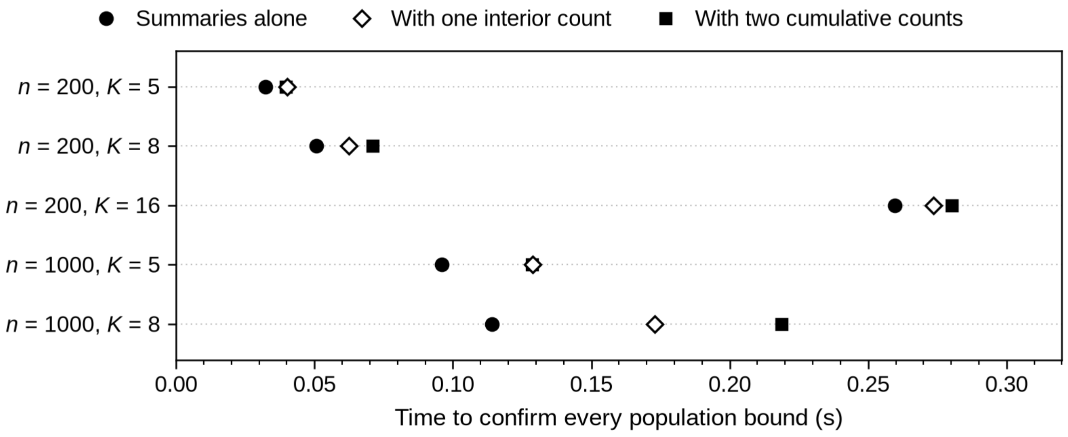


*Figure D.4. Fifteen deterministic test reports with uniform profiles, up to 1000 isolates or sixteen categories, each with three kinds of information. Every bound was confirmed. The times measure computation only and are separate from the biological cohort comparison.*

For the ampicillin report, at most five selected tables gave the same population bounds as all 7938 compatible tables before the count and all 546 after it, and all sixty checked bounds agreed within $10^{-9}$ percentage points. Median times over five runs on one node of the Helios supercomputer were 0.063 against 4.665 seconds before the count and 0.064 against 0.356 seconds after it (Appendix C, Figure C.3).

### D.5 Confirmation on 610 cohorts and synthetic populations

The complete tables come from the public isolate-level files of NARMS (retail meats, slaughter sampling, cecal sampling and minor species) and from the FDA animal-pathogen data, each checked by its SHA-256 value. Of 8017 eligible cohorts, ten per source, host and genus were drawn in the order of a hash of their identifiers. The 610 cohorts span 61 such groups, six bacterial genera, eleven host species or products and the years 1997–2024.

Each complete table was shortened in three fixed ways, always to MIC50 and MIC90 under ceiling ranks plus one more item: the count of the middle category, as in the development cohorts (the count report); the lowest and highest occupied categories (the range report); or the percentage of isolates above the middle category, rounded to a whole number (the percentage report). Bonferroni and range-calibrated were run on all three reports, and joint-exact and range-hunter on the count report, each with the same 0.1 pp target and 120-second budget as in D.3.

Bonferroni was narrower for cumulative ranges in all 610 cohorts for every report. Range-calibrated was narrower for single categories in 534 cohorts with the count report (87.5%), 303 with the range report (49.7%) and 378 with the percentage report (62.0%). The protocol confirmed the rule if, for the count report, each construction was narrower for its own kind of range in at least 80% of cohorts, and both parts were met.

Of 3.66 million resampled reports, 99.81% were covered with Bonferroni and 99.91% with range-calibrated. Of 1.74 million synthetic reports per construction, 99.68% and 99.72% were covered. The lowest coverage of a single configuration was 97.6% for the resampled tables and 96.9% for the synthetic populations, no configuration showed undercoverage and no calculation failed (Figure D.5).

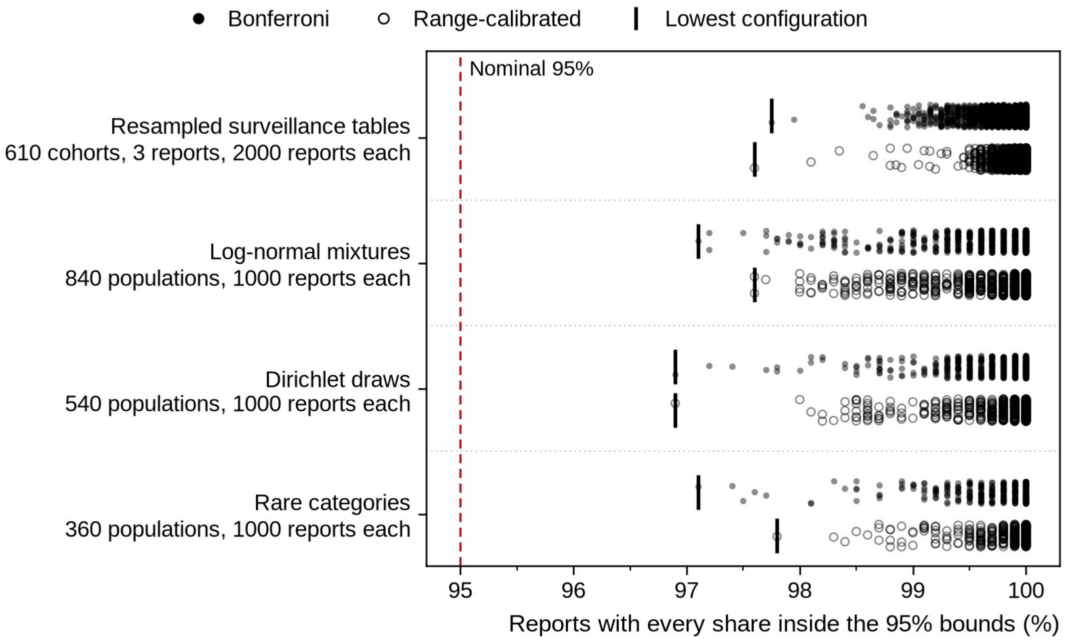


*Figure D.5. Coverage of the 95% population bounds on the confirmation data. A point is one configuration, a cohort or synthetic population with one kind of report: filled points Bonferroni, open points range-calibrated; the short vertical line marks the lowest configuration of each row. The dashed line is the nominal level.*

#### D.6 How the default construction was chosen

The default construction was chosen in a comparison whose design, methods and criteria were fixed before the final data were generated. It asked whether a new construction should replace Bonferroni, and it set the margins for a replacement in advance: a 5% narrowing of the intervals, a gain of 5 percentage points in resolved questions, kept coverage and at most twice the computing time.

The study contains 44 configurations with 10,000 cohorts each. Twelve have independent sampling, the design for which population bounds are intended, and 32 have Dirichlet–multinomial clusters (Technical Archive T7.3). The reports are the summaries alone, the summaries plus the count of one category and the summaries plus the counts of two categories, and the questions form two separately calibrated families, five upper tails and twenty ranges of adjacent categories.

With independent sampling, the best alternative, the nominated allocation, reduced the average widths for incomplete reports from 42.081 to 41.219 pp for tails and from 50.387 to 48.089 pp for all ranges. The reductions of 2.05% and 4.56% and the gains of 0.010 and 4.434 percentage points in resolved questions are below the margins set in advance. Bonferroni, the simplest construction, is therefore the default, and range-calibrated remains the option for questions about single categories (D.3, D.5).

Sampling design selects the analysis. Population bounds are for isolates sampled independently from one population, and study-unit calibration (D.8) is for collections organized in farms, plants, states or years.

### D.7 Bounds without a model

Because the bounds assume no distributional model, they hold whatever the population looks like. This was measured against model-based intervals on $18 \times 1000$ cohorts with independent sampling, $n = 60$, 240 or 960, six fixed populations, the reports of D.6 and the five-tail family.

The bounds of the program contained all five population tails in at least 99.61% of cohorts for every population. The model-based intervals were narrower, with mean widths of 17.223, 13.731, 35.870 and 21.618 pp for the normal, mixture, Dirichlet ½ and left36 models against 42.772 pp, and they contained the tails in 0.00 to 99.73% of cohorts, depending on whether the model matched the population. A model is therefore best added as a second step inside the bounds, as in Appendix C.10.

### D.8 Calibration for new study units

Calibration for a new study unit was first evaluated on FSIS poultry data, where a unit is a plant group, meaning poultry establishments under one owner (Table D.4). A unit counts as covered when all its held-out shares above a threshold lie inside their calibrated bounds. Cohorts had at least five observations, and the calibration rank was 19 of 19 at 95%.

Table D.4. Calibration outcomes.

| Data and calibration | Confidence | Test units | Units covered | Mean width, pp |
| --- | --- | --- | --- | --- |
| FSIS plant groups, uniform scaling | 95% | 30 | 27 | 15.2127 |
| FSIS plant groups, trained scaling | 95% | 30 | 30 | 14.5639 |
| NARMS state blocks | 90% | 6 | 5 | 26.1870 |

Without calibration, the mean FSIS width was 15.2207 pp, and the NARMS evaluation used nine calibration blocks. All 1524 shares of the trained-scale evaluation lay inside their bounds (Figure D.6).

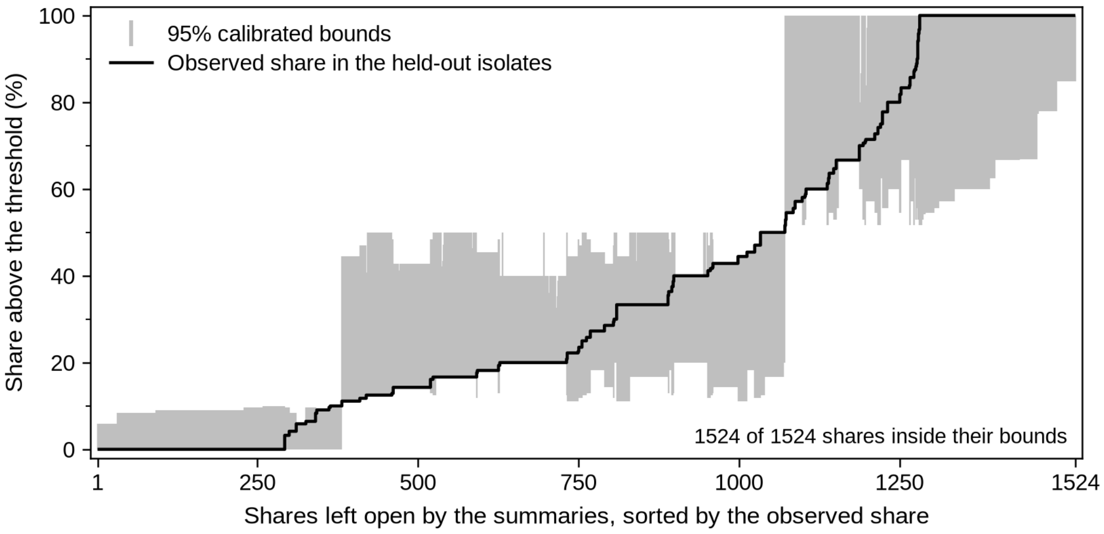


*Figure D.6. FSIS poultry data, 30 held-out plant groups. Each grey vertical line is the trained-scale calibrated 95% bound of one share above a threshold that the group's summaries did not fix; the black line is the observed share in the held-out isolates. All 1524 shares lie inside their bounds.*

The calibration was then tested on later data. For six datasets, dogs with *E. coli* or *S. pseudintermedius* infections from the FDA animal-pathogen data and retail meats with *Salmonella*, *Campylobacter*, *E. coli* or *Enterococcus* from NARMS, the unit is a state, and three consecutive years serve as training, calibration and test year.

Over the six datasets, the uniform reference covered 103 of 109 test units (94.5%) and the trained reference 101 (92.7%), against rank-based levels of 92.9–95.5%. The trained reference gave narrower intervals in every dataset. In retail *E. coli*, the dataset with the fewest calibration units, it narrowed the mean width from 24.07 to 18.12 pp and covered 8 of 13 units.

Calibration is for a new unit that varies in the same way as the calibration units. Synthetic units show this. Units were drawn around a fixed mixture population with Dirichlet concentration $c = 20$ or 100, so that units differ more or less from each other. Test units that varied like the calibration units were covered in 95.5–96.0% of cases. Figure D.7 gives every setting, including test units built to differ from the calibration units, with coverage between 88.5% and 99.99%.

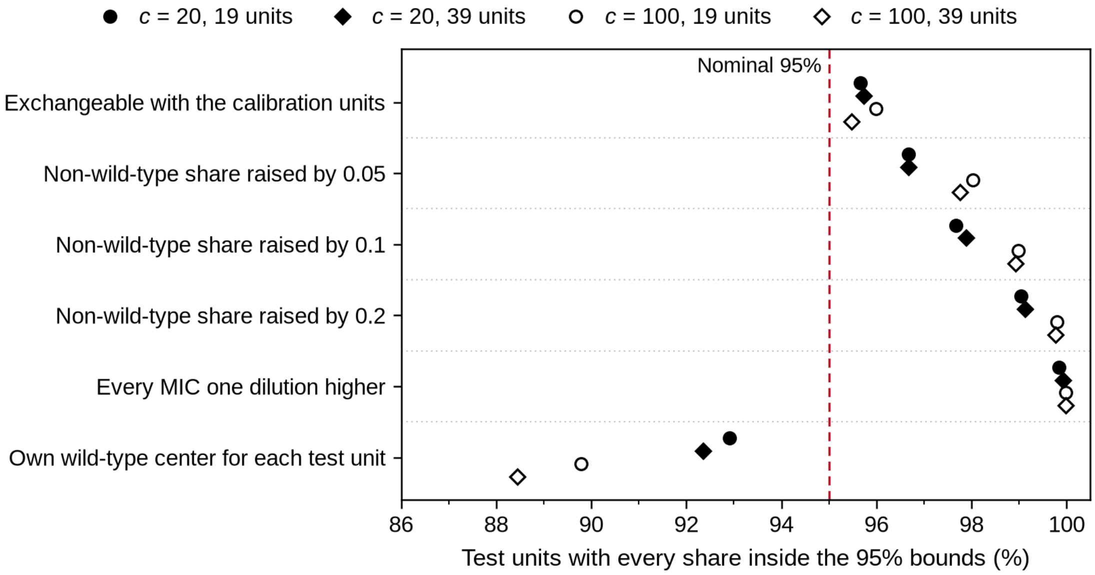


*Figure D.7. Study-unit calibration with synthetic units: share of 20,000 test units (100 in each of 200 repetitions) whose shares all lay inside the 95% calibrated bounds. Circles: 19 calibration units; diamonds: 39; filled: $c = 20$, open: $c = 100$, where $c$ is the Dirichlet concentration of the units around their population. The dashed line is the nominal level.*

Two further studies with fixed designs, 144 calendar windows and a comparison of six jurisdictions, are reported in Technical Archive T7.3.

#### D.9 Sufficient reporting in 180 tasks

The reporting evaluation used sixty complete cohorts, thirty from FDA animal-pathogen records and thirty from NORM human records. One task combines a cohort with an illustrative 5%, 10% or 20% target, which gives 180 tasks with 1809 threshold answers.

Reporting every unresolved count takes 405 counts over the 180 tasks, and the smallest sufficient reports take 115 (Figure D.8; Figure 5 of the article shows the totals). The standalone recipient verifier reproduced the reduction from 405 to 115 and all 1809 answers from the 180 certificates.

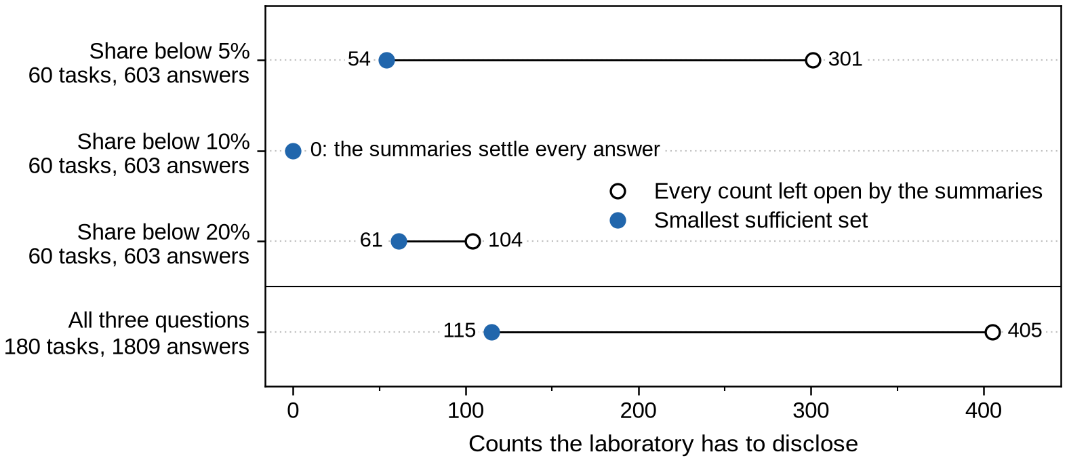


*Figure D.8. Sixty drug cohorts, three illustrative share criteria (5%, 10% and 20%) each: counts a laboratory has to disclose when it reports every unresolved count (open circles) and when it reports the smallest sufficient set (blue circles). Every one of the 1809 answers stays checkable. For the 10% criterion the summaries alone answer all sixty tasks.*

#### D.10 A report for a surveillance comparison: cost and precision

A laboratory or agency can ask a report to keep numbers as well as conclusions. What this costs was measured on the public EFSA data of Appendix C.12. The complete public records supplied the reference tables, and the initial reports were restricted to the denominator, the full panel, metadata and MIC50 and MIC90 categories under the ceiling rule. These reports were generated for the experiment from the complete public records.

Within each matched block, all three pairs of countries were compared at every common tested boundary, which gave 39 country-pair tasks and 294 contrasts.

The target decides what a report keeps. Keeping the observed signs used 59 counts and retained 35 of 96 directional population conclusions. Keeping all population classifications used 37 counts, with a largest outward shift of an interval end of 46.34 percentage points.

Keeping all classifications with a two-point tolerance required 113 counts, with a maximum observed loss of 1.95 points, and a five-point tolerance required 89 counts, with a maximum of 4.79 points. Both kept all 294 classifications and all 96 directional conclusions. Keeping the interval ends exactly required 150 counts and identified all 39 reference tables, so it acts as an optimized lossless comparison. Relative to it, the two-point and five-point tolerances reduced the counts by 24.7% and 40.7% (Supplementary Figure S6).

#### D.11 The count to request

When an answer is open, the program names one cumulative count to request by the rule of Appendix A.6: the largest guaranteed narrowing first, then the largest average narrowing, then nearness to the category in question and to the median. The complete ranking, with costs, is given in Technical Archive T4.6.

The rule was chosen on one set of complete tables from public surveillance data and evaluated on another (protocols/NEXT_COUNT.md in the evaluation folder). Each table was shortened to MIC50, MIC90 and the lowest and highest occupied categories. A task is one cohort and one category whose count this report leaves open. The program named a count, the complete table supplied its value, and the category was bounded again.

On the 601 confirmation cohorts, which were not examined before the rule was fixed, the named count narrowed the possible range of a category by a median of 84.2% and fixed the category exactly in 1353 of 3570 tasks. In 3002 of the 3482 tasks with more than one candidate, no other count would have narrowed the range more, and the best single count of each task gives a median of 86.3%. The other counts narrowed the range by a median of 16.7%. In the 1781 tasks in which some count guaranteed a narrowing, the median was 100% and no other count did better in any task. In the other 1789 tasks the median was 62.5%. With cohorts given equal weight, the median narrowing was 77.6%. The 545 development cohorts and the 610 cohorts of D.5 gave the same picture.

#### D.12 Reproducing the evaluation

The evaluation folder of the repository holds the protocol, inputs, scripts and result tables of all comparisons, with one command per comparison in evaluation/README.md. The reproduction package holds the jobs and their records, and its files hpc/reference_replay/README.md, supporting_analysis/04_external/OPTIMIZER_README.md and supporting_analysis/recipient_example_2pp/README.md give the commands that repeat the checks on the public EFSA data, the report-design calculation and the reading by a recipient.

The figures and the numbers of the worked examples have their own run. From the repository, with the libraries of figures/requirements-figures.txt and the released wheel installed, python reproducibility/reproduce_article.py --out output redraws the 31 figures of the article and its supplements and recomputes the 122 numbers that Appendices B and C and the examples of the article print. Table D.5 gives the result of this run and of its controls.

Table D.5. Reproduction of the figures and example numbers, with controls.

| Check | What is done | Result |
| --- | --- | --- |
| Positive control | 31 figures redrawn and 122 numbers recomputed with the released 2.0.0 wheel | 31 of 31 figures identical to the recorded figures; 122 of 122 numbers equal to the printed values |
| Negative control, figures | One isolate added to a published count of the Madrid data (2007, above 2 mg/L: 13 becomes 14) | Reported: Figure 1 differs in its plotted values and in all four files |
| Negative control, numbers | The count of the ampicillin example lowered by one isolate (59 becomes 58) | Reported: 8 of 122 numbers differ from the printed values |
| Three operating systems | The same run on Linux (Python 3.12 and 3.13), Windows and macOS (Python 3.13) | 122 of 122 numbers on each; the PDF files of all 31 figures identical byte for byte |
| Lean | P6Core.lean compiled with Lean 4.29.1 and the pinned mathlib revision, with the axiom audit and five controls, in the same workflow | 29 declarations checked; all five controls rejected |

### Sources


Gray N, Ferson S, De Angelis M, Gray A, Baumont de Oliveira F. Probability bounds analysis for Python. Softw Impacts 2022;12:100246. https://doi.org/10.1016/j.simpa.2022.100246.

NORM/NORM-VET. Usage of Antimicrobial Agents and Occurrence of Antimicrobial Resistance in Norway 2024. Tromsø / Ås / Oslo; 2025. https://www.fhi.no/contentassets/00f0b4a7a3d242c89b931c3badefdaf3/norm-norm-vet-2024-komplett.pdf.

U.S. Department of Agriculture, Food Safety and Inspection Service. Raw Poultry Sampling: fiscal-year 2020–2022 data and data dictionary [dataset]. https://www.fsis.usda.gov/news-events/publications/raw-poultry-sampling.

U.S. Food and Drug Administration. 2017–2024 Animal Pathogen AMR Data [dataset]. 2026. https://www.fda.gov/animal-veterinary/national-antimicrobial-resistance-monitoring-system/2017-2024-animal-pathogen-amr-data.

U.S. Food and Drug Administration. NARMS Integrated Reports/Summaries: isolate-level data for retail meats and food-producing animals [dataset]. 2026. https://www.fda.gov/animal-veterinary/national-antimicrobial-resistance-monitoring-system/integrated-reportssummaries.


The EFSA monitoring datasets are listed in the Sources of Appendix C.
