## Supplementary material for "MIC-50-90: A Python package for bounding MIC distributions from incomplete susceptibility reports": Technical Archive. Definitions, formal results and proofs

#### Definitions, formal results and proofs. MIC-50-90 2.0.0

#### Contents



T1 The report, the questions and the notation ... 2
T2 What a report establishes about the tested isolates ... 3
T3 From the tested isolates to the population ... 7
T4 Which counts to request and which to publish ... 12
T5 Calibration for a new study unit ... 16
T6 Materials and evaluation protocols ... 20
T7 Results and sensitivity analyses ... 21
T8 Independent mathematical and numerical checks ... 22
References ... 23



This archive holds the mathematics behind MIC-50-90: the definitions, the formal results and their proofs. The article and Appendices A–D explain what the program does and how well it works; the archive proves that its answers are correct. Each chapter and each formal result opens with a short explanation in plain words, mostly on the ampicillin report of Brookshire et al. [1], so the meaning of a result can be followed without reading its proof.

T1 fixes the terms. T2 shows what a report establishes about the tested isolates, T3 carries this over to the population they were sampled from, T4 finds the counts to request or to publish, and T5 calibrates bounds for a new farm, plant, state or year. T6 names the materials of the evaluation, T7 keeps the results that are recorded only here, and T8 lists the independent checks of the formal results. References are numbered within this archive.

Table T0.1 lists the formal results.

Table T0.1. The formal results and the settings in which they hold.

| Result | What it establishes | Holds for | Section |
| --- | --- | --- | --- |
| P5, count witnesses | $K + 1$ compatible tables reach the smallest and largest count of every range, so the sample bounds are exact | any report written as conditions on cumulative counts | T2, T3.2 |
| P7, measurement intervals | Categories certainly and possibly inside an event bound its share on the concentration scale | any panel, open and closed boundaries kept apart | T3.5 |
| P4, simultaneous cutoff | One cutoff, set by $n$, $K$ and the confidence level, covers all ranges of adjacent categories together | isolates sampled independently from one population | T3.1 |
| P6, endpoint theorem | At most $K$ tables give every population bound exactly | the increment condition (P6.1), checked by the program for the $n$ and cutoff at hand | T3.3 |
| P1–P3, joint region | A region over every compatible table covers the whole distribution, lies inside | independent sampling | T3.6 |

| Result | What it establishes | Holds for | Section |
| --- | --- | --- | --- |
| | the Bonferroni region and shrinks with true added counts | | |
| P8–P10 | A report is an exact box of cumulative counts; counts can settle the questions exactly when they separate all tables with different answers; an open target count must be requested | quantile, extreme and count conditions | T4.1 |
| P11, request plan | The cheapest adaptive plan; with unit costs $\lceil \log_2(m + 1) \rceil$ counts for m open targets | one coherent box, a common decision boundary | T4.1 |
| P12, minimum report | A laboratory needs at most two counts, chosen at minimum cost | one coherent box, a common boundary, a known table | T4.2 |
| Requests in rounds | The exact cost of requesting counts in batches with a cost per round | unions of prefix boxes | T4.3 |
| Theorems 1–2 | True added counts keep the calibrated event through any number of rounds, and the calibrated band intersected with the exact count interval keeps coverage | exchangeable study units | T5.6 |
| Theorems 3–4 | This update equals clipping to the whole-number band, and reprojection after true counts keeps coverage | one prefix reading; a one-dimensional transport ball | T5.8, T5.9 |

### T1 The report, the questions and the notation

MIC-50-90 works on one collection of isolates at a time: a known number of isolates, n, tested on a declared panel of K ordered MIC categories. A report about the collection may give MIC50, MIC90 or other quantiles, the lowest and highest observed category, counts and percentages. Every value refers to the same isolates and is read under a stated reporting rule, for example the rank that defines MIC90. A value that the source does not give adds no condition, and a result recorded as an interval, such as ≤0.12 mg/L, keeps that interval.

The program answers two kinds of question. Questions about recorded categories count isolates in categories of the panel. Questions about concentrations, such as the share of isolates with an MIC above 2 mg/L, keep the interval of every category, including open ends such as >1 mg/L (T3.5).

The input also records the sampling design, and the design selects the analysis. Bounds for the tested isolates need no sampling assumption (T2). Population bounds are for isolates sampled independently from one population (T3). Collections organized in farms, plants, states or years are described by calibration for a new study unit (T5). A threshold is recorded as a custom value, an epidemiological cut-off value (ECOFF) or a clinical breakpoint, with its source; the program uses it as a concentration and leaves its clinical reading to the user.

#### T1.1 Terminology

Table T1.1. Terms used across the documents.

| Term | Meaning |
| --- | --- |
| Summary | A reported MIC50, MIC90, other quantile, observed range or percentage |
| Count, cumulative count | The number of isolates in a category, range or tail; the number at or below a category boundary |
| Compatible table | A complete table of category counts that agrees with every value of the report |
| Witness | A compatible table that reaches a stated bound |
| Sample bounds | The smallest and largest count of a range over all compatible tables |
| Population bounds | The ends of a confidence interval for a population share |
| Reading, reporting variant | One complete reading of a report, for example MIC90 at rank 61; several can be kept side by side |
| Disclosed count | A count that a laboratory publishes |
| Certificate | The file from which a recipient recomputes the declared answers |

#### T1.2 Notation

Table T1.2. Main symbols.

| Symbol | Meaning | Where |
| --- | --- | --- |
| $n$, $K$ | Number of isolates; number of recorded MIC categories | All chapters |
| $h$, $h_j$ | A complete table of category counts; its count in category $j$ | T2–T5 |
| $H$ | The set of tables compatible with the report | T2–T5 |
| $h^\star$ | The true table, held by the laboratory | T4.2, T5 |
| $F_j$, $S_j$, $T_q$ | Cumulative count up to category $j$; tail count $n - F_q$ above cut $q$ | T2–T5 |
| $D$ | Closed matrix of bounds on differences of cumulative counts | T2.3, T3 |
| $p$, $q$ | Population category and cumulative probabilities | T3 |
| $\alpha$ | Allowed error; the confidence level is $1 - \alpha$ | T3, T5 |
| $L$, $U$ | Lower and upper binomial confidence limits (T3.3); otherwise bounds named in the text | T3.3 |
| $m$ | Number of ranges in a family (T3.1) or of open targets (T4) | T3.1, T4 |
| $c$, $c_q$ | Simultaneous cutoff of P4; cost of the count at cut $q$ | T3.1, T4 |

### T2 What a report establishes about the tested isolates

A report such as "67 isolates, MIC50 ≤0.12 mg/L, MIC90 0.5 mg/L" does not say how many isolates lie in each category, but it rules out most possibilities. Every complete table that agrees with the report is possible, and no other table is. The smallest and the largest count of a category over these tables are therefore exact limits: the true count lies between them, and each limit is reached by a table that agrees with the report. This chapter shows how the limits are computed, how wide they are between MIC50 and MIC90, and what one more count adds. The limits concern the tested isolates and need no assumption about how they were sampled.

**A report as conditions on counts.** A complete table h consists of whole numbers $h_1, \ldots, h_K \geq 0$ that add up to n. A quantile of rank r in category c says that at most $r - 1$ isolates lie below category c and at least r at or below it. Observed extremes, counts of a category or range and counts above a threshold give conditions of the same kind. When the source does not state its reporting rule, several readings are kept; the displayed result spans all of them, and the result of each reading stays available beside it.

**Answers to questions.** For a question such as whether the share above 4 mg/L is below 5%, the answer is yes when every possible value meets the criterion, no when none does, and open otherwise. Sample limits are fractions of whole numbers and are compared with the exact criterion before any rounding for display.

#### T2.1 Relation to established methods

Methods for MIC data usually start from complete category counts: they measure the information lost by categorization [2], characterize wild-type distributions and epidemiological cut-off values [3], detect change over time [4, 5] and fit interval-censored mixtures [6]. MIC-50-90 starts from the values a report actually gives and builds on the established methods listed in Table T2.1.

Table T2.1. Components of MIC-50-90 and the established basis of each.

| Component | Established basis | What MIC-50-90 adds |
| --- | --- | --- |
| Bounds from ordered summaries | Probability boxes and constraint propagation [7, 8] | Discrete panels, rank readings, tables that reach each bound; same bounds as the probability-box software on the same information (T7.1) |
| The value of an additional count | Optimal recovery [9] | The exact gain of a count in MIC reports, with costs (T2.2, T4) |
| Population uncertainty | Partial identification [10], exact binomial inversion [11] | Sample and population bounds side by side from the same information (T3) |
| Simultaneous range confidence | Binomial tails, the union bound, Turán's graph bound | A fixed cutoff for all ranges (P4), count witnesses (P5), the endpoint theorem (P6) |
| Joint distribution confidence | minP tests and simultaneous bands [12, 13] | A region over every compatible table, with certified numerical enclosures (T3.6–T3.7) |
| Sufficient reporting | Decision trees and certificate complexity [14, 15] | Necessary and sufficient counts for MIC reports (P8–P12) and verification by the recipient |
| Calibration for new units | Split-conformal ranks [16, 17]; interval outcomes [18] and probability-box envelopes [8] | Calibrated bounds from summaries alone and a true-count update that keeps their guarantee (T5) |

Other software answers neighboring questions: AMR [19] and MIC [20] handle individual MIC values, and estmeansd [21], metamedian [22, 23] and rquest [24, 25] work with medians and quantiles in other settings.

#### T2.2 The gap between MIC50 and MIC90 and the value of one count

Between MIC50 and MIC90 a report says almost nothing. If a breakpoint lies between the two categories, anything from about 10% to 50% of the isolates may exceed it.

Let MIC50 and MIC90 lie in different categories with ranks $r_{50}$ and $r_{90}$. At a boundary at or above the MIC50 category and below the MIC90 category, the cumulative count lies between $L = r_{50}$ and $U = r_{90} - 1$, so the share above that boundary lies between $1 - U/n$ and $1 - L/n$, a range of width $(U - L)/n$. Under ceiling ranks, $r_{50} = \lceil n/2 \rceil$ and $r_{90} = \lceil 0.9n \rceil$, so the share is more than 10% and at most 50%. The width approaches 0.4 in steps: 7/20 = 0.35 at n = 20 and 7/21 = 0.333 at n = 21 (Figure TA1). A larger collection narrows the answer only through a count that falls between the two ranks. Every nondecreasing sequence of whole cumulative counts within these limits belongs to a compatible table, because its differences are nonnegative category counts.

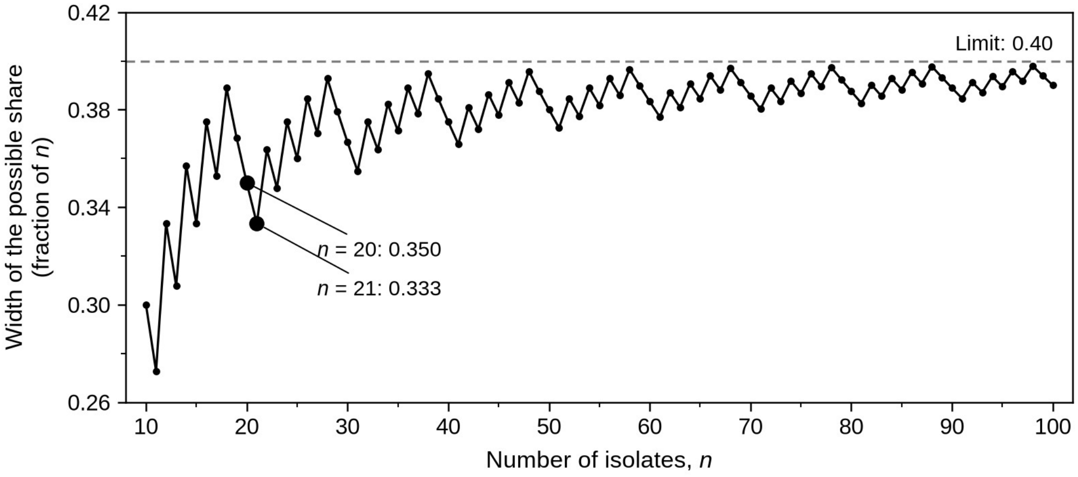


*Figure TA1. Width of the possible share between the ceiling ranks of MIC50 and MIC90 for n = 10 to 100. Because ranks are rounded up, the width changes in steps: it is 7/20 = 0.350 at n = 20 and 7/21 = 0.333 at n = 21, and it approaches 0.40.*

One more count helps most when it falls between two open questions. For a single target t inside the gap, another cumulative count may return L if it lies below t and U if it lies above, and the target keeps its full range; the guaranteed gain is zero. For two targets on either side of a requested boundary, a returned value a leaves the left target between L and a and the right target between a and U, so their widths add up to $U - L$ for every answer, against $2(U - L)$ before. One count halves the summed worst-case width. At n = 100, L = 50 and U = 89, and the summed width falls from 0.78 to 0.39 (Figure TA2). An independent enumeration of compositions for n = 10, five categories, MIC50 in category 2 and MIC90 in category 5 finds 100 compatible tables, a summed width of 0.6 before the count and 0.3 after it, as the program does.

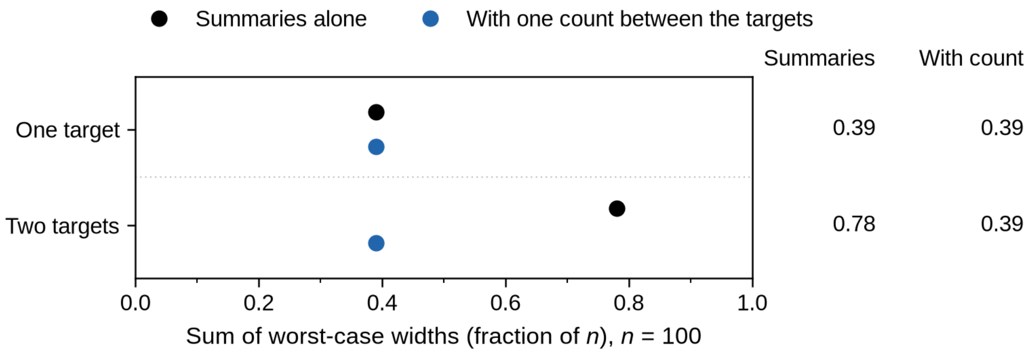



*Figure TA2. The value of one count between two targets, n = 100. A count strictly between two target cuts halves their summed worst-case width under the stated gap conditions; for a single target the same count leaves the worst case unchanged. Black: summaries alone; blue: with the count.*

#### T2.3 Exact search over cumulative counts

All limits come from one calculation. Each condition of a report says that the number of isolates between two boundaries is at most or at least some value. Following these conditions through one another gives the tightest limit on every range, and this is a shortest-path problem.

Write $F_j$ for the count in the first j categories, with $F_0 = 0$ and $F_K = n$. Each condition limits a difference $F_b - F_a$ from above or below. These limits form a directed graph on the boundaries 0, …, K: an upper limit is an edge in one direction, a lower limit an edge of negative weight in the other, and nonnegative category counts add edges that keep the cumulative counts nondecreasing. Shortest paths give the tightest limit on every difference, and with whole-number weights every tightest limit is a whole number reached by a table [26, 27].

The same closure gives the effect of a requested count. The answer $F_q = a$ adds two edges. The new lower limit of $F_j$ is the larger of its old lower limit and a minus the tightest limit on $F_q - F_j$; the new upper limit is the smaller of its old upper limit and a plus the tightest limit on $F_j - F_q$. When the answer is feasible, a shortest path that uses both new edges contains a cycle of nonnegative weight and can be shortened, which proves these formulas. To rank the counts that could be requested, the program goes through every feasible answer, combines the updated limits over all readings that admit it and keeps the worst. In thirty seeded cases this ranking agreed with repeated linear optimization, with a largest difference of $2.23 \times 10^{-16}$.

#### T2.4 The finest grouping at a chosen precision

A report may not fix every category, yet still fix wider groups well enough. The program finds the largest number of groups whose shares are all known to within a chosen precision $\delta$.

For every range of adjacent categories (a, b], the closure of T2.3 gives the smallest and largest count. Let $d = \lfloor n\delta/100 \rfloor$. Draw an edge from boundary a to boundary b when the count of (a, b] and the cumulative count at b are both known to within d isolates. A path from 0 to K is then a grouping that meets the precision, and every such grouping is a path, so the longest path in this acyclic graph gives the largest number of groups; among groupings of equal length the one whose boundaries come first is taken. Both conditions are needed, because two cumulative shares known within $\delta$ can leave the share between them less precise. The single group of all n isolates always qualifies. The user sets $\delta$.

### T3 From the tested isolates to the population

The 67 ampicillin isolates are a sample. A reader usually wants to know about the population they came from: what share of such isolates falls into category 0.5 mg/L? If the complete table were known, a confidence interval would answer this. Here the table is unknown, but it is one of the compatible tables, so the program takes the confidence construction for every compatible table and unites the results. Whichever table is the true one, the union contains its interval, and the coverage is kept. For ampicillin, the 95% range-calibrated bounds for the population share in category 0.5 mg/L are 0.0037–65.2% from the summaries alone and 0.11–25.0% with the count of 59 (Appendix C.4). This chapter proves the coverage of each construction offered by the program and the endpoint theorem, which shows that a handful of tables gives the same bounds as all compatible tables.

**Setting.** The isolates are sampled independently from one population with fixed category probabilities on the declared panel. The panel, the confidence level and the construction are fixed before the bounds are seen, and the report is correct for the stated n and readings. Each construction covers a fixed family of ranges, so a reader may examine any member of the family without further correction.

The simplest case shows the idea. Under independent sampling the true count above a fixed threshold has a binomial distribution, and under a correct report it is one of the compatible counts. The union of the Clopper–Pearson intervals [11] over the compatible counts therefore contains the interval of the true count and keeps its coverage; spreading the error over a fixed family of thresholds gives a Bonferroni guarantee. For reports whose conditions are differences of cumulative counts, every whole count between the smallest and largest compatible count is itself compatible (the conditions keep their interval structure when an equality is added), so the union never contains a count that no table has. An exact enumeration of every four-category table at $n = 5$, 10 and 20 for three probability vectors, (0.7, 0.1, 0.1, 0.1), (0.1, 0.4, 0.4, 0.1) and (0.01, 0.01, 0.08, 0.9), which gives 56, 286 and 1771 tables, confirms this. For reports of the ceiling MIC50 and MIC90 at a requested level of 0.95, the smallest marginal coverage over the nine cases and three internal targets was 0.982855, and the three intervals at the Bonferroni level $1 - 0.05/3$ covered all three tail shares together with probability at least 0.993631.

#### T3.1 Simultaneous confidence for all ranges of adjacent categories

A reader may look at any category or any group of adjacent categories. The range-calibrated construction protects all of them at once with one cutoff fixed in advance. The cutoff is never stricter than the Bonferroni cutoff for the same ranges, and a graph argument often allows a milder one, which gives narrower intervals.

For a range that holds $x$ isolates and has population share $q$, define the score

$$b(x, q) = \min\{1, 2 \Pr(B \le x), 2 \Pr(B \ge x)\}, \text{ where } B \text{ has a Binomial}(n, q) \text{ distribution.}$$

In cumulative coordinates $F_0, \ldots, F_K$ it suffices to test the $m = K(K - 1)/2$ pairs $0 \le a < b < K$, because a range that ends at the last boundary is the complement of a tested range with the same score. For $K = 1$ no cutoff is needed.

**Proposition P4 (fixed simultaneous cutoff).** Let $E_r(K)$ be the number of edges of the balanced complete r-partite graph on $K$ vertices. For $r = 1, \ldots, K - 1$ let

$$c_r = \min\{2\alpha/(m + E_r(K)), 2[r/(r + 1)]^n\},$$

and set $c = \min\{1, \max(\alpha/m, c_1, \ldots, c_{K-1})\}$. For a complete table $h$, keep the population law $p$ when $b(x, q) \ge c$ for the count $x$ and the share $q$ of every tested range. Under independent sampling, this region contains the true law with probability at least $1 - \alpha$.

**Proof.** For $t < 1$, the event $b(B, q) < t$ consists of at most two tails of the count distribution, each with probability at most $t/2$. Both tails are nonempty only if $a_t \le q \le 1 - a_t$, where $a_t = 1 - (t/2)^{1/n}$. Join two of the $K$ cumulative coordinates when the share between them lies in this interval. If $a_t > 1/(r + 1)$, no $r + 1$ coordinates are all joined to each other: their $r$ consecutive gaps would add up to at least $r \times a_t$, while the outermost pair is at most $1 - a_t$ apart. By Turán's theorem [28, Theorem 1.2.4] the graph has at most $E_r(K)$ edges, so the rejection probabilities add up to at most $(m + E_r(K)) \times t/2$ whenever $t < 2[r/(r + 1)]^n$. The plain bound $m \times t$ holds as well. The choice of $c$ makes one of these bounds at most $\alpha$ for every $t < c$, and letting $t$ increase to $c$ proves the result. The proof uses no assumption about the shape of the distribution and no asymptotic approximation.

For an incomplete report, the program unites these regions over all compatible tables and readings. A correct report contains the observed table, so the union keeps the coverage of P4, and true added counts from the same isolates shrink it without changing the coverage event.

#### T3.2 Count witnesses and certified population ends (P5)

Every count limit of T2 is reached by some table. In fact $K + 1$ tables, one built from each category boundary, reach all of them together. The program uses these tables to display the count limits and to bracket each population end from inside.

For a fixed table, accepting a law by the score means that the population share of every tested range lies within its Clopper–Pearson interval. For one reading, let $D$ be its closed integer difference matrix, with $S_b - S_a \le D[a, b]$, $S_0 = 0$ and $S_K = n$. Because binomial interval ends increase with the count, the extreme count bounds give an outer polytope for the population shares.

**Proposition P5 (count witnesses and population certificates).** For $v = 0, \ldots, K$ set $S_j(v) = D[v, j] - D[v, 0]$. These $K + 1$ potentials define compatible whole-number tables, and every range count reaches its minimum and its maximum within this family. A population end is certified to a tolerance when inward projections from these tables and the outward projection of the report agree within that tolerance.

**Proof.** Closure gives $D[v, b] \le D[v, a] + D[a, b]$, so every potential satisfies every count condition, and the fixed totals give $D[v, K] - D[v, 0] = n$. Since $D[a, a] = 0$, row $a$ reaches $D[a, b]$ and row $b$ reaches $-D[b, a]$. The inward polytope of each witness lies inside its complete-table region and hence inside the union, so its projections bound the extremes of the union from inside, while the outward projections bound them from outside; the gap between the two bounds the numerical error. T3.3 gives the condition under which the witness tables reach the population ends exactly.

#### T3.3 The endpoint theorem (P6)

The ampicillin summaries agree with 7938 complete tables, and the population bounds must hold for all of them. Computing them table by table takes time that grows with the number of tables. The endpoint theorem shows that, under a condition on the binomial confidence limits that the program checks, the $K$ witness tables of P5 already give every population bound exactly. For ampicillin, five tables replace 7938, and the calculation takes 0.06 instead of 4.7 seconds. The condition concerns only $n$ and the cutoff, never the shape of the MIC distribution.

**Setting of P6.** Fix $n$, the panel of $K$ categories and the cutoff $c$ of P4. Let $L(x)$ and $U(x)$ be the exact equal-tailed binomial confidence limits at that cutoff. They increase, lie in $[0, 1]$ and satisfy $L(x) = 1 - U(n - x)$ and $U(n) = 1$. Assume the increment condition

$$L(d) \le U(x + d) - U(x) \le U(d) \text{ for all whole } x \text{ and } d \text{ with } 0 \le x \le x + d \le n. \text{ (P6.1)}$$

Discrete concavity of $U(0), \ldots, U(n)$ implies (P6.1), and the program checks it for the chosen $n$ and $c$ (T3.4). For one reading let $D$ be its closed integer difference matrix, as in T3.2, and define the $K + 1$ tables $h^v$ by $S^v_j = D_{vj} - D_{v0}$. The conditions may be any bounds on counts of adjacent categories.

**Theorem P6 (population ends from count rows).** Under these conditions, the union of the population regions of $h^0, \ldots, h^K$ has the same lower and upper end, for every range of adjacent categories, as the union over all compatible tables. For a range $A$ other than the whole panel, with smallest and largest compatible counts $m_A$ and $M_A$, the population interval is

$$I_A = [L(m_A), U(M_A)]. \text{ (P6.2)}$$

The whole panel has the interval $[1, 1]$ and the empty range $[0, 0]$. With several readings, the theorem applies to each and the results are united.

Table T3.1 places P6 among related results.

Table T3.1. Related results and their role in the argument.

| Source result | Mathematical object | Role here |
| --- | --- | --- |
| Škulj, Lemma 4 and Theorem 1 [29] | Extreme distributions of a probability box | Related geometry; P6 treats a union indexed by compatible whole-number tables |
| Chafaï and Concordet, Theorem 2.2 [30] | Confidence regions from covering collections | The coverage foundation; P6 adds the ends of the range construction |
| Malloy et al. [31]; Lin et al. [32] | Multinomial regions of minimum volume | A different target, set volume |
| Dechter et al. [27] | Closed difference constraints | The route to tight count bounds and row potentials |

**Proof of P6.** *Step 1. Increments of the limits.* Condition (P6.1) also bounds the increments of $L$, because $L(x + d) - L(x) = U(n - x) - U(n - x - d)$. It implies the crossing inequality

$$L(x + y) \le L(x) + U(y) \le U(x + y) \text{ for } x, y \ge 0 \text{ and } x + y \le n, \text{ (P6.3)}$$

obtained by applying (P6.1) with starting value $y$ and length $n - x - y$, subtracting from one and using complementarity. When $U$ is concave, its increments of length $d$ decrease with the starting point, from $U(d) - U(0) \le U(d)$ down to $U(n) - U(n - d) = L(d)$, so concavity implies (P6.1).

*Step 2. A population law from a witness table.* For an anchor $0 \le v < K$, set $T_j = -L(-D_{vj})$ for $j < v$, $T_v = 0$ and $T_j = U(D_{vj})$ for $j > v$, and subtract $T_0$ from all values. For $0 < v < K$, the total count gives $D_{vK} = D_{v0} + n$, hence $T_K - T_0 = 1$ by complementarity; for $v = 0$ this follows from $U(n) = 1$. Nonnegative count conditions and monotonicity make every successive difference nonnegative, so the values define a population law. Anchor $K$ gives the same table as anchor 0, because $D_{Kj} = D_{0j} - n$.

*Step 3. Every range of the constructed law.* For a range $i < j$ that does not contain $v$ strictly inside it, (P6.1) or its complementary form gives $L(S^v_j - S^v_i) \le T_j - T_i \le U(S^v_j - S^v_i)$. For $i < v < j$ the crossing inequality (P6.3) gives the same, and for $i = v$ or $j = v$ one side holds with equality. The law therefore lies in the region of $h^v$.

*Step 4. Both ends are reached.* Every compatible table satisfies $-D_{ji} \le S_j - S_i \le D_{ij}$, so every compatible population projection of a proper range lies in $[L(-D_{ji}), U(D_{ij})]$. The law anchored at $i$ reaches the upper end, and the law anchored at $j$ reaches the lower end when $j < K$; for $j = K$, anchor 0 gives $1 - U(D_{0i}) = L(n - D_{0i}) = L(-D_{Ki})$. These laws lie in the regions of the witness tables, which proves both equalities. Anchors 0 and $K$ coincide, so at most $K$ distinct tables are needed.

##### T3.3.1 Why the condition is there and why K tables are needed

**The increment condition is weaker than concavity.** At $n = 4$ the sequence $U = (2/5, 3/5, 7/10, 9/10, 1)$, with the complementary $L$, passes all 15 checks of (P6.1) but is not concave, since $2 \times 7/10 < 3/5 + 9/10$.

**Without the condition a separate limit can be out of reach.** Let $n = 2$, $K = 3$, $h = (0, 1, 1)$, $U = (3/5, 7/10, 1)$ and $L = (0, 3/10, 2/5)$. The separate upper limit for the empty first category is 3/5, but the two other categories need at least 3/10 each, so the first can have at most 2/5; the law $(2/5, 3/10, 3/10)$ reaches this value and meets every range condition. Here $U(1) - U(0) = 1/10 < L(1)$, so (P6.1) fails. For the binomial limits the program checks the condition directly.

**K tables are the minimum for the general class.** If a report gives only $n$ and the $K$ categories, the upper probability of each category $j$ is one, reached only by the table $h = n\,e_j$. Reaching all $K$ category maxima needs all $K$ concentrated tables, and for $n = 1$ the condition holds, so this example lies inside the class of P6. Particular reports, such as one with a given MIC50 and MIC90, may need fewer.

#### T3.4 Checking the condition and certifying the ends

The condition depends only on $n$ and the cutoff, so one check serves every report with the same $n$ and cutoff. Directed binomial-tail brackets bound each exact $U(x)$, and the inequalities $2U_{\text{lower}}(x) \geq U_{\text{upper}}(x - 1) + U_{\text{upper}}(x + 1)$ for $x = 1, \ldots, n - 1$ certify concavity, and hence (P6.1), in exact rational arithmetic; a separate receiver checks every bracket. Askitis [33] proves logarithmic concavity of the inverse incomplete beta function in one parameter, whereas the path used here changes both, so the program certifies the condition directly. When a comparison stays open, the witness checks of T3.2, which hold for every $n$, bracket each end, and any interruption leaves a valid outer bound.

#### T3.5 Measurement intervals (P7)

An MIC is recorded as an interval, for example ≤4 mg/L. A question such as "MIC above 2 mg/L" may cut through that interval, and the isolates inside it may lie on either side. The program keeps these isolates apart: they count toward the upper bound and not toward the lower one.

For an event $A$ on the concentration scale, let $D(A)$ be the recorded categories that lie wholly in $A$ and $P(A)$ those that can meet $A$.

**Proposition P7 (measurement-interval projection).** For every distribution of concentrations compatible with the measurement intervals,

$$\sum_{j \in D(A)} p_j \leq \Pr(\text{MIC} \in A) \leq \sum_{j \in P(A)} p_j.$$

Projecting one simultaneous confidence region onto these two sums keeps its coverage, with no further correction. For sample counts the same inequalities give exact whole-number bounds.

**Proof.** An isolate in a category wholly inside $A$ belongs to $A$, and an isolate outside every category that meets $A$ does not. Adding these statements over the isolates proves the inequality. On the event that the true category probabilities lie in the region, both projected bounds contain the true share. Inside an interval that the boundary of $A$ cuts, the isolates can lie on either side, so each count bound is reached without changing any category count. A reading at finer concentrations settles where they lie (Appendix C.5).

#### T3.6 A joint confidence region for the whole distribution (P1–P3)

The joint-exact construction treats all $K - 1$ internal boundaries as one family and asks which population distributions could have produced some compatible table. It keeps the joint structure of the report, which separate count limits lose.

Let $q_j$ be the population cumulative probability at boundary $j$ and $S_j(h)$ the cumulative count of a table $h$. For $B$ with a Binomial$(n, q_j)$ distribution, let $b_j(s; q_j) = \min\{1, 2 \min[P(B \le s), P(B \ge s)]\}$. Let $T_q(h)$ be the smallest of these scores over the internal boundaries, $G_q(t) = P_q\{T_q(X) \le t\}$ under multinomial sampling, $t_H(q)$ the largest value of $T_q(h)$ over $h$ in $H$, and $p_H(q) = G_q(t_H(q))$. The region $C(H)$ contains the ordered vectors $q$ with $p_H(q) \ge \alpha$.

**Proposition P1 (simultaneous coverage).** If the realized table $X$ belongs to $H$, $C(H)$ contains the true cumulative probabilities with probability at least $1 - \alpha$. Indeed, $G_q(T_q(X))$ is super-uniform, and maximizing over a set that contains $X$ cannot decrease it. Projections of $C(H)$ give simultaneous intervals for cumulative and category probabilities.

**Proposition P2 (Bonferroni containment).** The union bound gives $G_q(t) \le (K - 1)t$, so $C(H)$ lies inside $B(H)$, the union over $h$ in $H$ of the cumulative vectors with $b_j(S_j(h); q_j) \ge \alpha/(K - 1)$ for every $j$. The joint construction is therefore never wider than the Bonferroni region.

**Proposition P2a (exact range projections of the Bonferroni region).** Let $L(s)$ and $U(s)$ be the Clopper–Pearson limits at error $\alpha/(K - 1)$. For a range $(a, b]$, the extremes over $B(H)$ are the minimum of $\max\{0, L(t) - U(s)\}$ and the maximum of $U(t) - L(s)$ over the compatible pairs $(S_a, S_b) = (s, t)$. A pair is compatible exactly when $-D[a, 0] \le s \le D[0, a]$ and $\max(-D[b, 0], s - D[b, a]) \le t \le \min(D[0, b], s + D[a, b])$.

**Proof.** Necessity of the pair conditions follows from the closure. For sufficiency, fix the values at $R = \{0, a, b\}$ and set $S_j = $ min over $r$ in $R$ of $\{S_r + D[r, j]\}$: the triangle inequality gives every difference condition, the pair conditions keep the fixed values, and whole-number distances give a whole-number table. Both sequences of limits are nondecreasing, so the extreme of each pair extends to an ordered population distribution function, by running maxima of the lower limits; these are therefore exact projections, each built from one compatible table. With $V$ readings the work is $O(VK^3 + VK^2n)$.

**Proposition P3 (added information from the same isolates).** For a nonempty $H'$ contained in $H$, the maximum of $T_q$ over $H'$ cannot exceed that over $H$, so $C(H')$ lies inside $C(H)$. True refinements keep the realized $X$, so the same event covers every adaptive sequence of refinements, with $n$, panel, level and statistic fixed. New isolates start a new analysis.

#### T3.7 Computing and enclosing the joint region

For a fixed $q$, the condition $T_q(h) \ge t$ puts each cumulative count in a whole-number interval, so a binary search over the finite set of scores finds $t_H(q)$ with the difference constraints of T2.3, and a binomial recursion over the boundaries gives the probability $G_q$. The region is enclosed by ordered parameter boxes: a box is discarded only when a verified upper bound on its p-value, computed with outward rounding at forty decimal digits, is below $\alpha$. Open boxes stay in the cover, so an interruption leaves a valid outer bound, and the report states whether the requested tolerance was reached. The construction follows the minP principle of Westfall and Young [12] and the equal-local-level bands of Weine, McPeek and Abney [13]; treating incomplete categorical data through compatible completions goes back to credal approaches [34].

#### T3.8 Joint range inference using event dependencies

The range-hunter construction covers the same family of ranges as P4 but uses the dependence between range events, and can therefore be narrower. For a law p, let $T_p(h)$ be the smallest binomial score over the family, $G_p(t) = P_p\{T_p(X) \leq t\}$, and $U_p(t)$ an upper bound on $G_p(t)$ from single events and their pairwise intersections, the spanning-tree inequality of Hunter [35] or, for at most twelve comparisons, a certified moment bound. With $V_p(t)$ the infimum of $U_p(s)$ over $s \geq t$ and $M_p(H)$ the maximum of $T_p(h)$ over H, the law p is kept when $V_p(M_p(H)) \geq \alpha$.

**Coverage.** $G_p$ is nondecreasing and $G_p(s) \leq U_p(s)$, so $G_p(t) \leq V_p(t)$. Under the true law, $\Pr\{G_p(T_p(X)) < \alpha\} \leq \alpha$, and rejection by the larger bound happens no more often. The observed table belongs to H, so maximizing over H can only enlarge the region.

**Inner certificates.** To show that a law lies in the region, the program builds one with rational brackets for binomial roots and bounds the probability of a rejection event from below in whole-number arithmetic. If the outer bounds of a range are L and U and accepted laws give A and B from inside, the exact width lies between $B - A$ and $U - L$; $U - L \leq w$ confirms a width target w, and $B - A > w$ shows that more counts or isolates are needed to reach it.

#### T3.9 Population precision and the counts that reach it

As in T2.4, the program looks for the largest grouping in which every group share and every cumulative share at a retained boundary meets a population precision target, in percentage points. Outer and inner bounds on each range give an upper and a lower bound on its width, and the longest paths in the two resulting graphs bound the largest number of groups from both sides; the number is certified when they agree. To reach a target with additional counts, the program minimizes the cost of a question plus the largest remaining cost over all feasible answers. True answers keep the realized table, so the coverage event of P3 holds for adaptively chosen questions.

#### T3.10 What a model adds: likelihood and prior sensitivity

The bounds of this chapter need no model. A model can be added as a second step, to show what a chosen law and prior would imply for the same report: maximum likelihood of the reported event under independent sampling, a profile likelihood with the Wilks cutoff, and a Dirichlet prior weighted by the likelihood, reported with its effective sample size and Monte Carlo error. These results depend on the chosen model and are reported beside the exact bounds (Appendix C.10).

#### T3.11 The algebraic core of the proof in Lean

The algebraic core of the proof is checked in Lean. The file formal/P6Core.lean contains 29 declarations checked by Lean 4.29.1 with a pinned mathlib revision. They cover the feasible count rows, membership in the probability region, attainment of the ends, the increment condition and its strict relation to concavity, that is, each algebraic step of the endpoint theorem. The assembly over all compatible tables (Step 4) and the properties of the Clopper–Pearson limits rest on the written proof and on the certificate of T3.4. Only the standard axioms propext, Classical.choice and Quot.sound occur, with no admitted step, and formal/README.md maps each declaration to the step it checks.

### T4 Which counts to request and which to publish

When a report leaves a question open, a few more counts can settle it. Two situations differ. A reader who asks the data holder for counts does not know the answers in advance and needs a plan that works for every possible answer. A laboratory that holds the complete table knows the answers and needs the cheapest set of counts that lets its readers check its conclusions. This chapter gives exact conditions under which counts are needed and sufficient (P8–P10), the cheapest plan for a reader (P11), the cheapest report for a laboratory (P12), plans that request several counts at once, and the rule that names a single count.

**Setting.** The counts concern the same isolates as the report, every returned count is true, questions compare a sample share with a criterion, and costs are set by the user.

#### T4.1 Planning requests for counts (P8–P11)

Let $H$ be the nonempty set of compatible tables $h$ with sum $n$, $F_q = h_0 + \ldots + h_{q-1}$ and $T_q = n - F_q$. A policy asks for tail counts $T_q$ at permitted cuts $Q$, each with a positive rational cost $c_q$, and stops when every question has the same answer throughout the remaining set. Exact rational comparison turns $T_q/n < a$ into $T_q \leq \lceil na \rceil - 1$ and $T_q/n \leq a$ into $T_q \leq \lfloor na \rfloor$, so every open question has the form $F_q \geq r$ or its complement, with a whole number $1 \leq r \leq n$. Choosing questions of uneven cost to decide an answer is an established problem [14]; the results below give its exact form for MIC reports.

A report fixes each cumulative count between a lower and an upper limit, and a returned count fixes one of them. This simple form makes every later calculation exact.

**Proposition P8 (exact prefix representation and conditioning).** One reading of a report is a set of nondecreasing whole-number prefixes with $l_j \leq F_j \leq u_j$, $F_0 = 0$ and $F_K = n$. An order statistic of rank $s$ in category $c$ gives $F_c \leq s - 1$ and $F_{c+1} \geq s$, an observed minimum $c$ gives $F_c = 0$ and $F_{c+1} \geq 1$, an observed maximum $c$ gives $F_{c+1} = n$ and $F_c \leq n - 1$, and a returned count fixes one prefix. Forward maxima of the lower bounds and backward minima of the upper bounds make $l$ and $u$ coherent, and the reading is feasible exactly when $l_j \leq u_j$ everywhere: either sequence is then a chain of prefixes whose differences give a table. Conditioning on $F_q = a$ raises the lower bounds at and after $q$ to at least $a$ and lowers the upper bounds at and before $q$ to at most $a$, and coherent closure gives exactly the conditioned set, because these are precisely the consequences of monotonicity and equality.

Counts can settle the questions only if they tell apart every two tables with different answers.

**Proposition P9 (when a resolving policy exists).** A policy that settles every question exists if and only if no two tables $h$ and $h'$ in $H$ have different answer vectors but the same $F_q$ at every permitted $q$. Such a pair produces the same answers under every policy, which proves necessity; asking for every permitted count proves sufficiency. A fixed set of counts is sufficient exactly when it separates every pair of tables with opposite answers. For readings of the form of P8, a witness pair is found or excluded exactly by two linked systems of integer difference constraints, whose infeasibility is certified by a negative cycle.

Some counts cannot be avoided: if a question is open, its own count must be asked for by every plan.

**Proposition P10 (a count that every policy must request).** Suppose $F_q \geq r$ is open in one coherent box, so $l_q < r \leq u_q$. With $\text{clamp}(x, l, u) = \min(u, \max(l, x))$, set $A_j = \text{clamp}(r - 1, l_j, u_j)$ for $j \leq q$ and $A_j = \text{clamp}(r, l_j, u_j)$ for $j > q$, and let $B$ equal $A$ except $B_q = r$. Both sequences are feasible and nondecreasing, and they disagree on the question and on no other prefix. Every resolving policy must therefore ask for $F_q$, and its worst-case cost for this question alone is $c_q$. Every sufficient fixed plan contains each open target, so when all targets are permitted their summed cost is the minimum fixed cost.

A reader who asks adaptively, one count after another, needs far fewer counts than a fixed list: about $\log_2$ of the number of open questions instead of all of them.

**Proposition P11 (the cheapest ordered plan).** Assume one coherent box, a common whole-number boundary $r$ for all open questions and permitted target cuts. Let $T$ be their ordered cuts, $m = |T|$, and $L_q$ and $R_q$ the targets strictly before and after a cut $q$. The minimum worst-case cost is

$$W(\varnothing) = 0,\ W(T) = \text{min over } q \text{ in } Q \text{ with } \min T \le q \le \max T \text{ of } [c_q + \max\{W(L_q), W(R_q)\}].$$

**Proof.** Every open target $t$ has $l_t \le r - 1$ and $u_t \ge r$, and so has every cut between targets, so both answers $F_q < r$ and $F_q \ge r$ are feasible. For an answer $a < r$, the targets at or left of $q$ become false, and every target to the right stays open, because its lower bound becomes $\max(l_t, a) \le r - 1$ while its upper bound stays at least $r$; for $a \ge r$ the symmetric statement holds. The size of the answer leaves exactly the stated smaller problem, so following the recurrence achieves $W(T)$. For the lower bound, argue by induction on $m$. A question left of all remaining targets can be answered below $r$ and one right of them at or above $r$, both leaving every target open, so a finite policy must eventually ask inside the span of the targets, where both classes of answers are feasible and leave the smaller sets of the recurrence. The argument covers policies that use full count values.

The recurrence takes $O(m^2K)$ operations, independent of $n$. With unit costs, balanced search gives $W(T) \le \lceil \log_2(m + 1) \rceil$. For the reverse bound, build the $m + 1$ split patterns with $\text{clamp}(r - 1, l_j, u_j)$ before each split and $\text{clamp}(r, l_j, u_j)$ after it: all are feasible, any question has at most two answers on this family, and $d$ questions separate at most $2^d$ patterns. Hence $W(T) = \lceil \log_2(m + 1) \rceil$ exactly, whereas the smallest fixed set has $m$ counts. For unions of readings, different boundaries and answer-dependent costs, the program uses the same minimax recursion on exactly conditioned sets.

#### T4.2 Choosing the counts to publish (P12)

A laboratory that knows its whole table can do better still. However many conclusions it states with one criterion, such as "below 5%" at several concentrations, two counts are enough, under the conditions stated below, to let any reader check all of them.

Let $h^\star$ in $H$ be the laboratory's table, with cumulative counts $G_q$. A sufficient report is a set $S$ of permitted counts such that every table in $H$ that agrees with them gives the same answers as $h^\star$; its price is the sum of the costs $c_q$. This is an instance of certificate complexity [15], here solved exactly in the geometry of MIC reports.

**Proposition P12 (minimum report at a common decision boundary).** Assume one coherent box, a true $h^\star$ in it and open questions $F_t \ge r$, or their complements, at a common whole number $r$. Split their cuts into $L$, where $G_t < r$, and $U$, where $G_t \ge r$. If $L$ is nonempty, let $t_L = \max L$ and choose a cheapest permitted $q \ge t_L$ with $G_q < r$. If $U$ is nonempty, let $t_U = \min U$ and choose a cheapest permitted $q \le t_U$ with $G_q \ge r$. These choices form a minimum-cost sufficient report. When every target cut is permitted, at most two counts are needed, however many targets there are.

**Proof.** After disclosed equalities $F_q = G_q$, monotone closure makes the upper bound at $t$ the minimum of its original value and the disclosed values with $q \ge t$, and the lower bound the maximum of its original value and the disclosed values with $q \le t$. Because $t_L$ was open, an upper bound below $r$ there needs a disclosed $q \ge t_L$ with $G_q < r$, and that single count settles every question in $L$. The symmetric argument at $t_U$ settles $U$ and shows that a qualifying count is necessary. The two candidate sets are disjoint, because their values lie on opposite sides of $r$, so every sufficient report pays at least the sum of their separate minimum prices, and the two minimizers reach this bound.

Under the setting of P10–P12, with unit costs and all target cuts permitted, the three tasks have three exact answers: a fixed list needs $m$ counts, an adaptive plan $\lceil \log_2(m + 1) \rceil$, and a report chosen by the laboratory zero, one or two. With unit costs, removing counts one by one while the report stays sufficient also reaches the minimum, because the counts on one side are nested; with unequal costs it need not. In a ten-isolate example with costs 1, 10 and 10 for three counts that each settle the question, deletion keeps a count of cost 10 and P12 selects the count of cost 1. For other settings the program examines subsets in order of increasing cost, so the first sufficient subset is the cheapest. The recipient checks a report from the summaries and the published counts alone, and the standalone report_verifier.py does so with the Python standard library only.

#### T4.3 Requesting several counts at once

A request often costs more than the counts it asks for: an e-mail, a meeting, a wait. With a cost $\rho$ per request round, it can pay to ask for several counts at once.

A permitted batch B returns all its counts at once at cost $\rho$ plus the sum of $c_q$ over B. Let $V(H) = 0$ when every question is settled, and otherwise the minimum over nonempty batches of the batch cost plus the largest $V(H_a)$ over jointly feasible answers a.

**Proof of the recurrence.** Every successful policy has a first batch, and its largest continuation cost is at least the optimum for each answer; minimizing these lower bounds gives the recurrence, and attaching optimal child policies to a minimizing batch achieves it. Each informative answer fixes a count that was open before, so the recursion ends.

In one coherent box with a common boundary $r$ and all target cuts permitted, a batch of $b$ target counts splits the $m - b$ remaining targets into $b + 1$ gaps, and the worst gap holds $\lceil (m - b)/(b + 1) \rceil$ targets. A family of tables whose prefixes equal $r - 1$ before one transition and $r$ after it shows that no plan does better, so with unit costs per count

$$C(0) = 0, \; C(m) = \text{min over } b \text{ of } [\rho + b + C(\lceil (m - b)/(b + 1) \rceil)],$$

the recurrence of search in rounds [36]. In the ten-isolate example of Appendix C.7, with three open questions, a round cost of two and one unit per count, asking for all three counts together costs five units, against six for one count per round.

#### T4.4 Scenarios from a chosen criterion or reference

Beside the exact bounds, the program can describe one distribution chosen by a stated criterion: the maximum-entropy distribution over the continuous relaxation of the report, fitted by a log-barrier Newton method and accepted when the Frank–Wolfe gap is at most $10^{-9}$, or the forward Kullback–Leibler projection of a supplied reference. A Wasserstein radius around a reference gives bounds under an assumed distance. These scenarios depend on the chosen criterion and are reported beside the exact bounds (Appendix C.10).

#### T4.5 Returned counts given as ranges, and certified remaining cost

An answer may come as a range ("fewer than five isolates") or a rounded percentage. A range of tail counts $a \le n - F_j \le b$ is the prefix condition $n - b \le F_j \le n - a$, so the calculations of this chapter apply unchanged. A rounded percentage stands for every whole count that rounds to it under the stated rule: 12% of 200 gives 23 and 24 when ties round up, and 23, 24 and 25 when ties round to even. If returned answers conflict with the summaries, the program removes answers one at a time while the conflict remains and shows the user the smallest conflicting set.

Before a search ends, the program can already prove a lower bound on the remaining cost. Two feasible tables with opposite answers must be separated by some question, so every correct policy pays at least $\rho$ plus the cheapest cut that separates them; any sufficient policy gives an upper bound, and equal bounds prove the cost.

#### T4.6 The single count to request

For one open category, the result view names one count to request (Appendix A.6). The candidate counts are ranked by five criteria, each used only to separate counts that are equal on the ones before:

1. the guaranteed narrowing of the category bound, the worst case over the possible values of the count, per unit cost, and then in absolute terms;
2. the narrowing averaged over the possible values, per unit cost;
3. nearness of the cut to the nearer boundary of the category, in category boundaries;
4. nearness of the cut to the median;
5. the lower cut.

The first two criteria are exact calculations with the closure of T2.3. The next two use two facts about MIC data: the count next to a category carries the most information about it, and MIC distributions hold most of their isolates near the median.

The rule was chosen on 545 development cohorts from public surveillance data and evaluated on 601 confirmation cohorts that were not examined before (protocol evaluation/protocols/NEXT_COUNT.md); Appendix D.11 gives the results.

### T5 Calibration for a new study unit

Surveillance is often organized in units: farms, slaughter plants, states or years. Isolates from one unit can be related, and for such collections calibration takes the place of the population bounds of T3, which are built for independent isolates. Calibration answers its own question: given the MIC50 and MIC90 of a new unit, where do its shares lie? It learns from the complete tables of comparable units how far such summaries can be from the truth and widens the bounds of the new unit by just that much. If the new unit varies like the calibration units, the bounds hold with a stated probability. This chapter states the guarantee, shows how it was applied to NARMS and FSIS data, and proves that true counts added later keep it.

**Setting.** Study units are exchangeable: the calibration units and the new unit are equally likely to appear in any order. The reference distribution, the score, the panel and the family of target shares are fixed in a manifest before calibration, and the manifest is checked when it is applied.

**The score and the guarantee.** For a unit, the score is the smallest transport radius around the reference, projected onto the unit's summaries, that contains every recorded tail share of the unit, with distances measured on the $\log_2$ dilution scale. A unit's score is the maximum over its drugs. With $m$ calibration scores, the program takes the $k$-th smallest, $k = \lceil (m + 1)(1 - \alpha) \rceil$, as the radius for the new unit. By exchangeability, the new unit's score is at most this radius with probability at least $k/(m + 1)$, and then every tail share of the unit lies in its calibrated interval. This is the split-conformal rank argument [16].

#### T5.1 Strict application without target-histogram preprocessing

Calibration uses each unit's complete denominator and an independently documented panel, so that neither depends on the table being evaluated. The EBI source records measurement values and signs but no documented panel grid, so its 871 cohorts were not used; the NARMS and FSIS data below have documented panels.

#### T5.2 NARMS application with documented panels

The FDA retail-meat data contain 985 eligible *Salmonella enterica* isolates from 2021, each with fourteen MIC results. The Sensititre plate CMV5AGNF used in 2020–2021 [37, 38] establishes every tested level. Linked collection streams were merged and blocks with fewer than twenty isolates excluded, leaving nineteen state blocks and 970 isolates, which a fixed hash assigned to training (four blocks, 125 isolates), calibration (nine, 507) and testing (six, 338).

Each cohort's projection uses only n, the ceiling MIC50 and MIC90 and the same-drug reference, and the ninth of nine block scores gives the radius 1.0909094810 and a level of 9/10. An independent transportation linear program agrees with all 126 calibration scores within $5.25 \times 10^{-7}$, below the specified tolerance of $2 \times 10^{-6}$.

#### T5.3 References and transport scales learned from training units

Drugs differ in how far their summaries can be from the truth. Learning a scale for each drug from separate training units lets one calibrated radius serve all drugs, with narrower intervals where a drug is predictable.

For panel d, the training reference $p_d$ pools the complete training tables. For each training unit u, the reference from all other training units gives the critical radius $r_{u,d}$, and the scale is $s_d = \max(\max_u r_{u,d}, h_d/n_{min,d})$, where $h_d$ is the smallest positive $\log_2$ gap between panel values and $n_{min,d}$ the smallest training sample size; the floor keeps the scale positive. For calibration unit i, $S_i = \max_d(r_{i,d}/s_d)$, the calibrated value is $q = S_{(k)}$, and panel d uses the radius $q\, s_d$. The event that every panel's radius is at most $q\, s_d$ is exactly $S_{new} \le q$, so the rank guarantee $k/(m + 1)$ holds for all drugs together, with no assumption of independence between drugs. Training outcomes choose $p_d$ and $s_d$ only and calibration outcomes q only. The construction follows normalized conformal scoring [39].

#### T5.4 Marginal validity, conditional assurance and test precision

Three numbers answer three questions. The rank level $k/(m + 1)$ is the probability, over calibration and the new unit together, that the new unit is covered. A tolerance rank answers how often the calibration itself is good: under independent units, the smallest $k \le m$ with $P\{\text{Binomial}(m, p) \le k - 1\} \ge 1 - \delta$ gives a rule that covers a share at least p of future units with probability at least $1 - \delta$ over calibration [17]; with the maximum score this needs at least $\lceil \log(\delta)/\log(p) \rceil$ units. A held-out test answers how precisely coverage was measured: with s successes among N independent test units, the one-sided Clopper–Pearson lower bound is the $\delta$ quantile of $\text{Beta}(s, N - s + 1)$, and $\delta^{1/N}$ when every unit succeeds. Targets of 90%, 95% and 99% at 95% confidence therefore need at least 29, 59 and 299 test units without failure.

#### T5.5 Truthful returned counts and the calibrated event

After a unit is calibrated, its laboratory may return some true counts. The question is how to add them without losing the calibrated guarantee. The answer is to keep the original calibrated intervals and intersect them with what the counts establish; T5.7 shows that a seemingly natural alternative fails.

Let $h^\star$ be the unknown table of the same n isolates on a fixed panel, and $H_0$ the union of the declared readings, so $h^\star$ belongs to $H_0$ under a correct report. For each declared tail functional $T_j$, let $B_j = [L_j, U_j]$ be the calibrated band. The calibration guarantees the event

$$E = \{T_j(h^\star) \in B_j \text{ for every } j \text{ in } J\}, \text{ with } P(E) \ge 1 - \alpha,$$

in the original scope, marginally over a new exchangeable unit. The event concerns the tail shares. It does not assert that $h^\star/n$ lies in the transport set from which the bands were computed, because different tails can be reached by different distributions in that set; envelopes and their originating sets are distinct objects [8], and the update below works with interval-valued information in the spirit of [18]. The set of tables consistent with the bands is

$$R_0 = \{h \text{ in } H_0: L_j \le T_j(h) \le U_j \text{ for every } j \text{ in } J\}.$$

At round t a count $g_t$ is chosen, possibly depending on everything seen so far, and its true value $a_t = g_t(h^\star)$ is returned. Let $H_t = \{h \text{ in } H_0: g_s(h) = a_s \text{ for } s \le t\}$ and $R_t = R_0 \cap H_t$. The counts concern the same n, panel, targets and summaries.

#### T5.6 Validity and information order

**Theorem 1 (truthful refinement of a simultaneous band event).** On E, $h^\star$ belongs to $R_t$ for every t. Consequently the intervals $I_{j,t} = [\min T_j(h), \max T_j(h)]$ over h in $R_t$ contain their true values simultaneously over all j and all rounds, and

$$P(T_j(h^\star) \in I_{j,t} \text{ for every } t \text{ and } j) \ge 1 - \alpha,$$

also at a stopping round chosen from the data.

**Proof.** On E, all band inequalities hold at $h^\star$, a correct report puts $h^\star$ in $H_0$, and every true count equality holds at $h^\star$. Thus $h^\star$ belongs to the intersection for every sequence of questions and every t, on the same event E. Taking the probability of this implication proves the result. No independence between the questions and the bands is needed, and exact information spends no additional error probability.

**Corollary 1 (nesting and conflicts).** $R_{t+1}$ is a subset of $R_t$, so the intervals never widen. A target whose own count is returned becomes exact. If $H_t$ is empty, the summaries and the counts disagree; if $H_t$ is nonempty but $R_t$ is empty, the counts disagree with the calibrated bands, which shows that E failed for this unit, and the program reports it as such while the sample bounds stay available. The same holds when a count is returned as a range or as a rounded percentage, read as every count that rounds to it.

**Theorem 2 (pointwise update).** Let $S_{j,t}$ be the exact sample interval of $T_j$ over $H_t$. Then $C_{j,t} = B_j \cap S_{j,t}$ keeps the simultaneous coverage through adaptive rounds, $I_{j,t}$ is a subset of $C_{j,t}$, and every end of $I_{j,t}$ is reached by a table when $R_t$ is nonempty.

**Proof.** On E both $B_j$ and $S_{j,t}$ contain $T_j(h^\star)$, hence so does their intersection. Every h in $R_t$ satisfies both conditions, which gives the inclusion, and a finite nonempty set of tables attains its minima and maxima.

#### T5.7 Counterexamples to fixed-ball restriction

A natural alternative is to keep the transport ball from which the bands were computed and restrict it by the new count. This can exclude the true value, even when the original bands contain it.

Take three recorded categories at $\log_2$ coordinates 0, 1 and 2, $n = 4$, MIC50 in category 2 and MIC90 in category 3. With $F_1 = h_1$ and $F_2 = h_1 + h_2$, the summaries allow exactly the prefix vectors (0, 2), (0, 3), (1, 2) and (1, 3). Take the reference $q = (0, 2, 2)/4$ and radius $r = 1/4$. In prefix coordinates the ball satisfies $F_1 + |F_2 - 2| \le 1$, with projections $F_1$ in [0, 1] and $F_2$ in [2, 3]. The true table $h^\star = (1, 2, 1)$ has prefixes (1, 3): both tail truths are covered, yet the transport distance from $h^\star/4$ to q is $1/2 > r$. Now return the true count $F_1 = 1$. Restricting the ball spends the whole transport budget on the first coordinate and forces $F_2 = 2$, excluding the true $F_2 = 3$. Keeping the original bands and adding the count keeps it (Table T5.1, Figure TA3).

Table T5.1. The four-isolate counterexample.

| Recorded target | Truth | Original band | Ball restricted after $F_1 = 1$ | Bands kept, count added |
| --- | --- | --- | --- | --- |
| Tail after category 1 | 3/4 | [3/4, 1] | [3/4, 3/4] | [3/4, 3/4] |
| Tail after category 2 | 1/4 | [1/4, 1/2] | [1/2, 1/2] | [1/4, 1/2] |

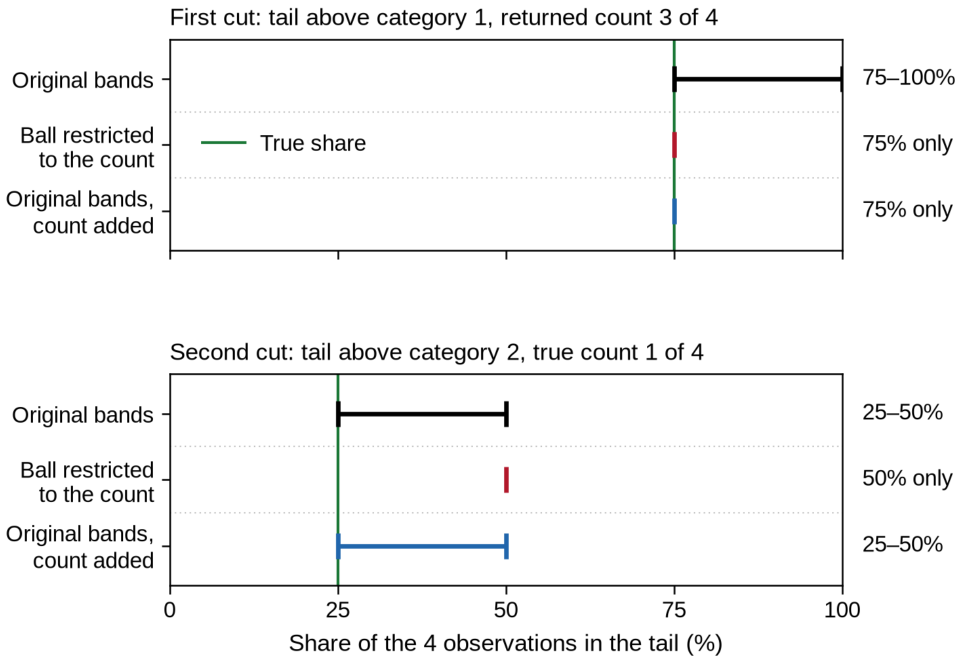


*Figure TA3. Four-observation counterexample from T5.7. The green lines are the two true recorded-tail fractions; black marks the original bands, red the fixed ball restricted to the supplied count, and blue the original bands with the count added. Original marginal bands contain both truths although the true histogram lies outside the tail-calibrated transport ball. After the first tail count is supplied, restricting that ball incorrectly excludes the second truth; keeping the original bands and adding the count retains it. Values are exact constructed fractions, not measured empirical coverage.*

This is also a conformal counterexample. If calibration and target units all have this table, every score equals 1/4, the bands cover with probability one, and restriction of the ball after the first count misses the second target with probability one. A second example has $n = 6$, $q = (3, 2, 1)/6$, $h^\star = (4, 0, 2)$, MIC50 in category 1, MIC90 in category 3 and $r = 1/6$: the bands [3, 4] and [4, 5] cover the true prefixes (4, 4), $F_1 = 4$ forces $F_2 = 5$ in the restricted ball, and the band update keeps $F_2$ in [4, 5]. When calibration guarantees membership of the whole table in the ball, a stronger event, restricting the ball is valid.

#### T5.8 Exact clipping in the supported prefix geometry

For one reading of a report, the update of Theorem 2 is simply clipping: the count interval is cut to the calibrated band.

A reading of the form of P8 is a box $l_j \le F_j \le u_j$ with $0 = F_0 \le \ldots \le F_K = n$. Convert the bands to whole-number prefix bounds $a_j$ and $b_j$, extended to all cuts by monotone propagation.

**Lemma 1 (coordinate bounds of a monotone box).** For nondecreasing whole-number sequences $d \le e$, the monotone vectors with $d \le F \le e$ have coordinate bounds exactly $[d_j, e_j]$, with d and e as witnesses. Intersecting coherent boxes takes the coordinatewise maximum of the lower and minimum of the upper bounds.

**Theorem 3 (when lifting equals clipping).** For one reading whose set $H_t$ meets the band region, the interval of Theorem 1 at every banded target equals the exact count interval clipped to the whole-number band.

**Proof.** Apply Lemma 1 to $d_j = \max(l_{j,t}, a_j)$ and $e_j = \min(u_{j,t}, b_j)$. These sequences are nondecreasing and define the intersection exactly, and at a banded target their values are the clipped ends.

**Corollary 2 (several readings).** The same holds for the envelope of several readings if every reading meets the band region and the counts agree with it. Counts agreeing with a reading move its lower bound only up to the largest observed value on its left and its upper bound only down to the smallest on its right, so every reading keeps meeting the band region, and the minimum over readings of $\max(a, l_{v,t})$ equals max(a, minimum over readings of $l_{v,t}$), and likewise for the upper ends.

#### T5.9 A valid special case of reprojection

Recentering the ball after the counts, instead of keeping it fixed, is safe in one exact geometry.

**Theorem 4 (nonexpansive reprojection for one prefix reading).** Let the original set be the one-dimensional Wasserstein ball about $q$ intersected with one prefix box, $H_t$ the box conditioned on the true counts with bounds $l_t$ and $u_t$, and $C_t$ the coordinate clamp, whose j-th coordinate is $\min(u_{j,t}, \max(l_{j,t}, z_j))$. $C_t$ maps monotone vectors into $H_t$ and does not increase the transport distance $W_1(p, q) = \Sigma_j w_j |F_j(p) - F_j(q)|/n$, where $w_j > 0$ are the spacings of the panel. Hence the ball of the same radius around $C_t(q)$, intersected with $H_t$, keeps every original marginal truth consistent with $H_t$.

**Proof.** Clamping to ordered sequences keeps monotonicity, and $|\text{clamp}(z) - \text{clamp}(w)| \le |z - w|$ in each coordinate, summed with positive weights, gives nonexpansiveness. For a value $v$ in an original band, convexity gives a witness $z$ with that coordinate; if a table in $R_t$ has that coordinate, $v$ lies within the new bounds and is unchanged by clamping, so $C_t(z)$ is a witness within the radius of $C_t(q)$. The clamp is also the exact Wasserstein projection of $q$ onto $H_t$.

The reprojected intervals contain those of the band update and need not stay inside the original bands, so the program uses the band update of Theorem 2.

#### T5.10 Integer endpoints and numerical scope

For an exact band $[L, U]$, the admissible counts run from $\lceil nL \rceil$ to $\lfloor nU \rfloor$, which removes only impossible fractional counts. Floating-point ends can fall on the wrong side of a whole number, so count ends are first widened by $\varepsilon_n = \max(10^{-7}, 8n\varepsilon)$, with $\varepsilon$ the machine precision; the original ends are reported beside the widened ones. For the population bounds of T3 under independent sampling, the true count stays among the compatible counts after every true count, so its Clopper–Pearson interval stays in the union through adaptive questions.

### T6 Materials and evaluation protocols

The program was evaluated on three kinds of material, each answering its own question. Published reports test whether the program reads real sources correctly. Public surveillance tables, deliberately shortened to MIC50 and MIC90, test the calculations against counts that are known. Finite mathematical cases test the stated identities exactly. Every input and script is in the evaluation folder of the repository, and evaluation/README.md gives the commands.

### T7 Results and sensitivity analyses

This chapter keeps three records: the comparison with independent probability-box software, the annual pneumococcal counts behind Appendix C.2, and the fixed validation studies whose results are stated only here. Percentage points are abbreviated pp.

#### T7.1 External probability-box comparison

MIC-50-90, an independent monotone-distribution baseline and the unmodified PBA-for-Python 0.90.4 [7] received the same reports with n = 2–12 on the point panel 1, 2, 4 and 8, covering 1815 distinct tables. All three agreed with exhaustive enumeration on all 8800 feasibility decisions (1962 feasible, 6838 incompatible reports recognized) and on all 17,658 tail intervals, the largest difference being $1.11 \times 10^{-16}$ for the probability-box software and zero for the others. All 35,316 witness tables passed their checks, and of 15,732 feasible updates by a count, 5280 narrowed an interval and none widened one. The comparison tests agreement on the same information. Records: evaluation/results/pba_comparison/.

#### T7.2 Annual pneumococcal counts and reporting precision

All fifteen annual rows of de Miguel et al. [40] give three groups by subtraction, and an independent calculation agrees on all 45 group counts (Table T7.1). The 2016, 2018 and 2021 collections share MIC50/MIC90 = 0.023/0.5 mg/L, while 19.64%, 18.10% and 29.19% of their isolates lie between 0.06 and 2 mg/L: the same summaries hide different distributions. For 2018, the first count alone bounds the middle group at 0–24.38%; adding the count above 2 mg/L narrows it to 14.47–22.20% and the top group to 0.90–3.88%, so three groups instead of two meet a ten-point population precision.

Table T7.1. Annual penicillin counts of invasive pneumococci, Madrid. Concentrations in mg/L.

| Year | n | ≤0.06 | >0.06 to 2 | >2 | Middle share, % |
|:---|---:|---:|---:|---:|---:|
| 2007 | 539 | 403 | 123 | 13 | 22.82 |
| 2008 | 710 | 537 | 167 | 6 | 23.52 |
| 2009 | 730 | 556 | 169 | 5 | 23.15 |
| 2010 | 482 | 340 | 132 | 10 | 27.39 |
| 2011 | 466 | 343 | 122 | 1 | 26.18 |
| 2012 | 366 | 267 | 92 | 7 | 25.14 |
| 2013 | 331 | 223 | 97 | 11 | 29.31 |
| 2014 | 394 | 288 | 84 | 22 | 21.32 |
| 2015 | 468 | 343 | 107 | 18 | 22.86 |
| 2016 | 504 | 396 | 99 | 9 | 19.64 |
| 2017 | 548 | 454 | 78 | 16 | 14.23 |
| 2018 | 591 | 472 | 107 | 12 | 18.10 |
| 2019 | 633 | 508 | 118 | 7 | 18.64 |
| 2020 | 210 | 165 | 41 | 4 | 19.52 |

| Year | n | ≤0.06 | >0.06 to 2 | >2 | Middle share, % |
|:---|---:|---:|---:|---:|---:|
| 2021 | 161 | 112 | 47 | 2 | 29.19 |
| Total | 7133 | 5407 | 1583 | 143 | |

#### T7.3 Additional fixed validation

A larger simulation, fixed in advance, compared the program with twenty methods in 44 configurations of 10,000 cohorts each, four reports and two families of targets; all 70,400,000 outcomes were checked independently (Appendix D.6). Training, method selection and the final comparison used separate random streams, and nothing was retuned after the final cohorts were drawn.

**Conservatism.** For a fixed family, the coverage above the nominal level splits exactly into the discreteness of the binomial, the overlap of the ranges and the information removed by the report; this identity was checked by exact enumeration of 151,296 tables in 96 cases. For a uniform population with $n = 30$ and $K = 4$ at 95%, complete counts cover all ranges with probability 97.525803%, with 2.069849 pp from discreteness and 0.455953 pp from overlap, and the report with only MIC50, MIC90 and range adds 2.082508 pp.

**Clustered collections.** The 32 configurations with Dirichlet–multinomial clusters show where the population bounds of T3 apply. Bounds for independent isolates covered 94.611% of cohorts for tails and 94.540% for all ranges, with the lowest configuration at 68.65% and 24 of 96 cells below 95%. Bounds built for clusters covered them: Wilson intervals with a design effect estimated from training data covered 99.631% and 99.207% at mean widths of 46.387 and 53.677 pp, and Hoeffding bounds for independent clusters of known size covered 100% at 77.395 and 81.704 pp. Collections organized in clusters are therefore described by calibration for a new study unit (T5) or by a cluster-aware construction.

**Calendar and jurisdiction studies.** These studies test calibration when the new units come from another year or place. The fixed calendar study had 144 tasks; 66 were evaluated, and the eligibility rules ended 58 at calibration and twenty at preparation. The covered fraction reached the requested level in 46 of the 66 tasks. In the retail *Enterococcus* split 2018/2019/2020, the uniform reference covered 12 of 14 units and the trained reference 3 of 14 at a nominal 90%, so a reference learned in one year carries over to another only as far as the years resemble each other. In the comparison of six jurisdictions, both references covered 6 of 6 units at 90%. With units taken as independent, the 95% binomial intervals for 3 of 14, 8 of 13 and 6 of 6 are 4.66–50.80%, 31.58–86.14% and 54.07–100%.

### T8 Independent mathematical and numerical checks

Table T8.1 lists the independent checks. None failed. Their denominators count mathematical cases and endpoint queries, not isolates or studies.

Table T8.1. Independent checks.

| Check | Domain | Result |
|:---|:---|:---|
| Count extrema and P5 witnesses | $n$ = 1–6, $K$ = 2–4 | 268 reports, 1182 witness rows and 2086 range ends agree; 154 summary-only reports accepted or refused as enumeration requires |
| Added count conditions | 160 seeded reports, $K \leq 5$ | 720 objective pairs agree |

| Check | Domain | Result |
| --- | --- | --- |
| Population projections | n = 1–5, K = 2–4, two readings | 2832 projection pairs; largest difference $2.001 \times 10^{-12}$ |
| Interrupted population work | the same domain, zero search budget | 1416 pairs keep a valid outer result |
| Probability witnesses | full probability constraints | 267 queries, 222 witnesses and 747 range checks |
| P6 witness tables | the 144 controlled reports of Appendix D.4 | all ends agree; largest difference $1.001 \times 10^{-10}$ pp |
| Probability-box comparison | n = 2–12 (T7.1) | 8800 feasibility decisions and 17,658 intervals agree |
| Sufficient reporting | finite cases | 5016 cases agree |
| Request plans | finite cases | 2400 tasks and 8828 paths agree |

The coverage results rest on the written proofs of T3–T5; the numerical checks test their implementation at specified arguments.

### References

Numbering is local to this Technical Archive.


[1] Brookshire WC, Ballard LD, Langston VC, Park JY, Seo KS. Staphylococcal skin infection isolates from dogs without recent antibiotic exposure are 100% susceptible to clindamycin. Front Vet Sci 2025;11:1512582. https://doi.org/10.3389/fvets.2024.1512582.

[2] Mazloom R, Jaberi-Douraki M, Comer JR, Volkova V. Potential Information Loss Due to Categorization of Minimum Inhibitory Concentration Frequency Distributions. Foodborne Pathog Dis 2018;15:44-54. https://doi.org/10.1089/fpd.2017.2301.

[3] Turnidge J, Kahlmeter G, Kronvall G. Statistical characterisation of bacterial wild-type MIC value distributions and the determination of epidemiological cut-off values. Clin Microbiol Infect 2006;12:418-25. https://doi.org/10.1111/j.1469-0691.2006.01377.x.

[4] Aerts M, Teng KT, Jaspers S, Sanchez JA. A multicategory logit model detecting temporal changes in antimicrobial resistance. PLoS ONE 2022;17:e0277866. https://doi.org/10.1371/journal.pone.0277866.

[5] Zhang M, Wang C, O’Connor A. A hierarchical Bayesian latent class mixture model with censorship for detection of linear temporal changes in antibiotic resistance. PLoS ONE 2020;15:e0220427. https://doi.org/10.1371/journal.pone.0220427.

[6] Jaspers S, Aerts M, Verbeke G, Beloeil PA. A new semi-parametric mixture model for interval censored data, with applications in the field of antimicrobial resistance. Comput Stat Data Anal 2014;71:30-42. https://doi.org/10.1016/j.csda.2013.01.024.

[7] Gray N, Ferson S, De Angelis M, Gray A, Baumont de Oliveira F. Probability bounds analysis for Python. Softw Impacts 2022;12:100246. https://doi.org/10.1016/j.simpa.2022.100246.

[8] Ferson S, Kreinovich V, Ginzburg L, Myers DS, Sentz K. Constructing Probability Boxes and Dempster-Shafer Structures. SAND2002-4015. Albuquerque, NM: Sandia National Laboratories; 2003. https://doi.org/10.2172/809606.

[9] Micchelli CA, Rivlin TJ. A Survey of Optimal Recovery. In: Micchelli CA, Rivlin TJ, editors. Optimal Estimation in Approximation Theory, New York: Plenum Press; 1977, p. 1-54. https://doi.org/10.1007/978-1-4684-2388-4_1.

[10] Imbens GW, Manski CF. Confidence Intervals for Partially Identified Parameters. Econometrica 2004;72:1845-57. https://doi.org/10.1111/j.1468-0262.2004.00555.x.

[11] Clopper CJ, Pearson ES. The use of confidence or fiducial limits illustrated in the case of the binomial. Biometrika 1934;26:404-13. https://doi.org/10.1093/biomet/26.4.404.

[12] Westfall PH, Young SS. *p* Value Adjustments for Multiple Tests in Multivariate Binomial Models. J Am Stat Assoc 1989;84:780-6. https://doi.org/10.1080/01621459.1989.10478837.

[13] Weine E, McPeek MS, Abney M. Application of Equal Local Levels to Improve Q-Q Plot Testing Bands with R Package qqconf. J Stat Softw 2023;106:1-31. https://doi.org/10.18637/jss.v106.i10.

[14] Cicalese F, Laber E, Saettler AM. Diagnosis determination: decision trees optimizing simultaneously worst and expected testing cost. Proc Mach Learn Res 2014;32:414-22. https://proceedings.mlr.press/v32/cicalese14.html.

[15] Grossman T, Komargodski I, Naor M. Instance Complexity and Unlabeled Certificates in the Decision Tree Model. In: Vidick T, editor. 11th Innovations in Theoretical Computer Science Conference (ITCS 2020), vol. 151, Dagstuhl, Germany: Schloss Dagstuhl – Leibniz-Zentrum für Informatik; 2020, p. 56:1-56:38. https://doi.org/10.4230/LIPIcs.ITCS.2020.56.

[16] Angelopoulos AN, Bates S. Conformal Prediction: A Gentle Introduction. Found Trends Mach Learn 2023;16:494-591. https://doi.org/10.1561/2200000101.

[17] Vovk V. Conditional Validity of Inductive Conformal Predictors. Proc Mach Learn Res 2012;25:475-90. https://proceedings.mlr.press/v25/vovk12.html.

[18] Liu W, de Paula Á, Tamer E. Prediction Sets and Conformal Inference with Interval Outcomes. arXiv:2501.10117v5 [Preprint]. 2026. https://doi.org/10.48550/arXiv.2501.10117.

[19] Berends MS, Luz CF, Friedrich AW, Sinha BNM, Albers CJ, Glasner C. AMR: An R Package for Working with Antimicrobial Resistance Data. J Stat Softw 2022;104:1-31. https://doi.org/10.18637/jss.v104.i03.

[20] Gerada A. MIC: Analysis of Antimicrobial Minimum Inhibitory Concentration Data. Version 2.0.1 [software]. CRAN; 2026. https://doi.org/10.32614/CRAN.package.MIC.

[21] McGrath S, Zhao X, Steele R, Thombs BD, Benedetti A, DEPRESsion Screening Data (DEPRESSD) Collaboration. Estimating the sample mean and standard deviation from commonly reported quantiles in meta-analysis. Stat Methods Med Res 2020;29:2520-37. https://doi.org/10.1177/0962280219889080.

[22] McGrath S, Zhao X, Katzenschlager S, Ozturk O, Steele R, Benedetti A. metamedian: Meta-Analysis of Medians. Version 1.2.2 [software]. CRAN; 2026. https://doi.org/10.32614/CRAN.package.metamedian.

[23] McGrath S, Zhao X, Ozturk O, Katzenschlager S, Steele R, Benedetti A. metamedian: An R package for meta-analyzing studies reporting medians. Res Synth Methods 2024;15:332-46. https://doi.org/10.1002/jrsm.1686.

[24] Prendergast LA, Dedduwakumara S, Staudte RG. rquest: An R package for hypothesis tests and confidence intervals for quantiles and summary measures based on quantiles. arXiv:2410.11093v1 [Preprint]. 2024. https://doi.org/10.48550/arXiv.2410.11093.

[25] Dedduwakumara S, Prendergast L, Staudte R. rquest: Hypothesis Tests for Quantiles and Quantile-Based Measures. Version 1.1.0 [software]. CRAN; 2026. https://doi.org/10.32614/CRAN.package.rquest.

[26] Fulkerson DR, Gross OA. Incidence matrices and interval graphs. Pac J Math 1965;15:835-55. https://doi.org/10.2140/pjm.1965.15.835.

[27] Dechter R, Meiri I, Pearl J. Temporal constraint networks. Artif Intell 1991;49:61-95. https://doi.org/10.1016/0004-3702(91)90006-6.

[28] Zhao Y. Graph Theory and Additive Combinatorics: Exploring Structure and Randomness. Cambridge: Cambridge University Press; 2023. https://doi.org/10.1017/9781009310956.

[29] Škulj D. A complete characterization of normal cones and extreme points for p-boxes. Fuzzy Sets Syst 2023;466:108450. https://doi.org/10.1016/j.fss.2022.12.006.

[30] Chafaï D, Concordet D. Confidence Regions for the Multinomial Parameter With Small Sample Size. J Am Stat Assoc 2009;104:1071-9. https://doi.org/10.1198/jasa.2009.tm08152.

[31] Malloy ML, Tripathy A, Nowak RD. Optimal Confidence Sets for the Multinomial Parameter. In: 2021 IEEE International Symposium on Information Theory (ISIT), IEEE; 2021, p. 2173-8. https://doi.org/10.1109/ISIT45174.2021.9517964.

[32] Lin H, Chen B, Li M, Pimentel-Alarcón D, Malloy ML. Exact Minimum-Volume Confidence Set Intersection for Multinomial Outcomes. arXiv:2601.18145v1 [Preprint]. 2026. https://doi.org/10.48550/arXiv.2601.18145.

[33] Askitis D. Logarithmic concavity of the inverse incomplete beta function with respect to the first parameter. Math Scand 2021;127:111-30. https://doi.org/10.7146/math.scand.a-121924.

[34] Zaffalon M. Exact credal treatment of missing data. J Stat Plan Inference 2002;105:105-22. https://doi.org/10.1016/S0378-3758(01)00206-3.

[35] Hunter D. An upper bound for the probability of a union. J Appl Probab 1976;13:597-603. https://doi.org/10.2307/3212481.

[36] Brânzei S, Paparas D, Recker N. Searching, Sorting, and Cake Cutting in Rounds. arXiv:2012.00738v5 [Preprint]. 2023. https://doi.org/10.48550/arXiv.2012.00738.

[37] Ge B, Mukherjee S, Li C, Harrison LB, Hsu CH, Tran TT, et al. Genomic analysis of azithromycin-resistant *Salmonella* from food animals at slaughter and processing, and retail meats, 2011–2021, United States. Microbiol Spectr 2024;12:e03485-23. https://doi.org/10.1128/spectrum.03485-23.

[38] Thermo Fisher Scientific. U.S. AST plate guide: Thermo Scientific Sensititre System for antimicrobial susceptibility testing. LT2379C. 2024. https://documents.thermofisher.com/TFS-Assets/MBD/brochures/Sensititre-PlateGuide-US.pdf [accessed 26 September 2026].

[39] Bellotti A. Constructing normalized nonconformity measures based on maximizing predictive efficiency. Proc Mach Learn Res 2020;128:41-54. https://proceedings.mlr.press/v128/bellotti20a.html.

[40] de Miguel S, Pérez-Abeledo M, Ramos B, García L, Arce A, Martínez-Arce R, et al. Evolution of Antimicrobial Susceptibility to Penicillin in Invasive Strains of *Streptococcus pneumoniae* during 2007–2021 in Madrid, Spain. Antibiotics 2023;12:289. https://doi.org/10.3390/antibiotics12020289.
