## Supplementary Table S1. Software verification record for "MIC-50-90: A Python package for bounding MIC distributions from incomplete susceptibility reports"

### Software verification record. MIC-50-90 2.0.0

The table supplements Table 3 of the article, and numbered citations refer to its bibliography. The 5%, 10% and 20% share criteria are illustrative. Every check that runs the program used the installed MIC-50-90 2.0.0 wheel on the Helios cluster, and the evaluations keep their original designs and denominators. Population bounds are for isolates sampled independently from one population.

| What was checked | Data | Method | Result and scope |
| --- | --- | --- | --- |
| Controlled reports | 144 controlled reports; 15 scaling probes | Independent enumeration and compatible tables that reach the bounds | Reference bounds agreed in 144/144 reports; the P6 shape check issued 142 certificates and the direct check handled the other two. All 15 scaling probes were confirmed. |
| Package verification | Installed 2.0.0 wheel on Linux; Python 3.11.5, NumPy 2.3.5, SciPy 1.17.0; Galaxy 25.0 | One complete test run with statement and branch coverage; installed-package identity; wheel rebuilt from the sdist; Galaxy tool tests; Ruff and mypy | Passed 1607/1607 tests; 0 failures, errors or skips. Statement coverage: 9,690/10,679 (90.74%); branch coverage: 3616/4420 (81.81%). All 91 runtime files matched the wheel, and the wheel rebuilt from the sdist was identical. The three Galaxy tools passed 10/10 tool tests; Ruff and mypy reported no findings. |
| Formal algebra | 29 supplied theorems; pinned Lean 4.29.1 and mathlib revision | Fresh compilation, theorem-by-theorem axiom inventory and five negative controls | 29/29 compiled; only propext, Classical.choice and Quot.sound axioms. Lean rejected three false arguments, and the axiom audit rejected a placeholder proof and an added axiom. Scope: the algebra of the endpoint theorem under its stated hypotheses. |
| Optional refinements | $n = 1–3$; $K = 2$ or $3$; 50% and 95% confidence; 340 optional (336 primary + 4 extended) and 112 baseline calls | Exact multinomial sum on 510 laws; 0, 0.25 and 3 s budgets, selected 60 s controls; target accuracy of interval ends 0.1 pp | No undercoverage in 6120 optional and 2040 baseline finite-grid checks. The numerical target was reached within the budget in 108/228 optional calls with a positive budget; the 112 calls with zero budget return the valid outer bounds. At $n = K = 3$, $h = (1,1,1)$, joint-exact gaps after 60 s were 14.16584/3.56392 pp at 50%/95%; range-hunter completed these controls. |
| Numerical scaling | $n = 10–10,000$; $K = 3, 6, 12$; three error levels and four profiles | 756 engine cases, 192 enumeration controls and 63 shape checks; separate audit of the saved results | 1011 checks completed; 3489 tables reaching the bounds and 129,897 exact margins checked. These finite checks supplement the proof (Appendix D.4). |

| What was checked | Data | Method | Result and scope |
| --- | --- | --- | --- |
| Width and decision usefulness | 44 configurations × 10,000 cohorts; 12 iid and 32 clustered | Separate training and selection; fixed methods; R0/R1/R2 and full tables; both question families | In reports from independent sampling, the best alternative construction narrowed widths by 2.05% for tails and 4.56% for all ranges, below the 5% margin set in advance, so Bonferroni is the default (Appendix D.6). |
| Simultaneous coverage | 3.66 million reports drawn from empirical source populations | iid resampling, fixed report coarsening and coverage of all ranges together | Bonferroni: 3,653,145/3,660,000 (99.81%); range-calibrated: 3,656,701/3,660,000 (99.91%), at a nominal 95% (Appendix D.5). |
| The count to request | 601 public cohorts reduced to MIC50, MIC90 and range, not used to choose the rule; 545 development and 610 benchmark cohorts | The named count supplied from the complete table; every other count for comparison; independent Floyd–Warshall calculation | 3570 open categories: median narrowing 84.2%; fixed exactly in 1353; best single count in 3002/3482. The independent calculation reproduced all 4171 compared sets of bounds and named the same count in 3570/3570 tasks (Appendix D.11). |
| Sufficient reporting | 60 drug cohorts; 180 tasks; 1809 threshold answers | Exhaustive checks of cheaper subsets of the candidate counts; recipient verification | 405 directly reported counts reduced to 115; all 1809 answers kept. Sufficiency assumes that the supplied counts are true. Complete count tables remain the preferred archive (Appendix D.9). |
| New-unit calibration | 109 unit outcomes; 144 fixed-window tasks; four jurisdiction tasks | Rank calibration [26,27] with references developed on plant groups and collection blocks [28,29] | Coverage: 103/109 uniform and 101/109 trained. NARMS retail *E. coli*: 11/13 (84.62%) and 8/13 (61.54%) complete units, respectively; rank level 13/14 (92.86%) for requested 90%. Training/calibration/test: 2017/2018/2019; same 13 states in calibration and test. Fixed-window study: 66 of 144 tasks evaluated; jurisdictions: 6 of 6 units covered at 90% by both references (Appendix D.8; Technical Archive T7.3). |
| Sample-bound cross-check | 8800 feasibility decisions; 17,658 sample intervals | Comparison with an independent probability-bounds implementation [15] | All 8800 feasibility decisions and 17,658 sample intervals agreed (Technical Archive T7.1). |
| Cluster dependence | The same 32 clustered configurations | iid inference, estimated/oracle design effects and independent-cluster bounds | Population bounds are for independent isolates, and study-unit calibration is for collections organized in clusters. Technical Archive T7.3 gives the coverage and width of four constructions in all 32 configurations. |

| What was checked | Data | Method | Result and scope |
| --- | --- | --- | --- |
| Model assumptions | 18 × 1000 cohorts; ten sensitivity variants on 18 × 100 reused cohorts | Normal, mixture and Dirichlet models; likelihood of the observed report; matched program calls | The bounds of the program contained all tails in at least 99.61% of cohorts for every population; the model intervals did so in 0.00 to 99.73%, depending on whether the model matched the population (Appendix D.7). The 72,000 matched calls of the program, recomputed with 2.0.0, all completed (none at the time limit). Run records: reproduction package [44]. |
| External software replay | 39 public EFSA MIC distributions; three information levels; 1583 distinct isolates | Tested 2.0.0 wheel; independent integer constraint solver; API and CLI execution | All 117 API calls succeeded; 10,062 count bounds agreed (5031 range checks). Complete-count inputs recovered the source tables. Population inference disabled; Appendices C.12 and D.2 record the mapping and controls. |
