## Supplementary Figures S1-S6 for "MIC-50-90: A Python package for bounding MIC distributions from incomplete susceptibility reports"

### Further graphs for the examples. MIC-50-90 2.0.0

Reference numbers refer to the main article.

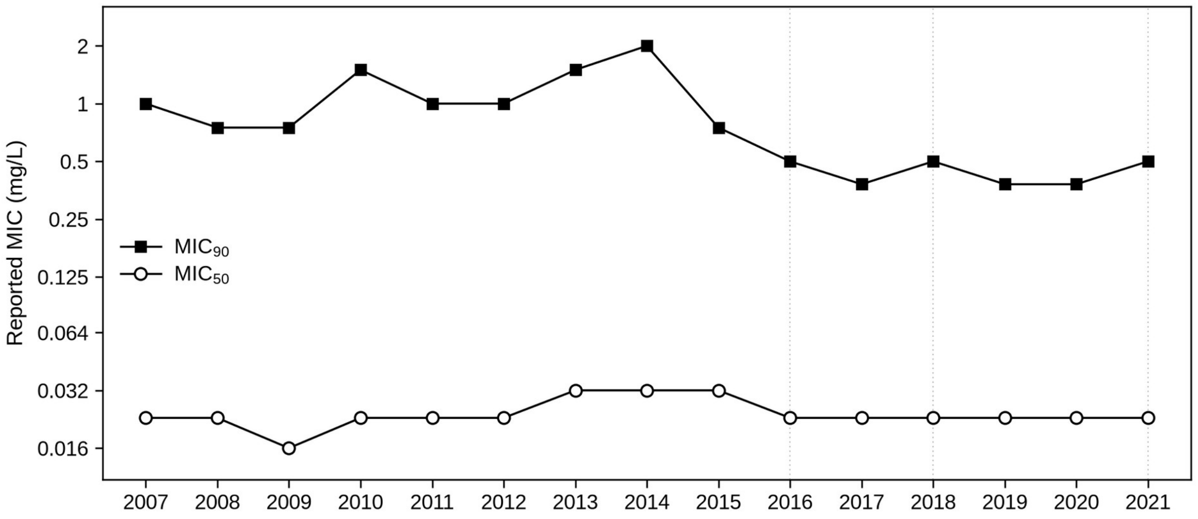


Supplementary Figure S1. Reported annual penicillin MIC50 and MIC90 for invasive Streptococcus pneumoniae isolates from Madrid, 2007–2021 [4], on a logarithmic scale. Dotted lines mark 2016, 2018 and 2021, which share MIC50 0.023 mg/L and MIC90 0.5 mg/L; their shares in (0.06,2] mg/L are compared in Figure 1.

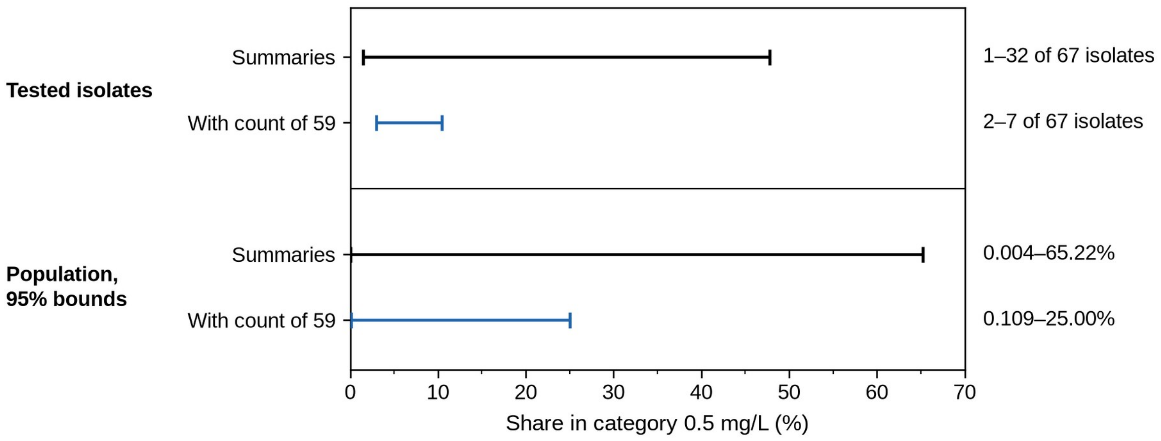


Supplementary Figure S2. Adding the published count of 59 results ≤0.25 mg/L narrows the bounds for ampicillin category 0.5 mg/L [7]. Upper pair: bounds for the 67 isolates, 1–32 and then 2–7. Lower pair: 95% simultaneous population bounds from the range-calibrated construction for independently sampled isolates. Black shows the summaries alone; blue adds the count.

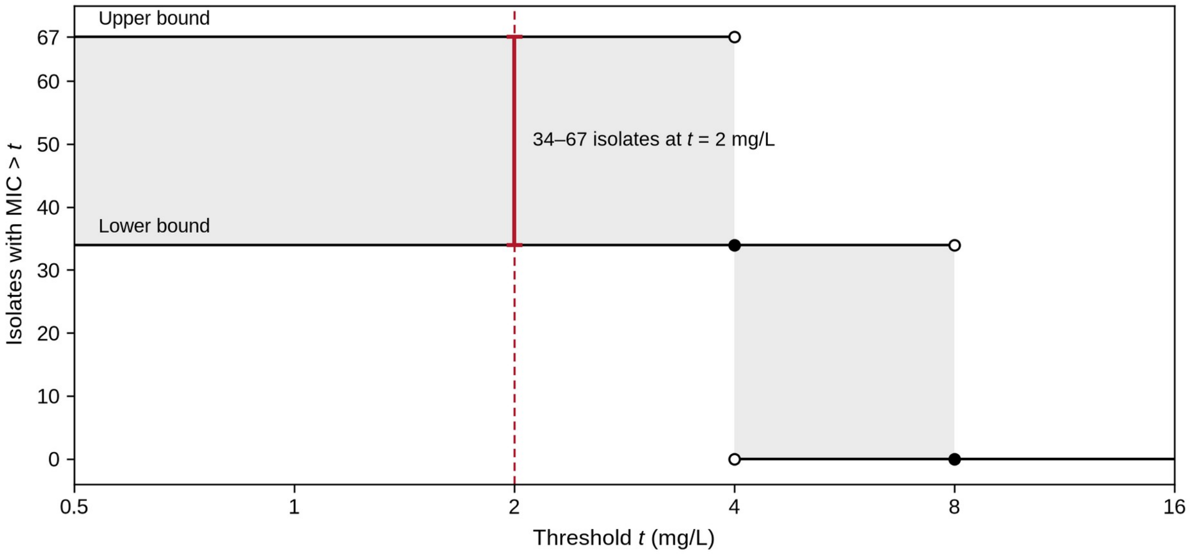


Supplementary Figure S3. Chloramphenicol results read as measurement intervals [7]. Bounds on the number of isolates with MIC above threshold t, with the possible numbers shaded between them, given 33 results in ≤4 mg/L and 34 in (4,8] mg/L (Supplementary Figure S4). Filled points include and open points exclude boundary values. At 2 mg/L (red), 34–67 isolates are possible, and a finer measurement would narrow this answer.

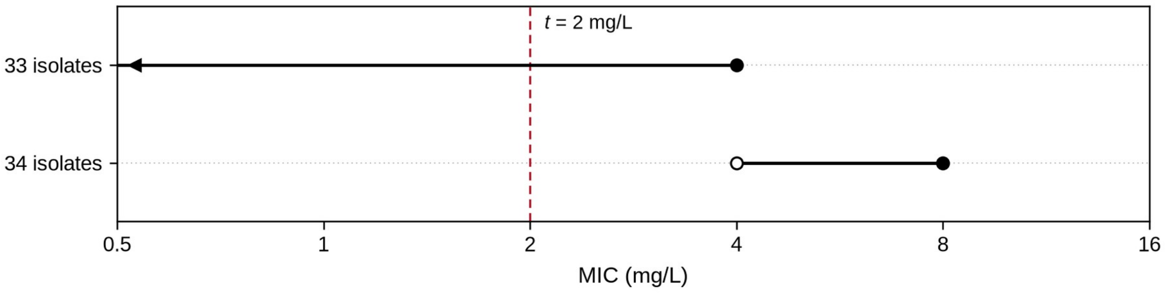


Supplementary Figure S4. Recorded chloramphenicol measurement intervals for 67 canine staphylococci [7]: 33 results at ≤4 mg/L, with no lower limit (arrow), and 34 in (4,8] mg/L. The dashed line marks the 2 mg/L threshold discussed in the source, which lies inside the lower interval; the resulting bounds are shown in Supplementary Figure S3.

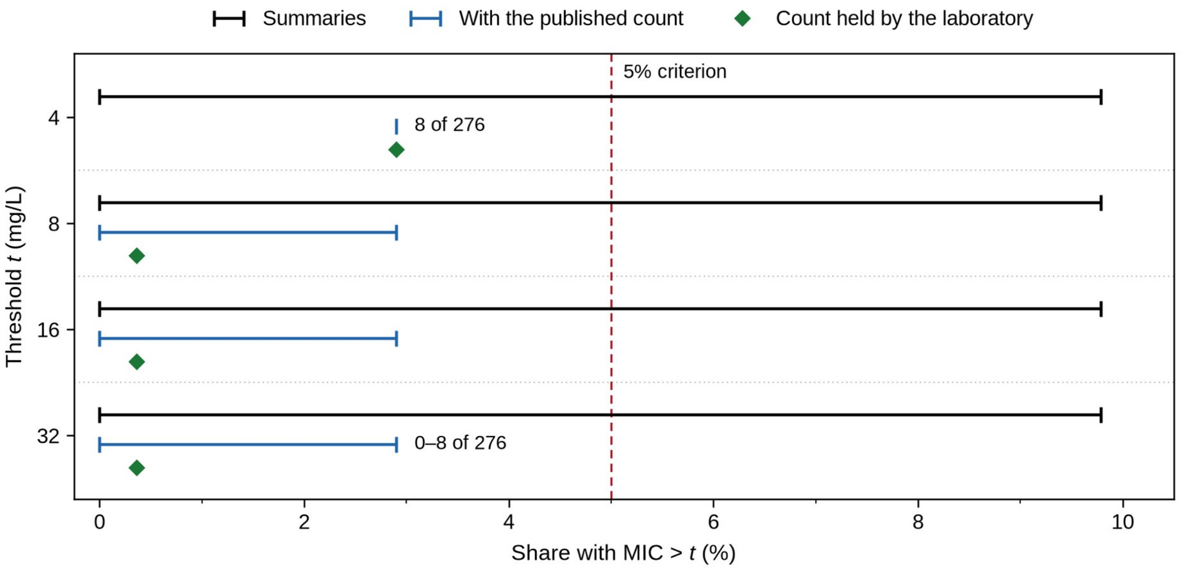


Supplementary Figure S5. One published count settles four questions for 276 amikacin results [37]. MIC50 and MIC90 allow 0–27 results above each threshold (black). Disclosing the eight results above 4 mg/L gives the blue bounds, and every share falls below the illustrative 5% criterion. Green diamonds show the laboratory's counts. Because higher tails are nested, the single count answers all four questions.

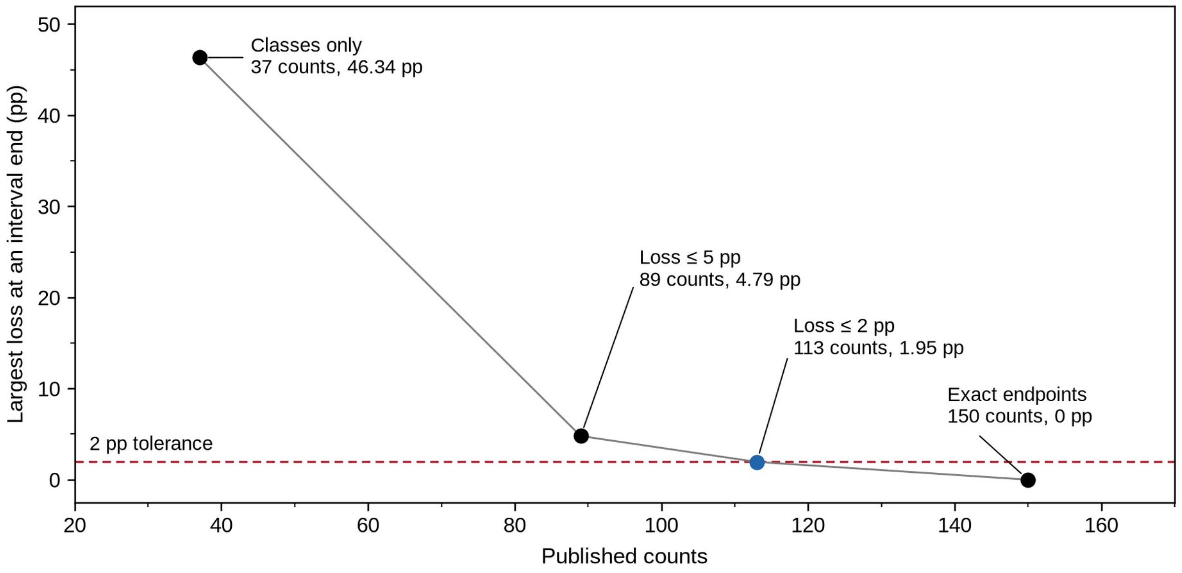


Supplementary Figure S6. Reporting cost and numerical precision in the EFSA reporting experiment. Each point is the proved minimum number of disclosed counts that keeps all 294 population classifications of the full data, either alone (classes only) or with a maximum outward loss of the interval ends of 5, 2 or 0 percentage points. All counts cost the same and the questions are fixed; the dashed line marks the 2-point tolerance (Appendix D.10).
